# Modeling genetic variation in partially-selfing autotetraploids with double reduction, conditional on the population pedigree

**DOI:** 10.64898/2026.12.18.775368

**Authors:** Michelle L. Gaynor, Justin L. Conover, John Wakeley

**Affiliations:** Department of Ecology and Evolutionary Biology, University of Michigan, Ann Arbor, MI 48109, USA; Florida Museum of Natural History, University of Florida, Gainesville, FL 32611, USA; Donald Danforth Plant Science Center, Saint Louis, MO 63132, USA; Department of Organismic and Evolutionary Biology, Harvard University, Cambridge, MA 02138, USA

## Abstract

Polyploidy and the capacity for self-fertilization are important determinants of genetic variation and evolution across the eukaryotes. We present a model of genetic ancestries of samples from a partial-selfing autotetraploid population with tetrasomic inheritance and the possibility of double reduction. It is an approximate, coalescent model conditional on the genealogical relationships or pedigree of the population. We use this model to describe distributions of patterns of identity by descent among loci and among individuals, genotype frequencies and their associations among loci within individuals, and distributions of allele frequencies at single-nucleotide polymorphisms in samples of individuals. We describe how these aspects of genetic variation are affected by the recent genealogical ancestries of individuals, selfing and double reduction. We also develop a forward-in-time simulation approach, with SLiM, which we use to assess the predictions of the coalescent model, and show that they are in very good agreement.

## Introduction

Polyploidy, the state of having more than two complete sets of chromosomes, occurs across the eukaryotic tree of life (Otto and Whitton, 2000; David, 2022; Morris et al., 2024; Weiss-Schneeweiss et al., 2026). Polyploids may be categorized as allopolyploids or autopolyploids based on disomic or tetrasomic modes of inheritance, respectively. For a tetraploid individual with genotype *AAaa*: under disomic inheritance, gametes are all *Aa*, assuming that *AA* and *aa* are the subgenomes; under tetrasomic inheritance, gametes can be *AA, Aa* or *aa*. Polyploid classification can also be based on taxomic origin: allopolyploids arising through hybridization between taxa, and autopolyploids arising within a single taxon. These binary definitions persist in the literature, but are increasingly recognized as insufficient to account for the emerging continuum of patterns of genomic variation in polyploids (Twyford et al., 2025).

In this work, we describe patterns of variation within an idealized autotetraploid with tetrasomic inheritance, where chromosomes segregate randomly without preferential pairing. In simple tetrasomic inheritance, meiosis occurs either by two pairs of homologous chromosomes forming two bivalents or all four homologous chromosomes forming a quadrivalent; see Bomblies (2023). The rate of quadrivalent formation at metaphase I varies widely in autotetraploids, with Lv et al. (2024) reporting frequencies between 7 to 81% across species. When recombination occurs in quadrivalents, it is possible for the resulting gamete to have duplicate allele copies from the same parental chromosome. This is known as double reduction (Darlington, 1929; Mather, 1935) and can be an important source of locus-specific homozygosity. Rates of double reduction have been estimated to be between 0 and 1/6 for breeding populations (Fisher and Mather, 1943; Stift et al., 2008; Némorin et al., 2012; Bourke et al., 2015; Amadeu et al., 2016; Aleza et al., 2016; Bourke et al., 2017, 2021; Lamon et al., 2026).

The persistence of autopolyploidy despite an initial disadvantage via minority cytotype exclusion (Levin, 1975) has been attributed to greater reproductive assurance, often achieved through shifts from self-incompatibility to self-compatibility (Stebbins, 1957; Ramsey and Schemske, 1998; Mable, 2004; Sutherland et al., 2018; Van Drunen and Friedman, 2022; Cisternas-Fuentes et al., 2025) and the establishment of mixed-mating systems where both self-fertilization (‘selfing’) and outcrossing can occur (Rodriguez, 1996; Baack, 2005; Oswald and Nuismer, 2011; Gaynor et al., 2025; Douet et al., 2026). Broadly, selfing or autogamy has been a major factor in plant evolution (Jain, 1976; Charlesworth, 2006), with plant species spanning the range of selfing rates but with a tendency toward either frequent selfing or frequent outcrossing (Lande and Schemske, 1985; Schemske and Lande, 1985; Vogler and Kalisz, 2001; Goodwillie et al., 2005).

Selfing increases homozygosity (Wright, 1921b; Haldane, 1924), reduces the effective rate of recombination (Bennett and Binet, 1956; Golding and Strobeck, 1980; Vitalis and Couvet, 2001) and causes non-random associations of genotypes at different loci, even if they are unlinked (Haldane, 1949; Bennett and Binet, 1956; Narain, 1966; Weir and Cockerham, 1973). Selfing is more common in polyploids compared to diploids (Barringer, 2007). However, the impact of selfing may be reduced for polyploids: for example, expected single-locus heterozygosity decreases more slowly in polyploids compared to diploids (Haldane, 1930; Bartlett and Haldane, 1934).

Historically, autopolyploids were considered rare in nature, as being maladaptive or an evolutionary dead-end (Stebbins, 1950, 1971; Levin, 1975; Stebbins, 1947). But the typical lack of major morphological differences between autopolyploids and their diploid progenitors may have contributed to the lack of recognition and taxonomic desigination (Spoelhof et al., 2017; Doyle and Sherman-Broyles, 2017). More recently, there has been increased recognition of autopolyploid frequency (Soltis et al., 2007; Spoelhof et al., 2017; Lv et al., 2024), emphasizing the need for autopolyploid population-genetic tools, which lag far behind those available for diploids.

In this work, we develop a coalescent model for autotetraploid species with tetrasomic inheritance, allowing for double reduction and partial selfing. Our model accounts for the random genealogy or pedigree of the population. Specifically, we extend the sepration-of-timescales framework of Arnold et al. (2012) by conditioning on the population pedigree (Tyukin, 2015; Diamantidis et al., 2024). We further develop a method of simulating autotetraploidy with double reduction and partial selfing in SLiM (Haller and Messer, 2019, 2023) to assess the predictions of the coalescent model, which assumes a very large population. Our coalescent approximation includes a simple generative model for the recent ancestries of sampled individuals. This is used to compute probabilities of identity by descent, or IBD, among individuals conditional on the pedigree. The results show how selfing and double reduction affect patterns of IBD, genotype frequencies at single loci and pairs of unlinked loci, and mutant allele frequencies in samples of individuals.

### Autopolyploidy and selfing in classical population genetics

For an infinite autotetraploid population with random mating and no mutation or selection, Haldane (1930) first proved an extension of the Hardy-Weinberg law, then went on to treat partial selfing and double reduction. Assuming a fixed probability of selfing, Haldane (1930) contrasted a model of no double reduction to a simple model of strong double reduction. In the first case, each diploid gamete is produced by uniform random sampling without replacement among the four chromosomes of an autotetraploid. In the second case, gametes are produced by uniform random sampling without replacement among the eight sister chromatids.

Mather (1935, 1936) described the processes of gamete production in autotetraploids, in particular how double reduction occurs by crossing over in quadrivalents. Mather (1936) quantified the overall outcome of this process using a single parameter called the index of separation, defined as twice the frequency of double-reduced gametes. An important feature of double reduction is that its frequency at a locus depends on the recombinational distance to the centromere. Consequently, its effect on genetic identity varies along the chromosome. For more recent detailed descriptions of the processes involved, see Stift et al. (2008) and Stift et al. (2010). For simulations showing the effects of distance from the centromere, see Voorrips and Maliepaard (2012).

Fisher and Mather (1943) described genotype frequencies when double reduction accounts for a fraction *α* of gametes. Mather (1936) had used *α* for twice this quantity, the index of separation, and this divergence of notations persisted in later works (Bever and Felber, 1991). We follow Fisher and Mather (1943) and define *α* as the probability that a gamete is produced by double reduction, meaning that the two alleles in the gamete are identical copies of one randomly selected allele in the parent. With this definition, *α* = 0 and *α* = 1/7 correspond to Haldane’s models of no double reduction and strong double reduction. The latter is close to the theoretical maximum value of *α* = 1/6 for tetraploid gamete production obtained by Mather (1936) when meiosis occurs only via quadrivalents and a single crossover event occurs between the locus and the centromere.

Haldane (1930) derived expressions for equilibrium genotype frequencies in an infinite tetraploid population with partial selfing and otherwise random mating. In this setting, allele frequencies remain constant for all time, while selfing and tetraploid reproduction determine patterns of IBD within gametes and within individuals. Subsequent mathematical work by Geiringer (1947, 1949a,b) emphasized the utility of de-emphasizing individuals and focusing on gametes. Bennett (1968) made use of this technique in extending predictions for equilibrium genotype frequencies to cases involving both selfing and double reduction. Glendinning (1989) identified and corrected a number of errors in the formulas of Bennett (1968). Here, we develop our coalscence approach and explore IBD based on these frameworks. For recent extensions and applications of gamete-based models, see Rehmsmeier (2013), Huang et al. (2019) and Gerard (2022, 2023).

In this work, we use ‘allele’ as in Gillespie (2004, Section 1.2). The four alleles at a given locus in an autotetrapoid individual differ ‘by origin’ simply by being sampled or specified in some way. But they do not necessarily differ ‘by state’ or ‘by descent’. We consider both identity by state and IBD, and note that IBD is a relative term. We focus on IBD due to the recent ancestry of a sampled individual, cf. Möhle (1998a) as discussed in the next section.

### Coalescent modeling and population pedigrees

Coalescent theory is a natural framework for describing patterns of IBD in large finite populations. The standard neutral coalescent model holds for well-mixed haploid populations of constant size *N* in the limit *N* → ∞ with time in units proportional to *N* generations (Kingman, 1982a,b,c). With additional assumptions of monoecy and random mating, it applies to diploid populations if *N* is replaced by 2*N* (Hudson, 1983; Tajima, 1983). As originally conceived, the standard neutral coalescent model does not allow any sort of population structure, including dioecy, inbreeding or other types of non-random mating. Möhle (1998a,b) proved that it is partially robust to selfing and that it fully describes the ancestries of samples from dioecious, obligately outcrossing populations.

These robustness results depend on a separation of time scales in the limit *N* → ∞, between fast processes which resolve over relatively small numbers of generations and the slow, population-wide process of coalescence which requires on the order of *N* generations. Lemma 1 of Möhle (1998a) provides the analytical tools; for an overview see Wakeley (2009, section 6.2). The fast part of the ancestry begins with a sample of individuals from the current generation, follows their genetic lineages backward in time, then ends when all remaining ancestral genetic lineages are in distinct individuals. We say they are ‘dispersed’ following Birkner et al. (2013, 2018). The slow process takes over for lineages in a dispersed state, because it is only rarely that the individuals containing them will have shared parents.

Lemma 1 of Möhle (1998a) shows how IBD due to recent ancestry, determined by the outcome of the fast process, is connected to deeper patterns of ancestry in large finite populations, described by the slow process. Wright (1921a,b,c,d,e, 1922) made the same connection less formally in reference to infinite populations. The difference is that there is no explicit notion of deeper ancestry for an infinite population, only deterministic predictions such as allele frequencies remaining constant for all time, supporting other deterministic properties such as the Hardy–Weinberg law. It was in this tradition that Haldane (1930), Geiringer (1949a), Bennett (1968) and others studied autotetraploid genotype frequencies. Lemma 1 of Möhle (1998a) includes a model of the deeper ancestry, and for many types of well mixed populations this reduces to the standard neutral coalescent model if *N* is replaced by an effective population size *N*_*e*_ (Möhle, 1998c; Sjödin et al., 2005).

Population-genetic models for finite populations typically ignore an important latent variable: the organismal genealogy or pedigree of the population. This includes the reproductive relationships of all individuals in the population from the present back into the distant past. Simulations by Ball et al. (1990) and Wollenberg and Avise (1998) brought attention to the population pedigree, but the traditional approach has been to average over the possible outcomes of reproduction, thus averaging over the pedigree. Predictions about gene genealogies or genetic variation from traditional models are marginal to the pedigree. Averaging may be especially undesirable in coalescent models, because they are explicitly about the past and there is just one realized pedigree. For additional discussion, see Diamantidis et al. (2024).

Alternatively, the process of coalescence can be conditioned on the population pedigree. Since all loci have been transmitted through the same pedigree, conditioning on it is appropriate if predicted distributions of coalescence times or other properties of gene genealogies are meant to describe distributions among loci in the genomes of a sample of individuals. This is the way population-genetic models are often applied (Tajima, 1989; Braverman et al., 1995; Fu, 1995; Wakeley, 1999; Nielsen, 2000; Adams and Hudson, 2004; Achaz, 2009; Gutenkunst et al., 2009; Wang and Hey, 2010; Lohse et al., 2011; Excoffier et al., 2013, 2021; Gao and Keinan, 2016; Costa and Wilkinson-Herbots, 2017; Ragsdale et al., 2018; Kamm et al., 2020). Also, a desirable property of any coalescent model is that independently assorting, or unlinked, loci should have independent gene genealogies. This is plainly true when one conditions on a pedigree but not when one averages over pedigrees.

Tyukin (2015) proved a robustness result for population pedigrees: for diploid populations conforming to the original assumptions of Kingman (1982a,b,c) the standard neutral coalescent model continues to hold even when coalescence is conditional on the population pedigree. On the other hand, breaking one assumption by allowing very large reproduction events to occur with some frequency, Diamantidis et al. (2024) proved that the conditional models differ from the corresponding marginal multiple-mergers coalescent models (Pitman, 1999; Sagitov, 1999, 2003). Alberti et al. (2025) significantly generalized this result. An analogous result holds for large migration events in subdivided populations (Lessard et al., 2026; Newman, 2026).

The population pedigree also has a strong effect on coalescence when selfing occurs at rates greater than under random mating. Newman et al. (2025) described new conditional coalescent models for diploid populations with selfing. Under the typical assumption that the probability of selfing is a constant, as in the classic work of Haldane (1924, 1930), the limiting (*N* → ∞) coalescent process conditional on the pedigree differs from the previously described traditional one (Nordborg and Donnelly, 1997; Fu, 1997; Möhle, 1998a).

IBD is what makes the conditional and the pedigree-averaged models differ when there is partial selfing. In both cases, there is a separation of time scales. The slow process, regardless of whether one conditions on the pedigree or averages over it, is the standard neutral coalescent model (Newman et al., 2025). But in the fast process of the pedigree-averaged model, the two alleles at a locus in a sampled individual either coalesce with average probability *s*/(2 − *s*) or remain distinct, and therefore enter the dispersed state of being in different individuals, with average probability 2(1 − *s*)/(2 − *s*) (Nordborg and Donnelly, 1997; Möhle, 1998a). In the conditional model, the pedigree includes the actual number of generations of selfing back to the first outcrossing event in the ancestry of each sampled individual. Given *k* generations of selfing, an individual’s two alleles coalesce with probability 1 − 2^−*k*^ or remain distinct with probability 2^−*k*^ . In addition to the case of partial selfing, Newman et al. (2025) described conditional coalescent models under ‘limited outcrossing’ and ‘negligible outcrossing’ which arise when *s* is close to one. The partial-selfing coalescent model we have just outlined requires *N* (1 − *s*) to be large.

## Theory and results

In this section, we propose an approximate coalescent model conditional on the pedigree for autotetraploids with partial selfing and double reduction, derive the appropriate *N*_*e*_ in a review of the traditional pedigree-averaging approach, and develop an individual-based simulation model using SLiM (Haller and Messer, 2019, 2023). We present results on genotype frequencies, patterns of IBD, identity disequilibrium (Haldane, 1949; Weir and Cockerham, 1973) and sample frequencies of mutations, i.e. the site-frequency spectrum (Tajima, 1989; Braverman et al., 1995; Fu, 1995), or SFS, which records the proportion of sites in each possible sample frequency.

### Autotetraploid population model with partial selfing

We assume a finite population of constant size *N* individuals without selection. Generations are non-overlapping and reproduction follows a Wright-Fisher model with probability *s* of selfing. Each individual is produced either by selfing or outcrossing. With probability *s* it has one parent, which is equally likely to be any of the *N* individuals of the current generation. With probability 1 − *s* it has two parents, which are equally likely to be any of the *N*(*N* − 1)/2 distinct pairs of individuals of the current generation. When *s* = 1/*N*, this is equivalent to the standard Wright-Fisher model, in which selfing happens simply as a consequence of random mating.

Note that it is common to define 1 − *s* as the probability that an individual is produced by random mating, which then includes a chance 1/*N* of selfing. Nordborg and Donnelly (1997) and Fu (1997), for example, make this assumption, as does the SLiM model described below. Our model is the same as the one in Möhle (1998a). When *s* is taken to be a constant, which is true in Nordborg and Donnelly (1997), Fu (1997) and Möhle (1998a), as well as here, the distinction between these two models of reproduction disappears in the limit *N* → ∞.

The population pedigree is the outcome of this process of reproduction over some period of time. How long will depend on the situation. For modeling coalescence, pedigrees are imagined to extend back indefinitely into the past. In practice, some multiple of *N* generations, such as the 30*N* in the simulations of Wakeley et al. (2012), are be required for gene genealogies to reach their most recent common ancestors within the pedigree with high probability.

In order to model the genetic ancestry of a sample of individuals, it is only necessary to record their direct genealogical ancestors within the total population pedigree. Let *G*^(*N*)^ denote the pedigree just of the sampled individuals. Let *G* denote its limit as *N* → ∞. Both *G*^(*N*)^ and *G* are random variables. They are outcomes of reproduction in the ancestry of the sampled individuals, which depend on *s*. If *s* is close to zero, *G* will include about 80% of the total population pedigree (Chang, 1999; Derrida et al., 1999, 2000). If *s* is close to one, *G* will include only a small fraction of the total population pedigree (Lachance, 2009; Newman et al., 2025).

Genetic transmission occurs within the pedigree. We assume that individuals are autotetraploid, with tetrasomic inheritance and the possibility of double reduction. Parents transmit diploid gametes to their offspring. With probability 1 − *α*, the two alleles in a gamete trace back to different alleles in the parent. Each of the 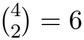 distinct pairs of alleles is equally likely. With probability *α* they trace back to the same allele, which is equally likely to be any of the 4 alleles in the parent. As noted, this model of double reduction is due to Fisher and Mather (1943).

### Sampling structure: pedigrees, gene genealogies, genetic data

Consider *n* individuals taken at random without replacement from the population in the previous subsection. Each sampled individual has 4 alleles at each autosomal locus, for a total of 4*n* across the whole sample. Suppose that genotype data could be gathered at *ℓ* unlinked loci. Let *X*_*ij*_ be the genotype at locus *i* in sampled individual *j*. One goal of this work is to make predictions about this collection of random variables, *X*_*ij*_ for *i* ∈ {1, …, *ℓ*} and *j* ∈ {1, …, *n*}. Another goal is to make predictions about the underlying gene genealogy of the sample, which includes both the recent ancestries of the individuals and the longer-term coalescent process of the deeper ancestry.

The sampling structure we have in mind has two main aspects. First, the process of reproduction in the population results in a pedigree. Randomly sampling *n* individuals from the current generation fixes their pedigree, *G*^(*N*)^, or *G* in the limit, which is a subset of the total population pedigree. Second, the process of genetic transmission within the pedigree results in *ℓ* conditionally independent gene genealogies. Only one pedigree is sampled from the space of all possible pedigrees for the *n* individuals, but then *ℓ* gene genealogies are sampled from the space of all possible gene genealogies given that pedigree. Distributions of patterns of IBD or of genetic variation for a single locus conditional on the pedigree derived within this framework are predictions about what should be observed among the *ℓ* unlinked loci as *ℓ* tends to infinity.

In what follows, we develop a conditional coalescent approximation in which the short-time ancestry of IBD and the subsequent deep-time ancestral coalescent process become completely distinct as *N* → ∞. In it, the recent ancestry of an individual is assumed to be uncomplicated, comprised only of selfing events and outcrossing events, and the recent ancestries of two or more individuals are assumed not to overlap. Patterns of IBD depend on these recent ancestries.

We use *Y*_*ij*_ to represent the IBD state of the four alleles at locus *i* in sampled individual *j. Y*_*ij*_ will depend on the recent parts of the pedigree and on the probability of double reduction at locus *i*. The genotype *X*_*ij*_ will depend on *Y*_*ij*_ and on the deep-time ancestral coalescent process. Whenever possible without confusion, we simplify our we notation by omitting subscripts. In particular, we write *X* and *Y* in the case of a generic locus and individual, and *X*_A_, *X*_B_, *Y*_A_ and *Y*_B_ in the case of two loci called ‘A’ and ‘B’ in a generic individual.

For some results, we use a classic infinite population model in place of the deep-time coalescent model. We simply assume that alleles exist in given frequencies at each locus in the total population, following Wright (1921a,b,c,d,e, 1922), Haldane (1930) and others. We do not explicitly model mutation in this work, even in the deep-time coalescent process. When we make predictions about the SFS, we follow common practice and express these as expected proportions of polymorphic sites, or loci, where the mutant allele is present in each possible sample frequency. In this case, the expected SFS can be computed directly from the branch lengths of gene genealogies (Griffiths and Tavaré, 1998; Nielsen, 2000).

### Recap of traditional coalescent modeling for pairs of alleles

Here we give an overview of the traditional, pedigree-averaged coalescent model for autotetraploids in Arnold et al. (2012). We focus on samples of size two for simplicity. We extend the model of Arnold et al. (2012) slightly by recording the gametic structure of the ancestral genetic lineages and by starting with a model which includes both selfing and double reduction.

Consider tracing a sample of two alleles at a locus backward in time to their most recent common ancestor. Assume that there is no intra-locus recombination. Arnold et al. (2012) used a three-state Markov process to describe the ancestry of such a sample. We use a four-state Markov process which distinguishes whether alleles or lineages in a single individual are in the same gamete or in different gametes. Ancestral lineages in the same gamete travel together to the corresponding parent of the individual. Ancestral lineages in different gametes travel independently.

We use [] to represent individuals, () to represent gametes, • to represent ancestral lineages which have not yet coalesced, and ○ to represent ancestral lineages which have coalesced. The four possible states of the sample or its ancestral lineages are [(• •)], [(•)(•)], [•][•] and [○]. To apply Lemma 1 of Möhle (1998a), we write the transition probability matrix as

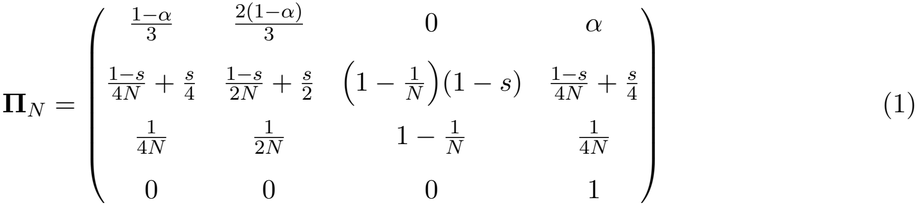

which can be rewritten as

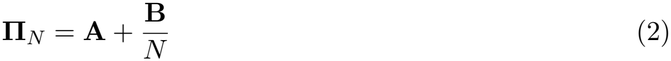

with transition probabilities of *O*(1) per generation in the matrix

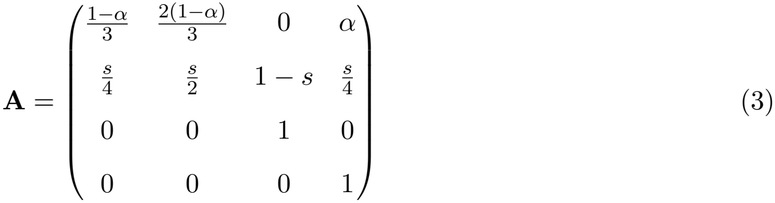

and transition probabilities of *O*(1/*N*) per generation in **B**/*N*, where

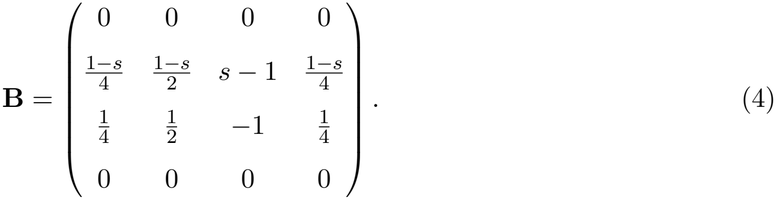

The eventual outcome of the fast process described by **A** is

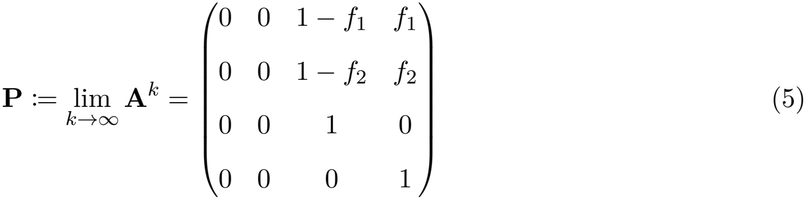

in which

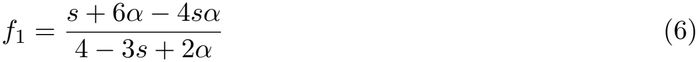

is the probability of IBD for two alleles in the same gamete, and

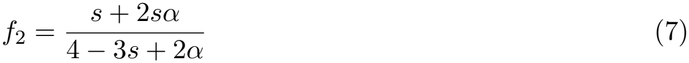

is the probability of IBD for two alleles in different gametes but in the same individual. Bennett (1968) used *f* with no subscript for (6) and also considered the probability of IBD for two alleles chosen uniformly at random without replacement from the same individual, which he called *F* and which here is given by

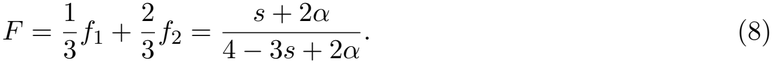

Lemma 1 of Möhle (1998a) states that when time is measured in units of *N* generations, the ancestral genetic process converges to a continuous-time process

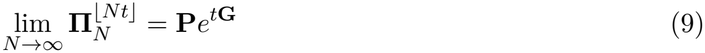

with infinitesimal generator or rate matrix **G** = **PBP**. If *τ*_1_, *τ*_2_ and *τ*_3_ are the times to coalescence, i.e. reaching state [○], starting from states [(• •)], [(•)(•)] and [•][•], respectively, using (4), (5) and (9) we have

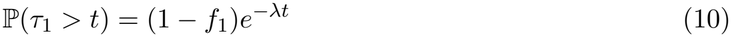

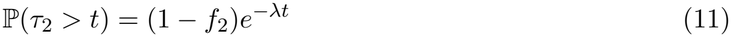

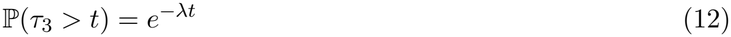

for *t* ≥ 0, and in which

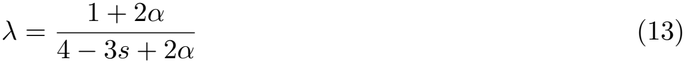

is the rate of coalescence when time is measured in units of *N* generations. From state 3, which is the dispersed state, the coalescence time is exponentially distributed with rate *λ* in (13). From state 1, there is a probability *f*_1_ of coalescing during the fast process, which occurs instantaneously in the limit *N* → ∞, and a probability 1 − *f*_1_ of entering the dispersed state, then having coalescence rate *λ*. From state 2, this same two-fold structure holds, only with *f*_2_ in place of *f*_1_.

The parameter *λ* is the total probability that, when two dispersed ancestral lineages trace back to a single parental individual, they coalesce rather than returning to the dispersed state. The probability that two dispersed ancestral lineages trace back to a single parental individual is equal to 1/*N*. Then each traces back uniformly at random to one of the four alleles in the parental individual. The total probability of coalescence is

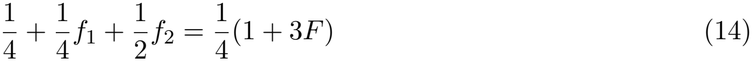

which, using *f*_1_ and *f*_2_ in (6) and (7) or *F* in (8), is equal to *λ* in (13).

Note that in the coalescent process for the dispersed state [•][•], we could rescale time again by 1/*λ* in (12) and make the rate equal to 1 as in the standard neutral coalescent model. Then the unit of time would be equal to

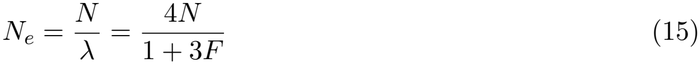

generations, which understandably ranges from 4*N* when *F* = 0 to *N* when *F* = 1. If this same coalescence rate 1 per pair of dispersed lineages holds for larger samples, then *N*_*e*_ in (15) is the coalescent effective population size (Sjödin et al., 2005). Arnold et al. (2012) showed that this is indeed the case for samples of four alleles, and argued heuristically that it is true for larger samples. The effective size *N*_*e*_ in (15) is consistent with what Pollak and Sabran (1996) found for a more general, forward time model of allele frequencies at equilibrium; see also Kempthorne (1957) and Moody et al. (1993).

As (10) and (11) show, ancestral processes for non-dispersed samples include this same simple coalescent process, but only after the possibility of instantaneous coalescent events (at time *t* = 0) in the ancestries of sampled individuals. Diploid populations with partial selfing show an identical overall structure of a fast transition to a dispersed state followed by a slow process given by the standard neutral coalescent model (Nordborg and Donnelly, 1997).

In developing a coalescent model conditional on the pedigree, we take for granted that the same overall structure described in Newman et al. (2025) for diploids extends to autotetraploids. The effects of the pedigree are limited to the recent ancestries of the sampled individuals. They depend on the details of those ancestries and cannot be summarized with average probabilities like *f*_1_ and *f*_2_ above. Our conditional coalescent model describes possible outcomes of IBD for the four alleles in each sampled individual. Once the ancestral genetic lineages reach a dispersed state, the standard neutral coalescent process with *N*_*e*_ in (15) is assumed to apply. We will explore how well our coalescent approximate models holds using our finite-population SLiM model.

### Developing a SLiM model for double reduction

Here we make the same assumptions as above concerning the population: constant size, no selection, non-overlapping generations, possible selfing and otherwise random mating. We follow Booker and Schrider (2025) in creating a second diploid population to accommodate tetraploidy, with updates for SLiM 5.1 (Haller et al., 2026). In the chromosomes modeled by SLiM, we arbritrarily include a centromere at the right-most position to incorporate quadrivalents and double reduction as described below. We use tree-sequence recording to represent the gene genealogies at each position in the genome (Haller and Messer, 2019) and analyze these using `tskit` (Kelleher et al., 2016; Wong et al., 2024; Jeffery et al., 2026). For comparisons with the conditional coalescent model, we record both parents and the tagF property of every individual produced in each generation, then use these to simulate multiple independent chromosomes segregating through the same pedigree. The base script and additional documentation is available at https://github.com/mgaynor1/AutoCoal.

We model quadrivalents and double reduction as in Figure 7 of Mather (1935). This is the basis for the maximum *α* = 1/6 at a locus, achieved when no bivalents are formed, there are no changes of partner, and exactly one crossover event occurs between the locus and the centromere. Here, partners are chromosome arms paired for chiasma formation and crossing over. The value *α* = 1/6 is the product of the probability that the centromeres of partners segregate together to the same pole in the first meiotic division (1/3) and, given this, the probability that the two copies of the locus in the gamete are derived from the same chromosome (1/2). We also allow for some proportion of bivalents and model random recombination between partners. See Jackson and Jackson (1996), Ronfort et al. (1998), Stift et al. (2010) and Huang et al. (2019) for analytical and other simulation-based treatments of similar models. See Moran (1962a,b) and Sved (1964) for analytical treatments of partner switching. Without partner switching, recombination proceeds along each pair of partnered chromosome arms just as in diploids.

SLiM implements recombination specifically for diploids. Its inputs are recombination rates, defined as expected recombination fractions between adjacent sites or loci. SLiM generates haplotypes for inclusion in gametes using a variant of the Poisson model of Haldane (1919). A haplotype is a recombinant with respect to a pair of loci if there is an odd number of recombination events between them, cf. Lange (2002, Ch. 12). In diploids, each gamete recieves one such haplotype. In the autotetraploids of our SLiM model, gametes are diploid and receive two haplotypes. In empirical tetraploids, the two chromatids in a gamete are not generated independently, specifically when quadrivalents form. But, for comparison with the conditional coalescent model developed here, we generate haplotypes independently in our model, making use of SLiM’s native recombination machinery as follows.

Consider a locus at distance *d* from the centromere, i.e. with *d* intervening sites for recombination, and let *r*_*s,i*_ be the recombination rate at site *i*. We use *R*_*d*_ to denote the probability of an odd number of recombination events. Then

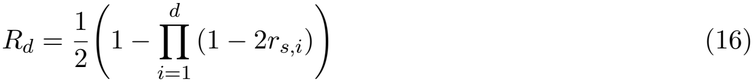

which, note, is equal to 1/2 if *r*_*s,i*_ = 1/2 at any site. Recombination rates are rescaled in the Poisson model in SLiM in order to accommodate some being large. We will make use of this in what follows, but otherwise our simulations will have *r*_*s,i*_ = *r*_*s*_ the same at every site, with *r*_*s*_ small and *d* large. To illustrate the connection to the Poisson model, for these sites the number of recombination events converges to a Poisson random variable with mean *λ*_*d*_ = *r*_*s*_*d*, and

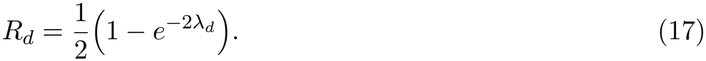

Assume that meiosis occurs via a quadrivalent with probability *β* and via two bivalents with probability 1 − *β*. In all bivalents, as well as the 2/3 cases of quadrivalents where the centromeres of partners separate and go to opposite poles in the first meiotic division, each gametic haplotype is generated by randomly choosing two of the four chromosomes to undergo recombination, ensuring that no chromosome is involved in generating both haplotypes. When the centromeres of partners in a quadrivalent segregate to the same pole in the first meiotic division (with probability 1/3), we use the same two partnered chromosomes to generate each of the two gametic haplotypes. We draw an independent set of recombination breakpoints to generate each haplotype, and ensure that the two centromeres of the two partnered chromosomes are both transmitted to the diploid gamete, ensuring that only non-sister chromatids (at the centromere) are included in gametes. In this case, double reduction occurs at a locus if one of these chromatids experiences an odd number of recombination events between the locus and the centromere and the other experiences an even number. Thus, the total probability of double reduction at the locus is

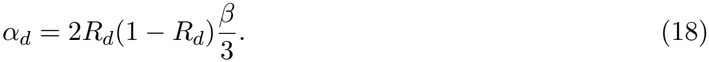

So, if *r*_*s*_ = 0 or *d* = 0, then *R*_*d*_ = 0 and *α*_*d*_ = 0. Also, if *β* = 0, then *α*_*d*_ = 0. For *r*_*s*_ > 0, *R*_*d*_ → 1/2 as *d* → ∞. The largest possible probability of double reduction is given by *β*/6 which becomes the maximum value of 1/6 first proposed by Mather (1936) when *β* = 1 and *R*_*d*_ = 1/2.

We note that the assumption of independent recombination breakpoints in (18) is biologically invalid because the gametic haplotypes in these scenarios are, in reality, two of four products from a single crossover process, sampled without replacement. However, given the limitations of the diploid-based recombination machinery in SLiM, we can still use (18) to make valid comparisons with our coalescent model—which is a single-locus model in that it does not account for recombination explicitly—if we use the device for simulating unlinked loci in SLiM. In particular, setting the SLiM recombination rate equal to 1/2 at a single location adjacent to the centromere forces exactly one crossover event to occur there. Recall that setting even one *r*_*s,i*_ = 1/2 in (16) makes *R*_*d*_ = 1/2. Then Figure 7 of Mather (1935) is realized exactly for the site next to the centromere, and *α* = *β*/6 marginally at every site along the chromosome arm. We do this to facilitate simulations of large numbers of sites whose gene genealogies in the deep-time coalescent process are effectively independent and which all have the same *α*, as in our coalescent model, but without the computational burden of simulating large numbers of chromosomes in SLiM.

That is, again for computational efficiency, we cannot simply set *r*_*s*_ = 1/2 between every pair of sites. Instead we make use of the fact that time is measured in units proportional to *N* generations, specifically *N*_*e*_ in (15), in the deep-time coalescent process. For diploids with partial selfing, Nordborg (2000) showed that recombination occurs on a different time scale than coalescence, but that both are proportional to *N*. We take the product *Nr*_*s*_ as a rough measure of whether adjacent sites will have effectively independent deep-time ancestries. In the standard neutral coalescent model and in the coalescent model with partial selfing, the correlation of coalescence times at linked loci are close to zero when the population-scaled recombination rate between them is much greater than one (Griffiths, 1981; Kaplan and Hudson, 1985; Pluzhnikov and Donnelly, 1996; Simonsen and Churchill, 1997; Nordborg, 2000; Kogan et al., 2026). None of the results we present using this method require sites to be truly unlinked, and we take *Nr*_*s*_ = 50 to represent effective independence in the deeper coalescent ancestry of the sample.

Our first application of the SLiM model is to check whether genetic lineages in a dispersed state fit the predictions of the standard neutral coalescent model when the gene genealogies of all sites are constrained by the same pedigree. Figure 1A shows the average number of generations to the most recent common ancestor for a dispersed sample of size *n* = 10 across 10^4^ loci when *Nr*_*s*_ = 50 (dots) against the corresponding prediction 2(1 − 1/*n*)*N*_*e*_, with *N*_*e*_ in (15), from the standard neutral coalescent model. We set *N* = 5000 and *r*_*s*_ = 0.01 to make *Nr*_*s*_ = 50. Since *N* ≤ *N*_*e*_ ≤ 4*N*, this makes the usual population-scaled recombination rate *ρ* = 2*N*_*e*_*r*_*s*_ ∈ [100, 400] between adjacent sites for all cases we consider below. The fit in Figure 1A is quite close across the range of selfing and double-reduction probabilities, only deviating noticeably when *s* = 0.99. This is not unexpected, as the negligible-outcrossing model may be more appropriate than the partial-selfing model when *N* (1 − *s*) is not very large (Newman et al., 2025).

**Figure 1:**
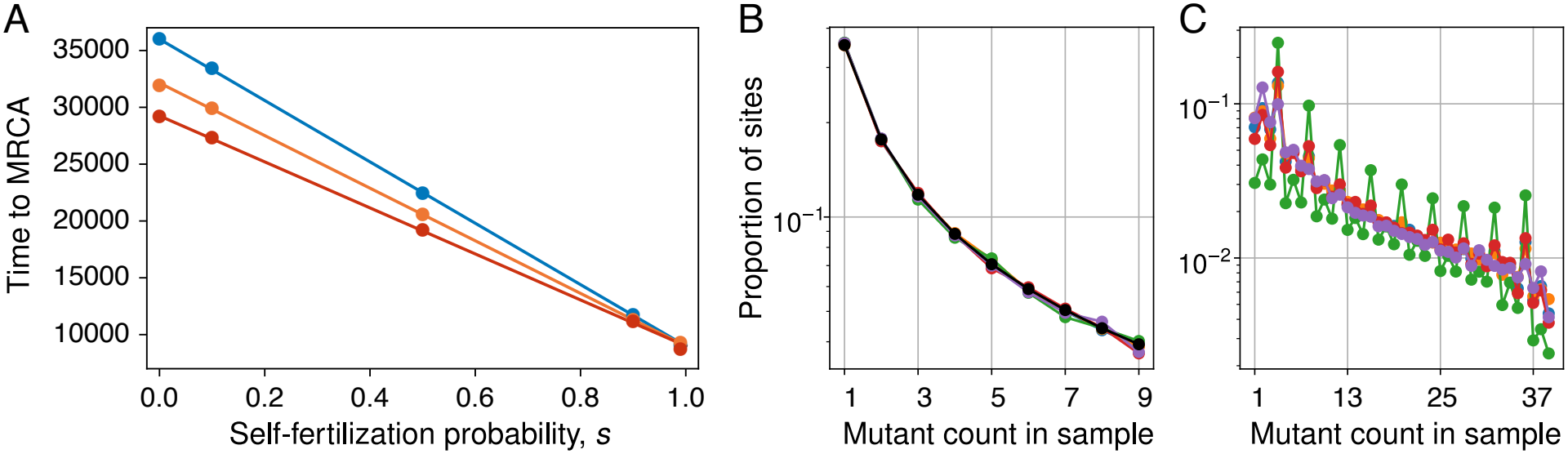
Results of SLiM simulations of 10^4^ sites with effectively independent deep-time ancestries (*Nr*_*s*_ = 50) when all share the same population pedigree, for *N* = 5000. Panel A: Average numbers of generations to the most recent common ancestor for dispersed samples of size *n* = 10 from SLiM (dots) compared to the prediction 2(1 − 1/*n*)*N*_*e*_, with *N*_*e*_ in (15), for the corresponding standard neutral coalescent model (curves), for each pair of *s* ∈ {0, 0.1, 0.5, 0.9, 0.99} and *α* ∈ {0, 1/12, 1/6} (blue, orange, red). Panels B and C: SFS computed from branch lengths of gene genealogies, averaged across sites for a given sample of *n* = 10 individuals with *α* = 0 and *s* = 0.9. Panel B and C shows the SFS when one allele or all four alleles are sampled from each individual, respectively. Black dots are the expectation from the standard neutral coalescent model. Different colors represent different independent samples of individuals taken on the same pedigree.

Figures 1B and 1C display SFS for samples of *n* = 10 individuals, conditional on the pedigree for the same *N* = 5000 and *r*_*s*_ = 0.01, but focusing on the case *s* = 0.9, *α* = 0. As we detail in the next section, the effect of the pedigree is concentrated in the recent ancestries of sampled individuals, not in the deeper ancestry. Resampling the *n* = 10 individuals here is a proxy for resampling the pedigree. In Figure 1B, a single allele is sampled from each individual, representing a dispersed sample. As anticipated, the results are close to the SFS of the standard neutral coalescent model (black) and do not differ significantly among pedigrees. In Figure 1C, all four alleles are sampled from each individual. In this case, the pedigree has a strong effect, with the SFS showing distinct peaks for mutant counts at multiples of 4, and noticeable additional peaks at mutant counts at multiples of 2. Blischak et al. (2020, Fig. 1) found SFS with peaks at multiples of 2 in diploids with partial selfing, on average, not conditional on the pedigree. These SFS effects are among the patterns of genetic variation our conditional coalescent model will explain as results of IBD in the recent ancestries of sampled individuals.

### Patterns of identity by descent for tetraploid individuals

In this section, we derive the probabilities of five possible patterns of IBD for the four alleles at a single locus in a tetraploid individual. First, we use the traditional approach in which probabilities of events are averages over possible outcomes of reproduction, or marginal to the population pedigree. Next, we describe IBD conditional on the particular recent ancestry of an individual. Thus, what follows are analyses of just the fast parts of coalescent processes, either averaged over the population pedigree or conditional on the population pedigree. With respect to Lemma 1 of Möhle (1998a), here we are concerned only with the matrix **A**, but now for the ancestry of all four alleles in an individual back to a dispersed state.

#### Individual identity by descent marginal to the pedigree

Consider a sample of all four alleles at a locus in a single autotetraploid individual. Since two diploid gametes united to form the individual, we know that the genetic lineages of the sample include both alleles from both gametes. We model the ancestry of the sample with a Markov chain that records how lineages are distributed among individuals and gametes in the past, back to the time they reach a dispersed state. The 21 possible states of the sample are shown in Table 1. As before, we use [] to represent individuals and () to represent gametes. In addition to • and ○ for ancestral genetic lineages with one and two descendant in the sample, we use △ and ◊ to denote ancestral genetic lineages with three and four descendants in the sample. The sample begins in state 1, with four •. Then, for example, if these all coalesce in a single generation, they become a single ◊. This can occur but requires both selfing and double reduction.

**Table 1:** The 21 possible ancestral states of a sample used to model the recent ancestry of the four alleles at a locus in an autotetraploid individual. [] represents an individual, () represent a gamete, and •, ○, △ and ◊ denote ancestral genetic lineages with one, two, three and four descendants in the sample. Note: () is omitted when an individual contains a single ancestral lineage, e.g. [(△)] becomes just [△].

|  |  |  |
|---|---|---|
| 1. [(● ●)(● ●)] | 8. [(● ○)(●)] | 15. [(● △)] |
| 2. [(● ●)][(● ●)] | 9. [(● ●)(○)] | 16. [(●)(△)] |
| 3. [(● ●)][(●)(●)] | 10. [(● ○)][●] | 17. [△][●] |
| 4. [(●)(●)][(●)(●)] | 11. [(● ●)][○] | 18. [(○ ○)] |
| 5. [(● ●)][●][●] | 12. [(●)(○)][●] | 19. [(○)(○)] |
| 6. [(●)(●)][●][●] | 13. [(●)(●)][○] | 20. [○][○] |
| 7. [●][●][●][●] | 14. [○][●][●] | 21. [◇] |

The transition probability matrix **A** of the fast process describing the recent ancestry of the four lineages, obtained in the traditional way by averaging over outcomes of reproduction or the pedigree, is given in Supplementary Material Section 1. States 7, 14, 17, 20 and 21 are dispersed states and are absorbing. Again, by Lemma 1 of Möhle (1998a), the limit matrix

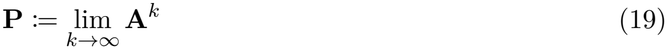

describes the outcome of the fast process.

The entries in the first row of **P**, which can be obtained by first-step analysis (Pinsky and Karlin, 2010, Section 3.4), are

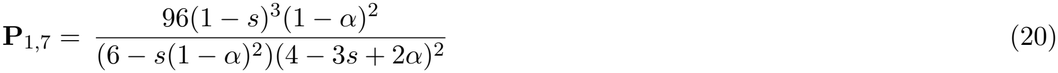

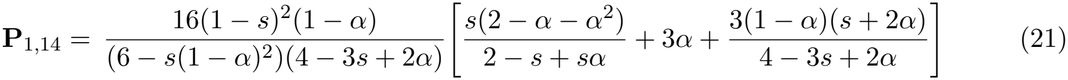

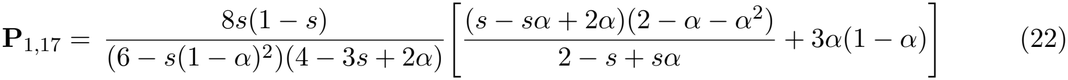

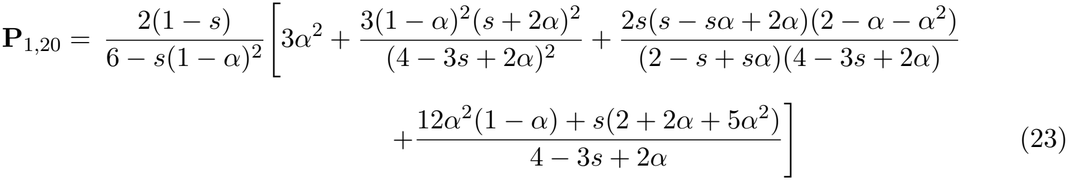

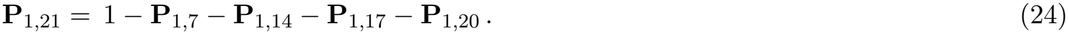

The terms inside the brackets in (21), (22) and (23) correspond to the different ways the sample can get to those dispersed states, 14, 17 and 20, respectively. In (23) for example, 3*α*^2^ comes from jumping directly to state 20 from state 1, and the next terms are for getting there via states 2, 3 and 4, via states 8 and 9, and via states 11, 13, 18 and 19, respectively.

Equations (20) through (24) are the probabilities of five possible patterns of IBD at a locus in an autotetraploid individual. Being obtained from the fast-process matrix **A**, they quantify IBD over the recent ancestry of the individual back to the first time the ancestral lineages of its four alleles are in a dispersed state. Let *Y* denote the random outcome of this fast process at a locus in an individual. Equations (20) through (24) are also implicit averages over the pedigree. We make this explicit by introducing graphical representations of the five IBD states and writing

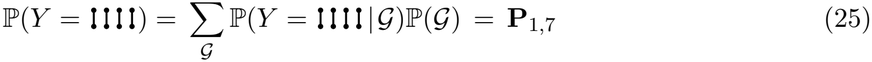

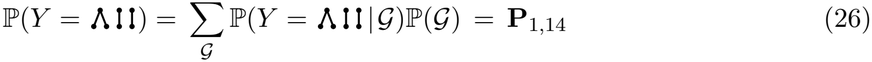

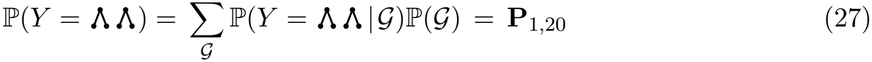

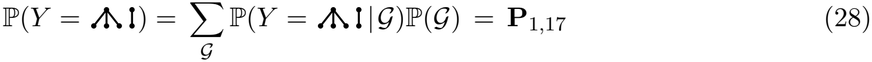

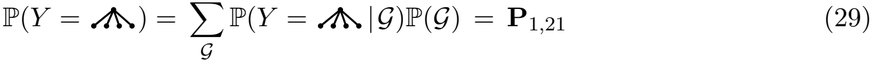

where, for convenience in what follows, we have switched the order of the third and fourth outcomes with respect to their order in **A**. Four of them, (21) to (24) or (26) to (29), are tetraploid inbreeding coefficients. The fifth IBD pattern 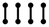 indicates the absence of any inbreeding effect.

Note that, to facilitate computation, we have ignored any possible labels that the four alleles might be given, such as whether two are in the same or in different gametes. The resulting five patterns of IBD correspond to the integer partitions of the number 4, with *p*(*n*) in Abramowitz and Stegun (1964, Section 24.2.1) being the extension to general ploidy level *n*.

Following the tradition of using *f* and *F* for inbreeding coefficients or probabilities of IBD, we will denote these

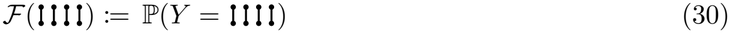

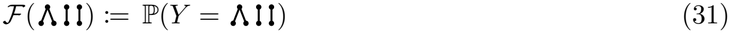

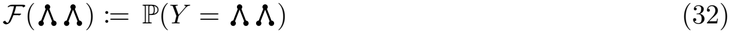

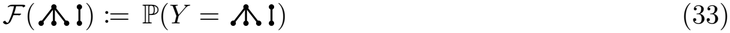

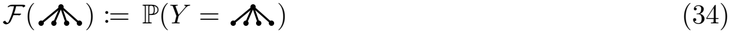

with extensions 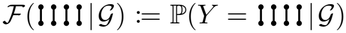, etc., for the IBD probabilities of an individual conditional on the pedigree. Table S1 in Supplementary Material provides a guide to key variables and notational conventions. We do not specify a particular individual in (25) through (29), or in (30) through (34), because averaging over the pedigree gives the same predictions for every individual. They are deterministic predictions from the model, functions just of *s* and *α*.

These results provide a new way to compute tetraploid genotype frequencies, although the following should certainly be considered implicit in Haldane (1930) and Bennett (1968). Consider a locus ‘A’ with two alleles which differ by state: “wildtype” *A* and “mutant” *a*. There are five possible genotypes: *AAAA, AAAa, AAaa, Aaaa* and *aaaa*. Let *X* denote the random genotype of a sampled individual and *q*_*a*_ and *p*_*a*_ = 1 − *q*_*a*_ denote the frequencies of *A* and *a* in the population. We assume that each lineage in a dispersed state is of type *A* with probability *q*_*a*_ and of type *a* with probability *p*_*a*_. The predicted frequencies of the five possible genotypes can be written

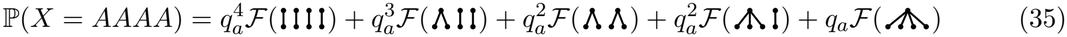

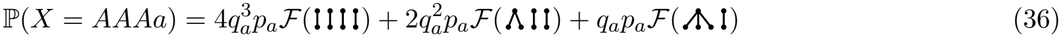

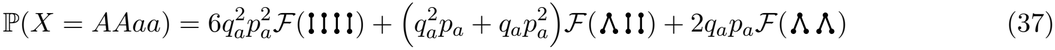

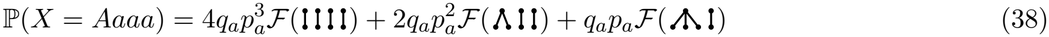

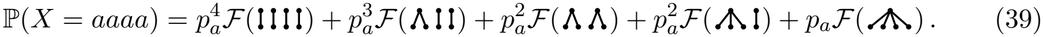

The terms on the right-hand sides are the probabilities of the IBD patterns times the probabilities that the dispersed ancestral lineages are of the correct allelic types to produce each genotype. These reproduce the results of Bennett (1968), though importantly using the corrected expressions of Glendinning (1989). Restricting to the case of no double reduction (*α* = 0) and rewriting in terms of *λ* = 1 − *s* and *u* = *q*_*a*_/*p*_*a*_, these also reproduce the corresponding frequencies of the five genotypes on page 368 of Haldane (1930). When *s* = 0, they reproduce the results of Geiringer (1949a), conveniently summarized in equations (1) and (3) in Luo et al. (2006).

Figures 2A and 2B show the frequencies of the five possible patterns of IBD, (20) through (24). Figures 2C and 2D show the frequencies of the five possible genotypes, (35) through (39). In both cases, these are displayed as functions of *s*, for the two extremes *α* = 0 and *α* = 1/6 in Mather (1936). Intuitively, as *s* approaches 1, the probability that all four alleles coalesce in the fast process of the recent ancestry, 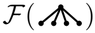, also approaches 1. This is true regardless of *α*. Also intuitively, when *α* = 0, the probability that all four alleles remain distinct in the fast process of the recent ancestry, 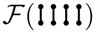, approaches 1 as *s* approaches 0. Double reduction increases IBD, in particular causing appreciable probabilities of the two pairwise patterns of IBD, 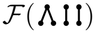 and 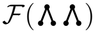, even in the absence of selfing (*s* = 0 in Figure 2B).

**Figure 2:**
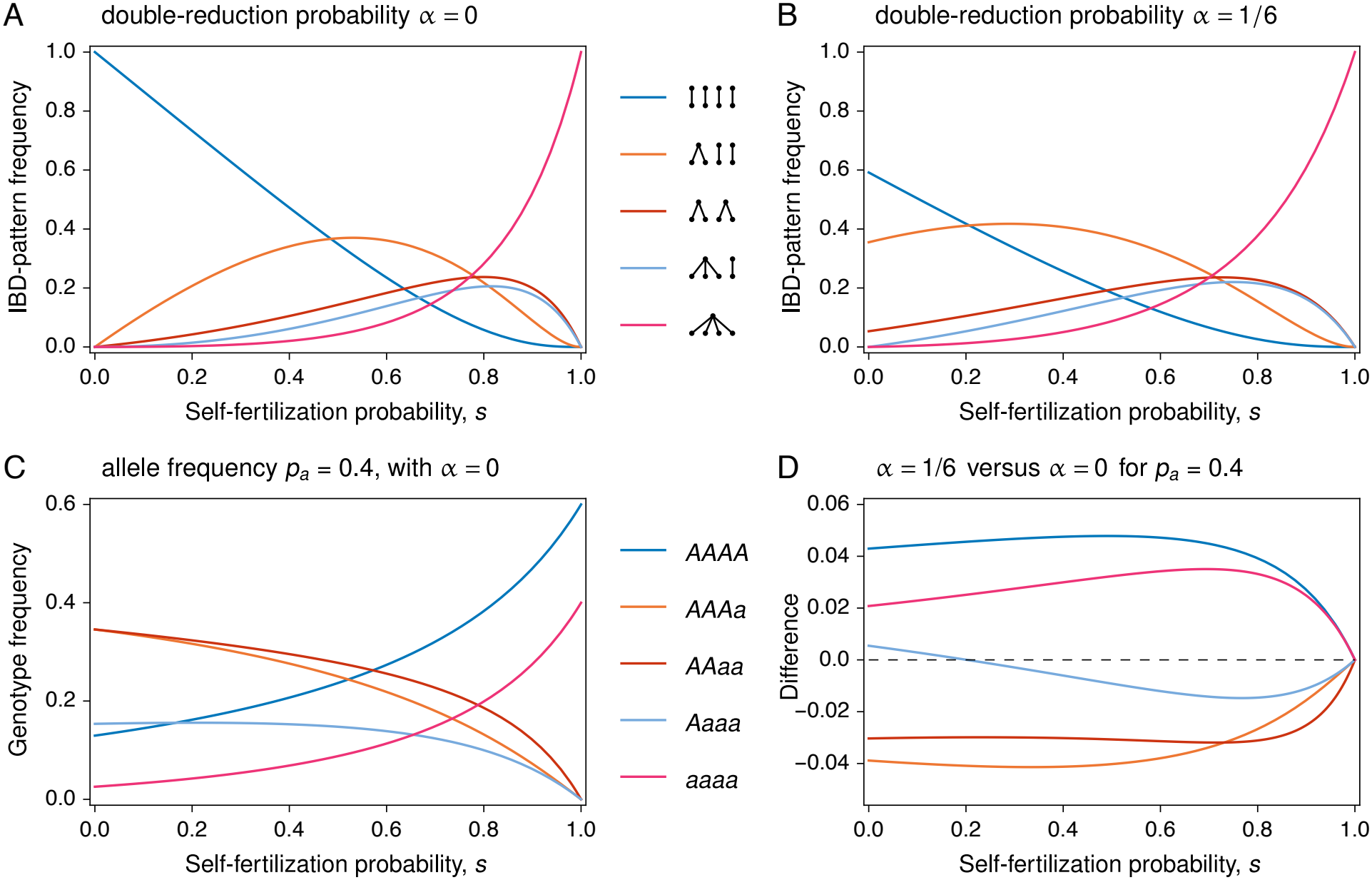
Panels A and B: Probabilities of the five possible IBD patterns for the four alleles at a single locus in an autotetraploid individual, from (20) through (24), over the full range of the probability of selfing, *s*, for the smallest (*α* = 0 in A) and largest (*α* = 1/6 in B) values of the probability of double reduction. Panel C: Probabilities of the five possible genotypes for an autotetraploid individual at a single locus with two alleles, from (35) through (39), for the same parameters as in A. Panel D: The five genotype frequencies when *α* = 1/6 minus the frequencies when *α* = 0, as a function of the selfing probability. For both pairs of plots, the single legend applies to both the panels.

The effects of increasing *s* on the genotype frequencies are similarly intuitive, for example converging in Figure 2C to an effectively haploid result when *s* = 1, with ℙ(*X* = *AAAA*) = 1 − *p*_*a*_ and ℙ(*X* = *aaaa*) = *p*_*a*_. The effects of increasing *α* are subtler. For example, one might expect that increasing *α* from 0 to 1/6 would always increase the probability of observing genotype *AAaa*. But as Gerard (2023, Fig. 1, ploidy 4, dosage 2) shows, this is not the case when *p*_*a*_ = 0.4. Figure 2D shows the effect that increasing *α* has on all five genotype frequencies as functions of *s* in this case. The values at *s* = 0 are identical to the corresponding ones in Gerard (2023, Fig. 1). Equation (37) shows the three ways of getting genotype *AAaa*. Changes in *α* affect the magnitudes of 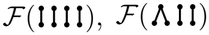 and 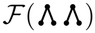, which receive weights depending on *p*_*a*_. For *p*_*a*_ = 0.4, the main contribution to ℙ(*X* = *AAaa*) comes from 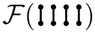 when *s* is small and from 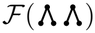 and when *s* is large. In these ranges of *s*, 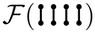 and 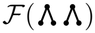 are both decreasing functions of *α*. This can be seen most clearly for 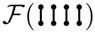 at small values of *s* in Figures 2A and 2B.

The admittedly non-biological extreme of complete double reduction, *α* = 1, also leads to an intuitive result, namely an effectively diploid model in which every gamete is homozygous, since then *f*_1_ = 1 from (6). In this case (35) through (39) reduce to just three genotypes, with ℙ(*X* = *AAAA*) + ℙ(*X* = *AAaa*) +ℙ(*X* = *aaaa*) = 1, the frequencies of which are identical to those of the three possible genotypes in the diploid partial-selfing model, with 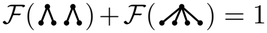 and 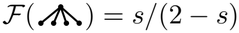, cf. Haldane (1924) and Nordborg and Donnelly (1997).

For details about the derivation of (20) through (24), see Supplementary Material, Section 1 and the Mathematica (Wolfram Research, Inc., 2024) notebook `autotetraploidIBDmarg.nb` available at [https://github.com/mgaynor1/AutoCoal], which also details the comparison of (35) through (39) to the corresponding results of Haldane (1930), Bennett (1968) and Geiringer (1949a).

#### Individual identity by descent conditional on the pedigree

Here we develop a method of computing the probabilities of the five possible IBD patterns at a single locus in an autotetraploid individual conditional on the population pedigree. Again, we take for granted that the overall structure of conditional coalescent processes described in Newman et al. (2025) for diploids can be extended to autotetraploids. As throughout, we take *s* to be constant, corresponding to the partial-selfing model which holds in the case *N* (1 − *s*) → ∞. The result is a separation of time scales, in which the recent part of the ancestry of a sample depends on the relevant recent parts of the pedigree but the ancient long-term process of coalescence does not depend on the pedigree and is identical to the corresponding average coalescent process. The SLiM simulation results in Figure 1 support this approach.

Any individual we might sample from the population was produced by selfing with probability *s* and the same is true of its parent(s), grandparent(s) and so on. Let *U* denote the random number of generations of selfing in an individual’s ancestry back to the first outcrossing event. If *s* is constant and outcomes in different generations are independent, then

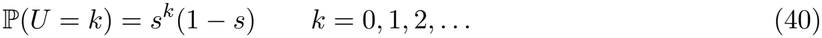

which is a geometric distribution with mean *s*/(1 − *s*). Equation (40) and related distributions can be used to describe variation among individuals within a population (Cockerham and Rawlings, 1967; Weir and Cockerham, 1973; Campbell, 1986; Kelly, 1999a,b, 2007; Lande and Porcher, 2015). What Newman et al. (2025) proved is that, in the limit *N* → ∞, the value of *U* for an individual is the only relevant information about that individual encoded in the population pedigree.

In the diploid case, due to Mendelian segregation, the ancestry of the two alleles in an individual can be modeled as a series of fair coin tosses, determining whether the two coalesce or remain distinct in each generation of selfing. Given an ancestry with *k* ≥ 1 generations of selfing: they coalesce in one of the generations 1 through *k* with overall probability 1 − 2^−*k*^ or they remain distinct in all *k* generations with probability 2^−*k*^ . If distinct, they necessarily separate at the first outcrossing event. Once in the dispersed state [•][•], they enter the long-term process of coalescence given by the standard neutral coalescent process with time measured in units of *N*_*e*_ = (2 − *s*)*N* generations (Nordborg and Donnelly, 1997; Möhle, 1998a; Newman et al., 2025).

The recent gene-genealogical ancestry of an autotetraploid individual differs from this in two important respects. First, there are more possible states and events in the ancestry of the four alleles in each generation, cf. Table 1, beyond the simple ‘coalesce’ or ‘remain distinct’ of a diploid. Second, the transition to a dispersed state and the subsequent long-term coalescent process does not necessarily occur at the first outcrossing event. For example, it is possible for all four alleles to be distinct when the first outcrossing event occurs, in which case they separate into two pairs in the gametes tracing back to the two parents involved in the outcrossing event.

In order to compute the five IBD probabilities, it is necessary to follow the ancestry of the individual farther back into the past. At the first outcrossing event, the sampled individual’s genealogy splits into to two new ancestral lineages, each with its own ‘*k*’ encoded in the pedigree. But since pairs of genetic lineages in an autotetraploid can travel together in gametes at subsequent outcrossing events, there is never any guarantee that the ancestral genetic lineages of the sample will be in a dispersed state. Of course, after some number of additional outcrossing events along each ancestral line the, chance of still being in a non-dispersed state will be very small.

We propose the following approximate method to calculate the five IBD probabilities conditional on the recent ancestry of the individual. Figure 3 depicts our strategy. We model the individual’s ancestry back to a ‘cutoff level’ when there are 2^*r*^ lineages resulting from *r* outcrossing events along each ancestral lineage. In Figure 3, *r* = 3. We model the genetic ancestry of the four alleles back through this ancestral tree. A detailed description of the method is given in Supplementary Material Sections 2.1 and 2.2. The following two paragraphs provide a brief overview.

**Figure 3:**
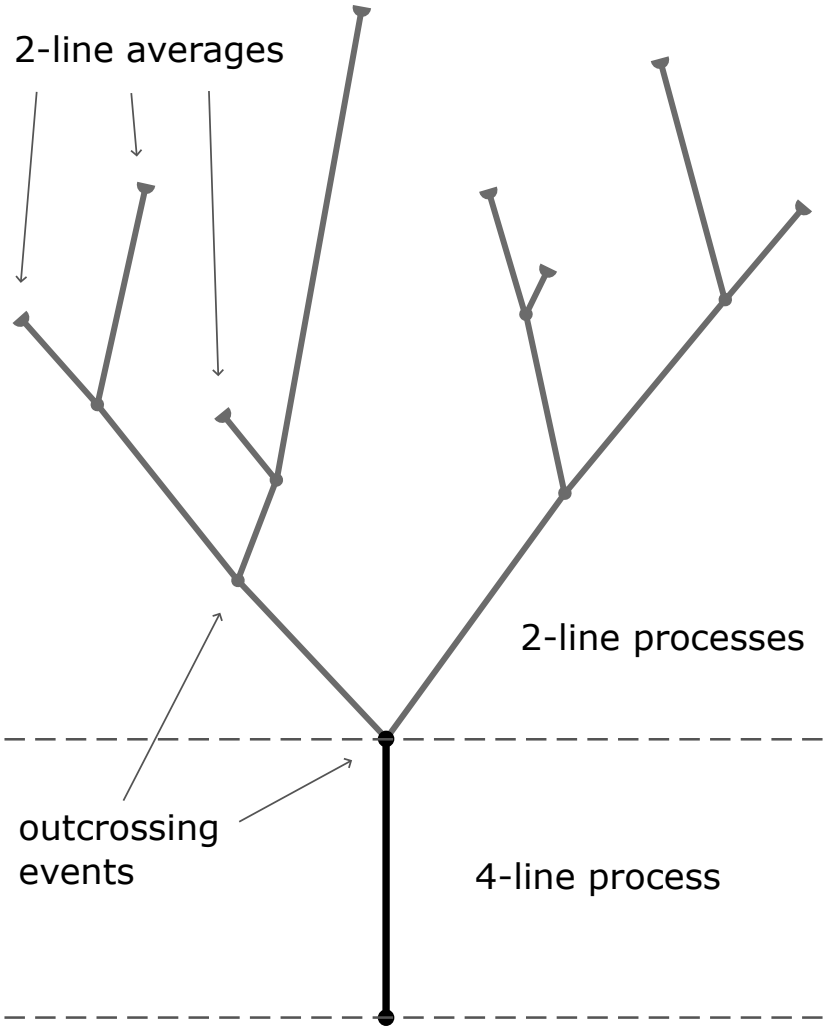
The recent ancestry of a single individual, illustrating the method for computing the five IBD probabilities conditional on the pedigree. The lower black dot represents the individual. The thick black line represents the individual’s ancestry back to the first outcrossing event, the upper black dot. Thinner gray lines represent the individual’s subsequent ancestral lineages, emanating from each outcrossing event, the gray dots. Here, the ‘cutoff level’ is *r* = 3. Each lineage at the cutoff level is terminated by an (*r* + 1)th outcrossing event (gray half-dots). The lengths of all lineages are i.i.d. random variables with distribution (40). The conditioning stops at cutoff level *r*, and the average prediction (5) is applied to each of the 2^*r*^ deeper ancestral lines (implicitly above the gray half-dots). The 4-line process is described by (S24), the 2-line process for each (gray) lineage higher up in the ancestry is described by (S17), and the two are connected as in (S55).

Our calculation decomposes the tree into its branches, each of which includes a number of generations of selfing and one generation of outcrossing. The initial branch represents the immediate ancestry of the sampled individual. This branch is special because it contains four genetic lineages.

At the outcrossing event which terminates this branch, the two gametes in the individual trace back to the two parents which start two new branches. These two branches and all the more ancient branches in the tree contain at most two genetic lineages, as this is the maximum number of ancestral alleles in a gamete (at the first outcrossing event). Thus, two different conditional Markov processes describe genetic ancestries within the branches of the ancestral tree given their lengths. We refer to these as the ‘4-line process’ and the ‘2-line process’.

Again, there is no guarantee that the ancestral genetic lineages will have reached a dispersed state at the top of this tree. Recall that the overall genetic ancestry of the four alleles in the sampled individual has eventually to reach one of the dispersed states, 7, 14, 17, 20 or 21 in Table 1, for the recent part of the ancestry to be complete. Again, these five states correspond to the five IBD patterns, with marginal probabilities given by (20) through (24). In order to guarantee that the ancestral genetic lineages of the sample reach one of these states, we approximate the entirety of the deeper genetic ancestry above our cutoff level using the marginal or average outcomes of the ‘2-line process’, given by the matrix **P** in (5).

The computation is just matrix multiplication, as detailed in Supplementary Material Sections 2.1 and 2.2, and in Mathematica (Wolfram Research, Inc., 2024) notebooks `2lineprocess.nb` and `4lineprocess.nb` available at https://github.com/mgaynor1/AutoCoal. There we show that by averaging over ancestral trees, i.e. averaging over the numbers of selfing generations for all the branches in the ancestral tree, we can recover the five marginal IBD probabilities, (20) through (24). Further, in Supplementary Material Section 2.3, we present simulations suggesting that a cutoff level of *r* = 3 or *r* = 4 should be sufficient to capture the effects of the pedigree on individual IBD with high accuracy.

In the previous subsection we took the traditional approach, implicitly averaging over the pedigree to obtain expressions for the five IBD probabilities (20) through (24). Let

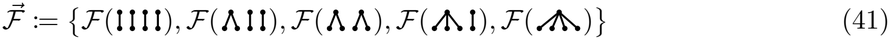

be the vector of those marginal probabilities. Our computation of the five IBD probabilities conditional on the pedigree can be understood as follows. We assume the mathematical existence of the limiting population pedigree *G*^(*N*)^ → *G* as *N* → ∞. Based on the results of Newman et al. (2025) for diploids with partial selfing, we further assume that

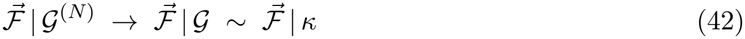

in which *κ* represents the recent ancestry of the sampled individual. As the fast-process matrix **P** is defined as a limit, e.g. (5) or (19), implicitly *κ* must be considered to trace back an arbitrarily large number of generations into the past.

The approximation we have proposed conditions just on *κ* back through the *r*th branching event along each ancestral lineage, stopping at the (*r* + 1)th and replacing deeper parts of this ancestry with their marginal expectations. We are assuming that the resulting vector,

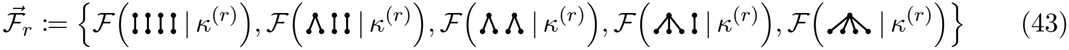

in which *κ*^(*r*)^ is the collection of all ‘*k*-values’ for the branches in the ancestral tree with cutoff level *r*, will be approximately equal to the 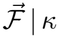 on the right in (42). The simulation results for *r* ∈ {0, 1, 2, 3, 4, 6} in Supplementary Material support this in the sense that the probability of reaching one of the five dispersed states within the ancestral tree is high even for *r* = 4 (Figure S1) and that 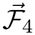 approximates 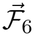 closely when both are computed on the same ancestral tree (Figure S2). For larger probabilities of selfing, even *r* = 3 makes a fine approximation.

The marginal predictions in the vector 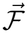 are deterministic functions of the model, depending on *s* and *α* as detailed in (20) through (24). In contrast, the conditional predictions in 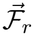 are deterministic functions of the random pedigree. More precisely, they are deterministic functions of the recent pedigree ancestry of the sampled individual, approximated by *κ*^(*r*)^. Variation in *κ*^(*r*)^ leads to variation in the five IBD probabilities. As in Newman et al. (2025), this can be thought of in two ways: as variation of possible outcomes of the population pedigree or as variation of recent ancestries among individuals sampled on the same population pedigree. Owing to the assumption *N* → ∞ in the coalescent model, the recent ancestries of a finite sample of *n* individuals will be equivalent to *n* independent draws from the distribution of *κ*^(*r*)^.

The population process which produces the pedigree and *κ*^(*r*)^ depends on *s* but not *α*. Given *κ*^(*r*)^, the five IBD probabilities are functions of *α*. As a basic check of agreement between the SLiM model and the coalescent model, we used SLiM to generate a single 25-generation population pedigree, with *N* = 250000 and *s* = 0.5, then extracted from this the recent ancestries of 1000 individuals. The number of generations, 25, was obtained by considering the tallest branches of 10^5^ ancestral trees simulated in the coalescent model using cutoff level *r* = 4, among which only a fraction 0.00036 were taller than 25 generations. We then found a population size which would make it highly likely that all branches in the ancestral tree of a single individual would remain distinct in the SLiM simulations. Specifically, we computed the chance of no overlap of ancestries among 16 lineages, roughly as 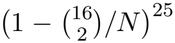, and found a chance 0.988 when *N* = 250000. The latter calculation is conservative because it assumes that the maximum possible number of 16 lineages, 2^4^ when *r* = 4, are present in all generations.

For two extracted recent ancestries without such overlap, Figure 4 displays the five IBD probabilities as a function of *α*, obtained either numerically using the coalescent model or computationally using SLiM by simulating the ancestries of 5000 independent loci and recording their IBD states in generation 25. As Figure 4 shows, the recent ancestries of these two individuals give them quite different patterns of IBD. This is primarily due to the fact that the second individual is more inbred than the first, being itself the product of two generations of selfing.

**Figure 4:**
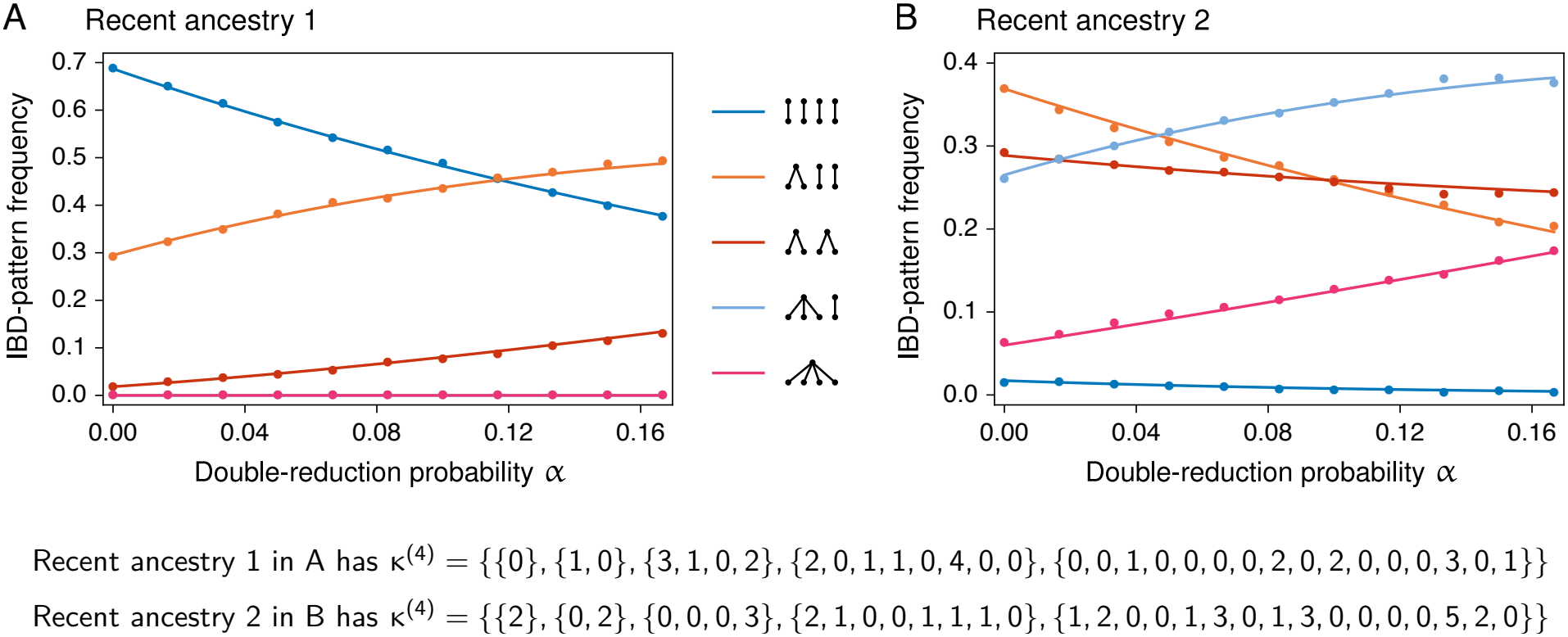
Probabilities of the five IBD patterns, as functions of *α*, for two different recent ancestries. Smooth, expected curves are based on 101 values of *α* evenly spaced from 0 up to 1/6, computing IBD probabilities for each pedigree using (S55) as described in Supplementary Material. Filled circles are the means from 5000 simulation replicates using SLiM at 11 values of *α* evenly spaced from 0 up to 1/6. The legend between the panels applies to both. In the notation for the recent ancestries, *κ*^(4)^, the first element is the number of selfing generations back to the first outcrossing event, followed by the numbers for the branches at each higher level of the tree, always from left to right for the tree as depicted in Figure 3. In each case, the 31 elements of *κ*^(4)^ are independent draws from the geometric distribution in (40) with *s* = 0.5.

Figure 5 shows six example distributions of individual IBD probabilities, for *s* ∈ {0.1, 0.5, 0.9} and *α* ∈ {0, 1/6}, for the three IBD patterns with the largest marginal probabilities for each *s* ∈ {0.1, 0.5, 0.9}; see Figures 2A and 2B. Figures S3 through S8 display series of histograms for *r* ∈ {0, 1, 2, 3, 4, 5, 6} and for all five IBD patterns. They demonstrate that there is substantial variation among individuals in the probabilities of the five possible IBD patterns, also that *r* = 4 or *r* = 3 is generally sufficient to describe the variation. The distributions take a variety shapes and are distinctly multimodal. As a balance between precision and readability, the histograms displayed were made using 100 equal-width bins. The peaks in them are highly repeatable, not due to sampling error given the finite number of simulated ancestries. But some of the finer details of these distributions cannot be discerned by dividing the unit interval this coarsely. Figure S10 illustrates this for *s* = 0.5 and *α* = 0, using 500 bins. Additional, smaller peaks in the distribution become apparent, further emphasizing the complexity of these distributions.

**Figure 5:**
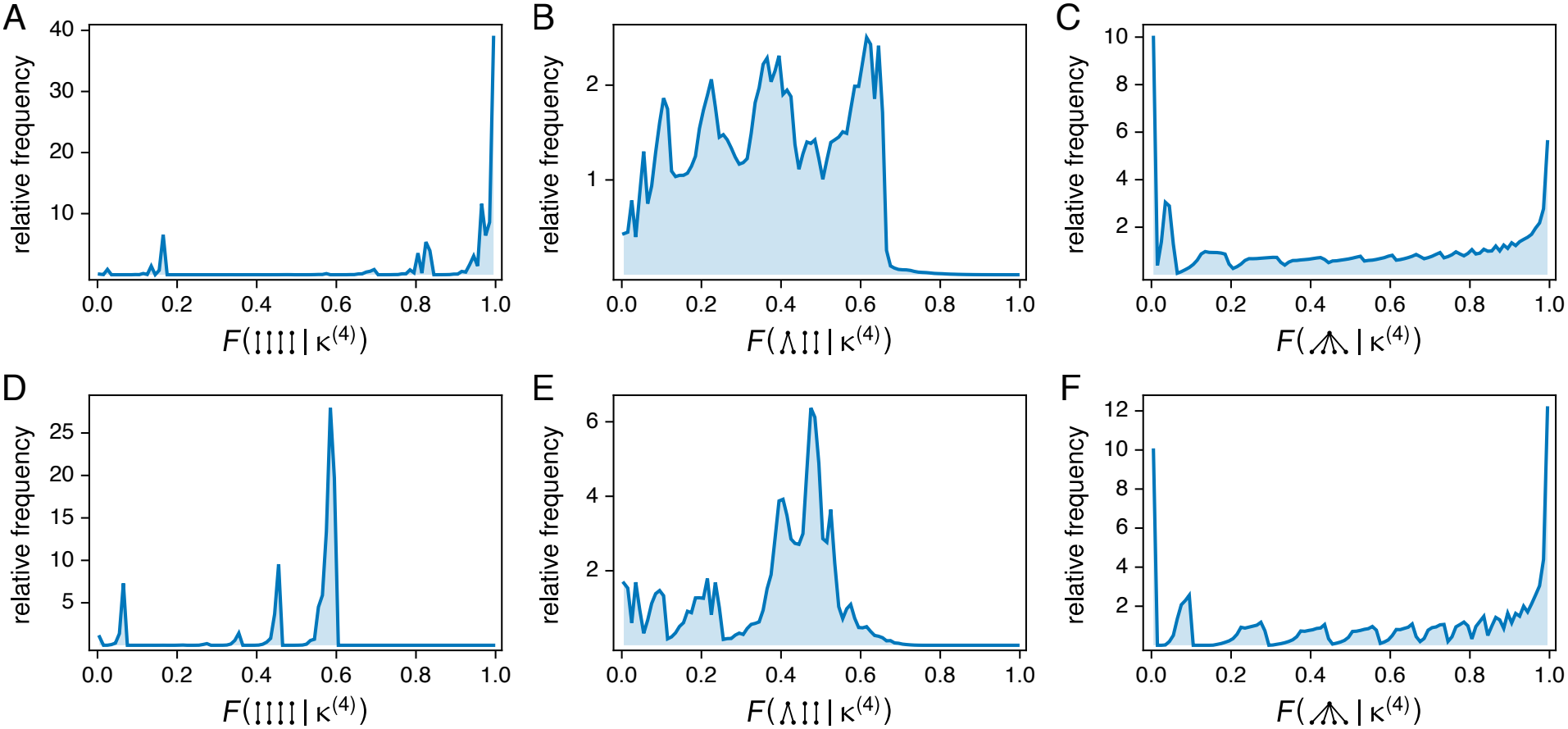
Histograms of probabilities of IBD conditional on the recent pedigree ancestry of an individual, for cutoff level *r* = 4 and six cases of *s* and *α*: top-row panels (A,B,C) have *α* = 0; bottom-row panels (D,E,F) have *α* = 1/6; left-column panels (A,D) have *s* = 0.1; middle-column panels (B,E) have *s* = 0.5; right-column panels (C,F) have *s* = 0.9. Values of the conditional probabilities of IBD were computed using (S55) for 10^7^ simulated ancestral trees for each case, and placed into one of 100 equal-width bins spanning the unit interval (horizontal axis). The total counts in each bin were divided by 10^5^, that is by the expected number for a uniform[0, 1] distribution. The corresponding marginal values or means of these distributions, from (20), (21) and (24), are 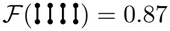 in A; 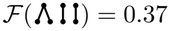 in B; 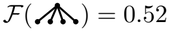 in C; 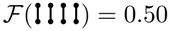 in D; 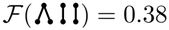 in E; 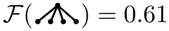 in F. Histograms for all five patterns of IBD and for *r* ∈ {0, 1, 2, 3, 4, 5, 6} are shown in Figures S3 through S8.

The peaks in all of these distributions reflect the discrete outcomes for the ancestral tree of the individual. This is most obvious when the number of probable ancestries is relatively small, that is for small values of the assumed cutoff level *r*, and when *s* is either small or large. For example, for Figure 5D which has *s* = 0.1, we can gain some intuition by considering outcomes of *κ*^(1)^. Then the ancestral tree is just a Y with a 4-line stem and two 2-line branches. Figure 5D is based on *κ*^(4)^, but larger ancestries always have these firsts three elements. Table 2 shows the most likely outcomes *κ*^(1)^, and their probabilities from (40). The outcomes listed account for about 95% of ancestral trees. The third column in Table 2 gives the associated probabilities for the IBD pattern displayed in Figure 5D. These values give the positions of the major peaks in Figure 5D, while the values in the second column give the probabilities of (or shaded areas under) the peaks. The outcomes in Table 2 entirely explain the major peaks in the corresponding panel for *r* = 1 in the first column in Figure S4, whereas in Figure 5D there is additional variation due to the numbers of selfing generations for branches higher up in the ancestral tree.

**Table 2:**
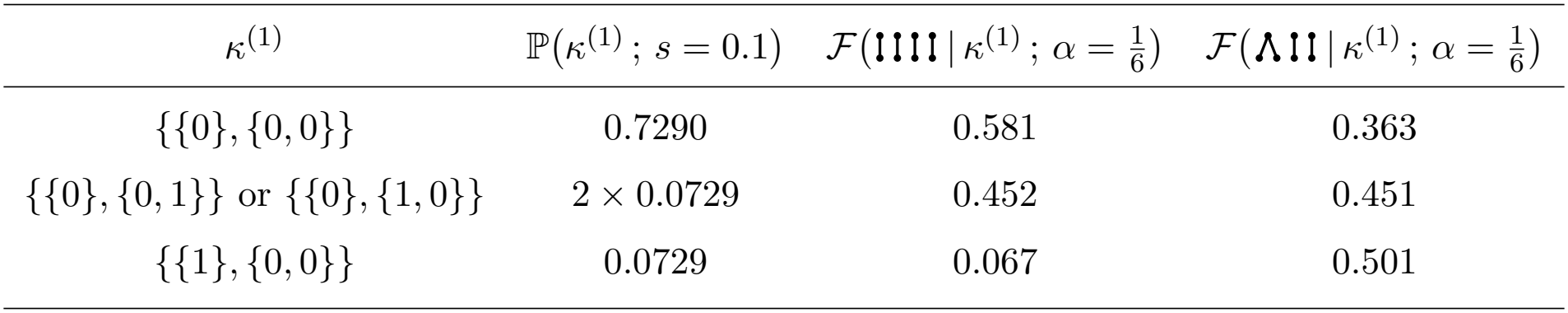
Outcomes for the ancestral tree of an individual assuming *r* = 1 (first column). The notation for *κ*^(1)^ is like that in Figure 4. When *s* = 0.1, the most likely event is no selfing generations in the ancestry (first row), followed by the event that one of the individual’s grandparents is selfed (second row), then by the event that the individual is selfed (third row). The probabilities of these events (second column) are three-term products of (40), e.g. ℙ(*U* = 0)^3^ = (1 − *s*)^3^ = 0.729 in the first row. The probabilities of IBD patterns (third and fourth column) are computed using (S55) as described in Supplementary Material.

| *κ*<sup>(1)</sup> | ℙ(*κ*<sup>(1)</sup>; *s* = 0.1) | ℱ(IIII \| *κ*<sup>(1)</sup>; *α* = 1/6) | ℱ(ΛII \| *κ*<sup>(1)</sup>; *α* = 1/6) |
|---|---|---|---|
| {{0}, {0, 0}} | 0.7290 | 0.581 | 0.363 |
| {{0}, {0, 1}} or {{0}, {1, 0}} | 2 × 0.0729 | 0.452 | 0.451 |
| {{1}, {0, 0}} | 0.0729 | 0.067 | 0.501 |

From (43), it is clear that the each ancestral tree specifies the probabilities of all five IBD patterns. This is not visible in Figure 5 or Figures S3 through S8, which plot each distribution marginally. For low rates of selfing, cf. Figure 2, two IBD patterns account for the bulk of the probability. The third column of Table 2 gives the probability of the most frequent pattern. The fourth column of Table 2 gives the probability of the other, and explains the complementary probabilities or positions for the peaks in the corresponding panel for *r* = 1 in the second column in Figure S4.

Due to computational constraints, is it not feasible using SLiM to investigate the fine details of these distributions of the probabilities of IBD patterns. Our SLiM model generates and stores whole population pedigrees, whereas our coalescent model generates recent ancestries of individuals in an effectively infinite population. Our SLiM model estimates IBD probabilities for an individual by simulating genetic transmission through the pedigree many times (i.e. for many loci) and recording the outcomes, whereas our coalescent model computes IBD probabilities for recent ancestries numerically as in (S55). There are also two ways we could use SLiM here: simulate many population pedigrees and sample a single individual on each or sample many individuals on one simulated population pedigree. We take the second approach because it is faster and because it mimics the usual sampling structure of population-genetic data.

Figure 6 compares histograms of IBD probabilities conditional on the recent pedigree ancestry of an individual when the SLiM model and the coalescent model are used in this same way. Probabilities were estimated by simulating IBD patterns at 1000 loci given the recent ancestries of 1000 individuals. In the coalescent model, we used cutoff level *r* = 4 to generate recent ancestries in all six cases. For SLiM, we computed *N* and the number of generations of the pedigree for *s* = 0.1 and *s* = 0.9 by the method used for *s* = 0.5 in Figure 4. This gave *N* = 100000 and 10 generations for *s* = 0.1 and *N* = 1.5 × 10^6^ and 150 generations for *s* = 0.9. The latter was prohibitive for the SLiM model, so we redid the calculation using *r* = 3 and obtained *N* = 290000 and 125 generations. For *s* = 0.5 we used the same, previously computed *N* = 250000 and 25 generations. Even at the coarse scale of Figure 6, the distributions of IBD probabilities in SLiM and the coalescent model appear highly consistent. The same conclusion can be drawn from Supplementary Material Figure S9 which displays the histograms for all five possible IBD patterns across the six cases.

**Figure 6:**
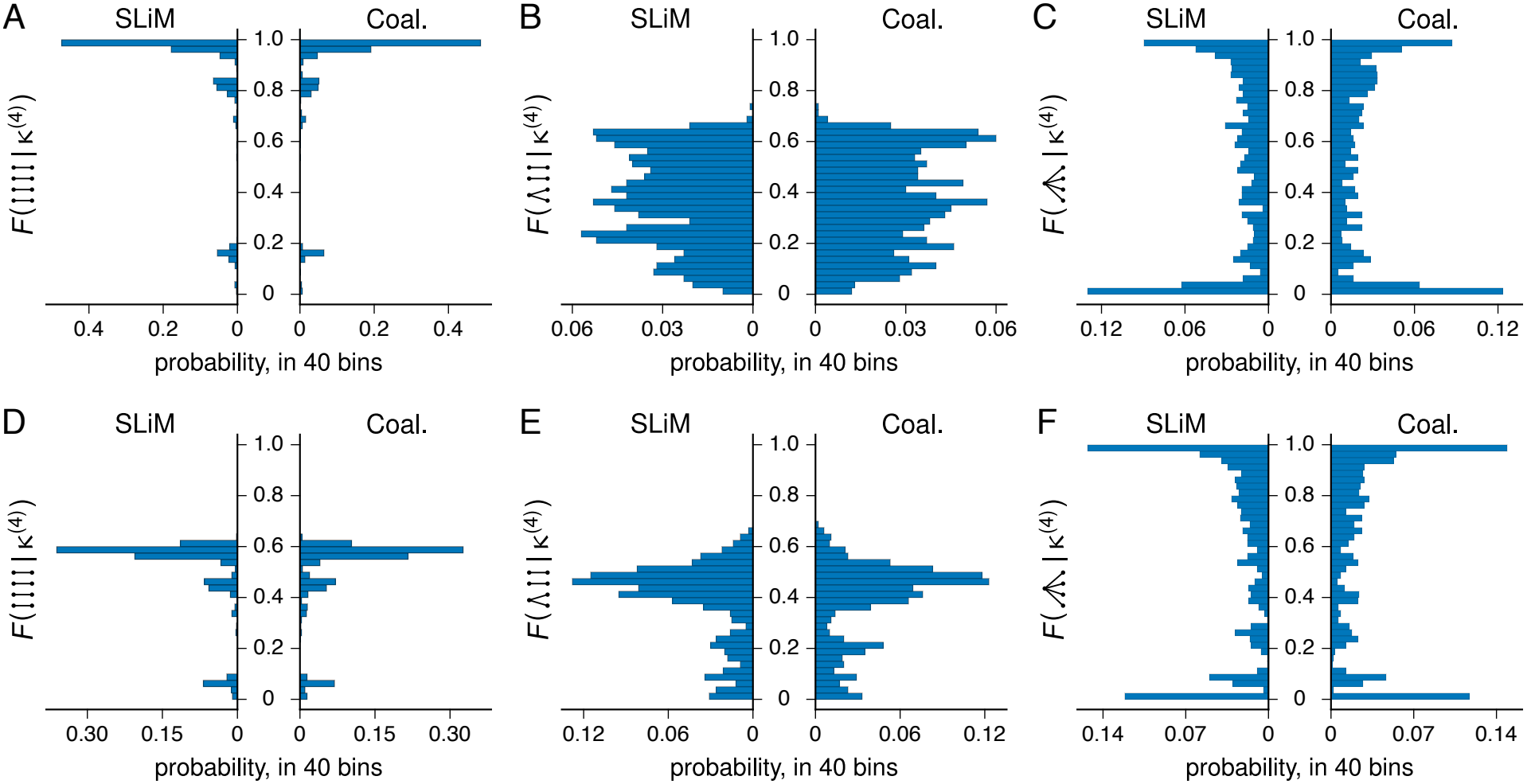
Comparison of histograms of IBD probabilities conditional on the recent ancestry of an individual using the SLiM model and the coalescent model, for the same six cases of *s, α* and IBD patterns in Figure 5. For *s* = 0.1 and *s* = 0.5 in panels A, B, D and E, *r* = 4, but for *s* = 0.9 in panels C and F, *r* = 3 in order to facilitate computation in SLiM. Under both models, IBD probabilities were computed as fractions among those at 1000 unlinked loci on each of 1000 simulated ancestral trees. The resulting estimates were placed into one of 40 equal-width bins spanning the unit interval (vertical axes) to obtain the proportion of outcomes in each bin (horizontal axes). Histograms for all five IBD patterns in each of the six cases of *s* and *α* are shown in Supplementary Material Figure S9.

**Figure 7:**
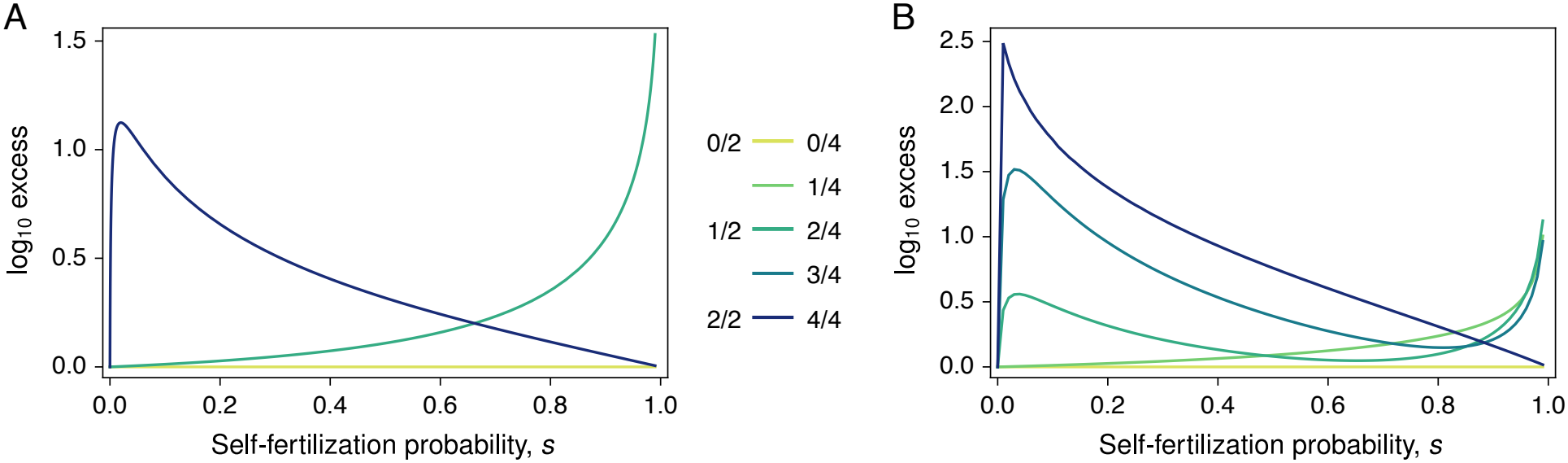
Comparison of diploid (panel A) and autotetraploid (panel B) patterns of identity disequilibrium when the alternative alleles at the two loci have the same low population frequency, *p*_*a*_ = *p*_*b*_ = 0.01, for the three or five possible genotypes with the same dosage of the alternative allele at both loci. The curves in panel A are identical to those for genotypes *AABB, AaBb*, and *aabb* in Figure S11. The curves in panel B are, similarly, identical to those in the panels along the diagonal in Figure S13, for the case in which there is no double reduction at either locus, *α*_A_ = *α*_B_ = 0.

### Pedigree-mediated effects on genetic variation

The techniques used to generate the distributions of IBD probabilities in Figure 5 and Figures S3 through S8 under the conditional coalescent model can be extended to make predictions about patterns of genetic variation. Implicitly, there is a single population pedigree. We specify a sample of size *n* individuals and a cutoff value *r* for ancestral trees. Each sampled individual has a recent ancestry drawn from the distribution of *κ*^(*r*)^. These have the same branching structure (Figure 3) but their branch lengths are drawn independently from (40). All effects of the population pedigree on genetic variation in the sample are captured by this set of ancestral trees.

Predictions about genetic variation also depend on *α*, which is a property of a locus. Genetic transmission within the recent ancestry of an individual determines the five IBD probabilities. The IBD patterns at unlinked loci in an individual are modeled as independent draws from that individual’s 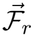. We may recall Figure 4, which illustrates how these five probabilities depend on *α* at a locus for two different individuals sampled from a population in which *s* = 0.5.

Finally, predictions about genetic variation in a sample depend on the allele frequencies at each locus in the total population, established by genetic transmission over the long term. In the conditional coalescent model, once the IBD patterns at a locus have been established, the remaining ancestral lineages are in a dispersed state. The time scale switches from generations to *N*_*e*_ ∝ *N* generations as in (15). In the limit *N* → ∞ with time in units of *N*_*e*_ generations, the long-term genetic ancestry of the sample is given by the standard neutral coalescent process.

For example, if the IBD patterns at a locus in a sample of *n* = 2 individuals are 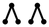 and 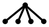, corresponding to dispersed states [○][○] and [◊] in Table 1, then the standard neutral coalescent process of the deeper ancestry at that locus begins with three genetic lineages. These genetic lineages have 2, 2 and 4 descendants, each group being IBD, meaning that they inherit the allelic states of their respective ancestral lineages. At an unlinked locus in the same *n* = 2 sampled individuals, there might for example be no IBD due to recent ancestry (both 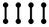, or [•][•][•][•]) in which case the entire genetic ancestry at that locus is a single gene genealogy drawn from the standard neutral coalescent process among 4*n* = 8 lineages.

#### Patterns of identity disequilibrium

The first measure of genetic variation we consider is the non-independence of genotypes at two unlinked loci called ‘identity disequilibrium’ (Weir and Cockerham, 1973), which Haldane (1949) discovered and noted is due to variation in inbreeding among individuals. This phenomenon has been extensively studied in diploid populations, especially those with partial selfing, by Bennett and Binet (1956), Kimura (1958), Narain (1966), Cockerham and Weir (1968, 1973, 1977, 1983, 1984), Weir and Cockerham (1969, 1973) and others. See Supplementary Material Section 3.1 for a restatement of these classic diploid results, using indicator random variables.

In the diploid case, a single coefficient is enough to characterize identity disequilibrium (Weir and Cockerham, 1973, p. 260). Hardy (2016) appears to be the first and only to have studied identity disequilibrium in polyploids, using two-locus identity coefficients in pairwise sequence comparisons as in Vitalis and Couvet (2001). Specifically, Hardy (2016) quantified identity disequilibrium for pairs of haplotypes, either from the same gamete or sampled uniformly at random without replacement within an individual. But, polyploids admit more IBD patterns than diploids, and the effects of identity disequilibrium are correspondingly richer. Here, we illustrate one key intuitive aspect. Supplementary Material Section 3.2 contains additional derivations and illustrations.

The fundamental notion of identity disequilibrium is that when IBD probabilities vary among individuals, knowing a particular individual’s genotype at one locus gives information about that individual’s genotype at another locus. This is true even if the loci are unlinked. Haldane (1949) applied this idea to a pairs of rare recessive traits in humans. With the generally low levels of inbreeding in humans, knowing that an individual has one rare recessive trait increases their chance of having a second rare recessive trait. The association is a statistical consequence of population structure, not indicating any sort of biological interaction between the traits. Rare recessive traits are simply more frequent among individuals with higher levels of inbreeding.

Consider a pair of loci, A and B, each with two possible alleles (*A,a* and *B,b*) and genotypes denoted *X*_A_ and *X*_B_. We quantify the effects of identity disequilibrium using the ratio

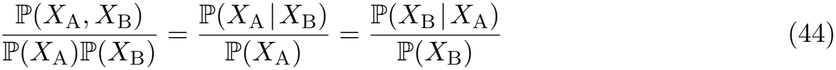

also given as (S84). Symmetrically for each locus, (44) measures the effect of knowing the genotype at the other locus, by comparing the conditional probability to the marginal probability. Weir and Cockerham (1973) defined the coefficient of identity disequilibrium based on the measure

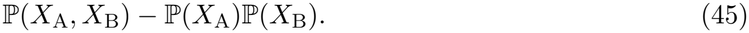

The quantities ℙ(*X*_A_, *X*_B_), ℙ(*X*_A_) and ℙ(*X*_B_) in (44) and (45) are expected genotype frequencies for an individual. They are marginal to the population pedigree, which in our coalescent model means they are averages over the recent ancestry of the individual. In fact, ℙ(*X*_A_) can be obtained directly from (35) through (39), as can ℙ(*X*_B_) by substitution of *B* for *A* and *b* for *a*. Equations (S70), (S71) and (S72) give the corresponding well known results for the diploid case.

In the autotetraploid case, expected genotype frequencies at a pair of unlinked loci, ℙ(*X*_A_, *X*_B_), can be obtained by a straightforward extension of the simulation methods used to produce the IBD-pattern probabilities in Figure 4, or the estimated PDFs of those probabilities in Figure 5. We do this by assuming fixed frequencies of the alternative alleles at the two loci in the total population, *p*_*a*_ and *p*_*b*_, and making use of the conditional independence of genotypes at unlinked loci given the recent ancestry of an individual: ℙ(*X*_A_, *X*_B_ | *κ*) = ℙ(*X*_A_ | *κ*) ℙ(*X*_B_ | *κ*). There are 25 possible pairs of genotypes at the two loci. Their marginal probabilities ℙ(*X*_A_, *X*_B_) can be estimated by simulating a large number of ancestral trees of individuals, computing 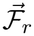 for each, using the conditional IBD probabilities in 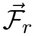 in place of the marginal ones in (35) through (39) to compute the conditional expected single-locus genotype frequencies for each individual, taking products of these for all 25 two-locus genotypes, and finally averaging across individuals.

In diploids, (44) is greater than one, and (45) greater than zero, for all double homozygotes and for the double heterozygote *AaBb* (Haldane, 1949; Bennett and Binet, 1956; Narain, 1966). The same is true in autotetraploids for all double homozygotes and for the three possible double heterozygotes with the same counts or dosages of alleles at both loci, *AAAaBBBb, AAaaBBbb, AaaaBbbb*; see Supplementary Material Section 3.2. With this in mind, we call (44) the “excess” even though it may be less than one for other pairs of genotypes. When (44) is equal to one, or (45) equal to zero, genotypes at unlinked loci are independent and there is no identity disequilibrium.

Figure 7 shows the log_10_ of the excess (44) in diploids compared to autotratraploids, as a function of the selfing probability *s*, for pairs of genotypes with the same dosages of a rare alternative allele at both loci. Diploids have three such genotypes (*AABB, AaBb, aabb*) whereas autotetraploids admit five (*AAAABBBB, AAAaBBBb, AAaaBBbb, AaaaBbbb, aaaabbbb*). For simplicity, it is assumed that the alternative alleles *a* and *b* are both in 1% frequency in the population. Because double reduction does not occur in diploids, it is also assumed that there is no double reduction at either locus (*α*_A_ = *α*_B_ = 0) for the autotetraploids in Figure 7B. For the sake of comparison, genotypes are matched in Figure 7 between the two ploidy levels according to the fractional dosage of the alternative alleles, *a* and *b*, with corresponding colors as denoted in the figure legend.

In diploids when *s* is small, the observation of a single rare alternative allele (fractional dosage 1/2) leads to a small increase in the chance of seeing the same genotypic pattern at the other locus. But it greatly increases the chance when *s* is large. In other words, diploid heterozygosity is a weak indicator that an individual is less inbred than a typical individual when most individuals have low levels of inbreeding (*s* ≈ 0) but it is a strong indicator of this when most individuals have high levels of inbreeding (*s* ≈ 1). The effect of *s* is reversed for homozygotes of a rare alternative allele (fractional dosage 2/2) because these are an indication that the individual is more inbred than a typical individual. But in this case there is a maximum excess for some small value of *s*. When *s* = 0, all individuals have the same level of inbreeding and by definition there is no identity disequilibrium. Note, there will be some variation in inbreeding among individuals in a large finite population even if *s* = 0 (Weir et al., 1980), whereas Figure 7A is based on the classic infinite-population-size analytical results (S70), (S71) and (S72). For homozygotes of the common allele (fractional dosage 0/2), the excess (44) is quite small for all *s*, with a maximum for intermediate *s* which is visible in the top left panel of Figure S11.

The results for autotetraploids in Figure 7B show a greater range of possibilities, with differing grades of heterozygosity (fractional dosages 1/4, 2/4 and 3/4). The three qualitative patterns displayed for diploids are still visible: the one for fractional dosage 0/4 being like the one for 0/2; the one for fractional dosage 1/4 being like the one for 1/2; and the one for fractional dosage 4/4 being like the one for 2/2. In addition, heterozygotes with two or three copies of the rare alternative allele (fractional dosages 2/4 and 3/4) display a new, mixed qualitative pattern. We emphasize that these results are for *p*_*a*_ = *p*_*b*_ = 0.01. In this case, two or three copies of the rare alternative allele at a locus is a strong signal that the individual is more inbred than a typical individual when *s* is small but a strong signal that the individual is less inbred than a typical individual when *s* is large. In the latter case, even though the common allele has frequency 0.99, observing any heterozygosity is impossible if all four alleles at a locus are IBD in the recent ancestry of the individual, cf. the probabilities the five IBD patterns for large *s* in Figure 2A.

#### The site-frequency spectrum

The second measure of genetic variation we consider is the summary of polymorphic allele frequencies known as the SFS (Tajima, 1989; Braverman et al., 1995; Fu, 1995). When the ancestral state at each site is known, which we assume here for the sake of illustration, the SFS records the proportion of polymorphic sites where the derived mutant allele is observed in each possible count in the sample. In a sample of *n* autotetraploid individuals, these range from 1 up to 4*n* − 1. When the per-site mutation rate is small, corresponding to the infinite-sites model (Kimura, 1969, 1971; Ewens, 1974), the expected proportions can be computed using the branch lengths of gene genealogies (Griffiths and Tavaré, 1998; Nielsen, 2000). Alternatively, these can be computed using forward-time diffusion models (Ewens, 2004), as implemented for example for diploids in the ∂*a*∂*i* software package (Gutenkunst et al., 2009).

For diploids, Blischak et al. (2020) extended the ∂*a*∂*i* framework to include inbreeding, specifically with IBD states of diploid individuals being determined by a single expected inbreeding coefficient. Blischak et al. (2020, Fig. 1) found jagged SFS, in which mutants in counts 2, 4, 6, etc., are overrepresented due to IBD within diploid individuals. Those results are implicitly marginal to the pedigree. Fan et al. (2025, Fig. 6) showed how these jagged SFS can differ among pedigrees of highly selfing diploids. For autotetraploids conditional on the pedigree, we found jagged SFS with additional, stronger peaks at 4, 8, 12, etc., especially when *s* is large. These also vary among pedigrees, or recent ancestries, as shown in Figure 1C. Previous theoretical results for autotetraploids have implicitly averaged over the pedigree (Blischak et al., 2023; Ferretti et al., 2018).

Whereas in the previous subsection, we assumed fixed frequencies of alleles in the population, here we model the deeper ancestry of IBD lineages as a standard neutral coalescent process. In our conditional coalescent model, the only parts of the pedigree that have an observable effect on genetic variation are the recent ancestries of the sampled individuals, which determine their IBD-pattern probabilities. We do not model the mutation process, as this is not necessary to predict the SFS (Griffiths and Tavaré, 1998; Nielsen, 2000).

Figure 8 shows SFS for five pedigrees (colors) simulated under the model with *s* ∈ {0.1, 0.5, 0.9} and either *α* = 0 or *α* = 1/6, together with the marginal expectation (black). To represent each pedigree, we simulated ancestral trees of the sampled individuals using the values of *s* indicated, with sample size *n* = 5 in Figures 8A, 8B, 8C, and 8D, and *n* = 100 in Figures 8E and 8F. Conditional on these we computed the vector of IBD probabilities, 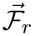, for each individual. Using these, we simulated gene genealogies for 10^6^ unlinked loci as outlined below, recording the total lengths of branches with *i* ∈ {1, 2, …, 4*n* − 1} descendants in the sample, as well as the total length of the gene genealogy, i.e. the sum of all branch lengths. The mean length of branches with *i* descendants divided by the mean total length is the expected SFS.

**Figure 8:**
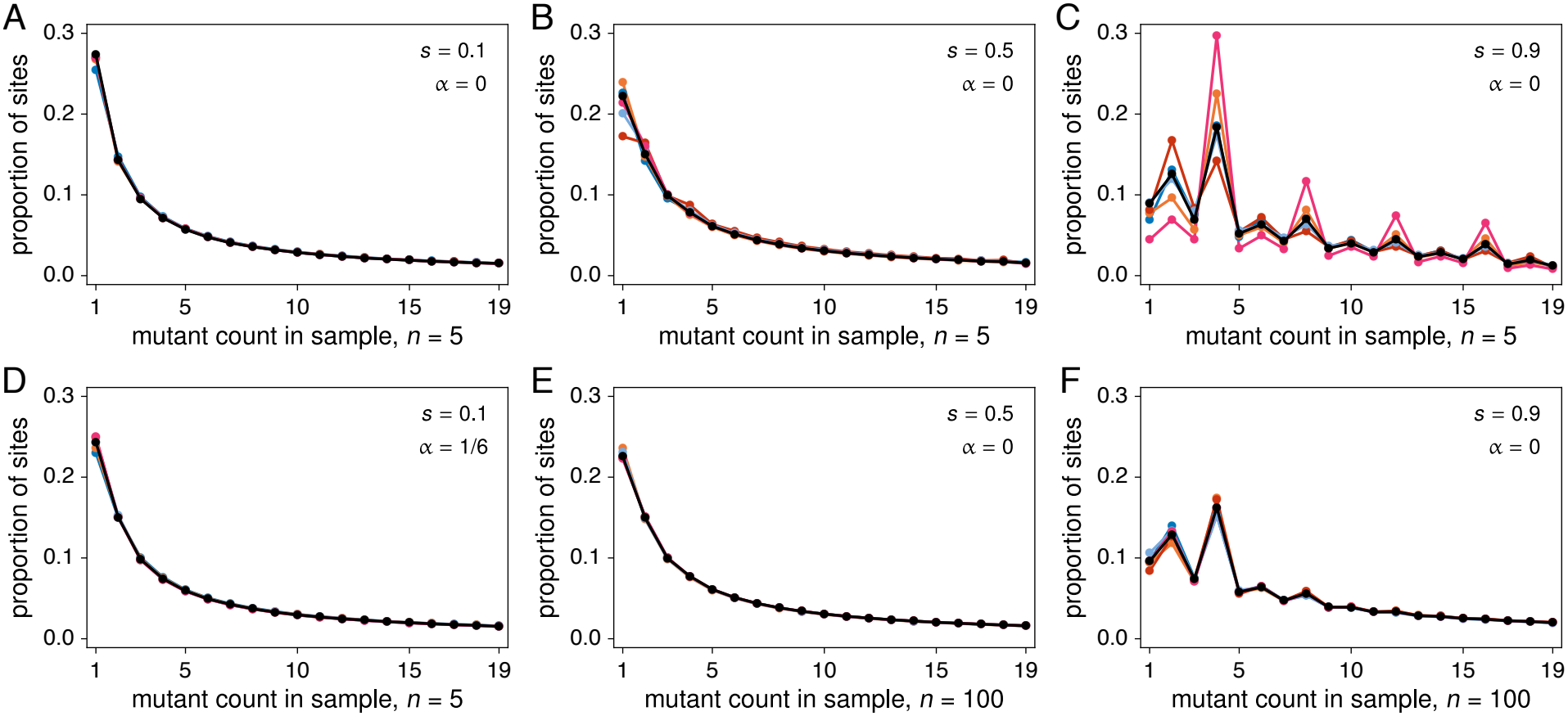
SFS for each of five pedigrees (colors) compared to their marginal expectations (black), for different sample sizes and values of *s* and *α*. For each panel, ancestries of *n* individuals were generated up to cutoff level *r* = 4 five times, representing five pedigrees, then the gene genealogies of 10^6^ unlinked loci were simulated for each set of ancestral trees to compute the SFS. The marginal SFS for each panel assumes that every individual had the marginal probabilities of IBD given by (20) through (24). Top-row panels (A,B,C) are for *s* ∈ {0.1, 0.5, 0.9}, always with *α* = 0. Bottom-row panels have: *α* = 1/6 in D for comparison with A, and *n* = 100 in E and F for comparison with B and C, respectively. To facilitate comparison, the proportions of sites in E and F are normalized just by the totals for mutant counts 1 through 19.

We simulated the conditional gene genealogy at a locus by first randomly sampling the IBD state of that locus in each individual given their vector 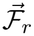. Depending on the outcomes of this, there might be anywhere from *n* to 4*n* dispersed ancestral genetic lineages of the sample at the locus, and each dispersed lineage might have anywhere from 1 to 4 descendants, IBD in the sample. We used the standard neutral coalescent model to simulate the gene-genealogical tree of the dispersed ancestral lineages, adding branch lengths to SFS bins depending on their total number of descendants in the sample. Lastly, we normalized the SFS to sum to one.

Figures 8A, 8B and 8C show that for *n* = 5 individuals the SFS depends strongly on the recent ancestries of the individuals in the sample when the selfing rate *s* is large. Here, using marginal predictions would lead to errors in inference. As seen in Figure 1 for the SLiM model, with *s* as large as 0.9 it is not just mutants in counts 4, 8, 12, etc., that are overrepresented. Instead, and as Figure 4 also suggests, there is substantial opportunity for pairs of IBD alleles to be observed. Figures 8A and 8D show that when *s* is small, the recent ancestries of individuals have little effect, regardless of *α*. Figures 8E and 8F, which display the same mutant counts in Figures 8B and 8C but for a sample of *n* = 100 individuals, show that the magnitude of the pedigree effect decreases as the sample size increases. The reason for this is that larger samples come closer to representing the distribution of outcomes of IBD due to recent ancestry among individuals. Ferretti et al. (2018) made this same observation with respect to sampling variation around expected marginal genotype or dosage frequencies in small samples.

## Discussion

In this work, we introduced and explored two models for autotetraploids with tetrasomic inheritance, double reduction and partial-selfing: an extension of the backward-in-time coalescent model of Arnold et al. (2012) to condition on the population pedigree and an extension of the forward-in-time SLiM model of Booker and Schrider (2025) to include quadrivalents and double reduction. We investigated the impacts of the selfing, double-reduction and the pedigree on patterns of IBD, identity disequlibrium and the SFS.

We based our conditional coalescent model on the results for diploids with partial selfing in Newman et al. (2025). This motivated an approximation to handle the complexities of autotetraploidy and tetrasomic inheritance, in which recent individual ancestries are modeled only up to a specified cutoff level, as depicted in Figure 3. We included double reduction using the model of Fisher and Mather (1943), which specifies a probability *α* but does not model crossover or recombination explicitly. Our conditional coalescent model is thus a single-locus model. For a given sample of individuals, it can be used to describe the hypothetical distribution of outcomes at a given locus or to predict what might be observed in a collection of unlinked loci.

Our SLiM model includes recombination and can generate multilocus data. For comparison with our coalescent model and because the recombination machinery in SLiM is diploid, we tailored our SLiM model to data from loci all with the same *α*, and either unlinked or with effectively independent gene genealogies in deep-time coalescent process. We used SLiM in this way to assess our extension of the diploid partial-selfing model in Newman et al. (2025) to autotetraploids (Figure 1) and to test whether patterns of IBD predicted by our coalescent model are realized in finite populations (Figures 4 and 5). For other recent SLiM-based autotetraploid models, see Vlček et al. (2025), Muñoz Mora et al. (2025) and Booker and Schrider (2026).

Based on these two modeling approaches, we explored the impact of selfing and double reduction; the results were highly congruent. Due to the theoretical maximum of *α* = 1/6 (Mather, 1935), the impact of double reduction is subtler than the impact of selfing. As both *α* and the selfing probability *s* increase, time to most recent common ancestor is expected to decrease (Figure 1A). We identified differing impacts of partial selfing and double reduction on patterns of IBD. As selfing increases, the probability that all four alleles coalesce in the recent ancestry of an individual (IBD pattern 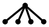) increases, regardless of the probability of double reduction. As double reduction increases, both the probability that exactly two alleles coalesce 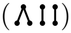 and the probability that two sets of two alleles coalesce 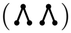 increase. As both decrease to zero, the probability that all four alleles remain distinct 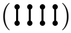 increases to one. Lastly, the impact of selfing and double reduction differs for single and multi-locus genotypes of individuals (Figures 4, 5, 6, S13).

Results described here have many applications for analysis and interpretation of genetic data from naturally occurring population of autotetraploids, as discussed for diploids in Newman et al. (2025). When population allele frequencies are known for a large number of loci, equations (35) through (39) can be applied to sampled individuals by replacing the five marginal IBD probabilities with the corresponding conditional probabilities. Similarly, pairs of loci among sampled individual can be used to measure identity disequilibrium, and subequently estimate rates of selfing, as seen for diploids (Enjalbert and David, 2000; David et al., 2007; Redelings et al., 2015).

To identify demographic processes that may have shaped observed genetic variation for autotetraploid populations, studies have already began to use softwares such as ∂*a*∂*i* (Gutenkunst et al., 2009) and *fastsimcoal*2 (Excoffier et al., 2013, 2021) by fitting model predictions to an observed SFS (Hollister et al., 2012; Konečná et al., 2021; Pelosi et al., 2025; Scott et al., 2025; Ding et al., 2026). When *s* and *α* are small, we expect demographic inferences based on the Kingman coalescent model in Arnold et al. (2012) to be robust. Otherwise, inferences of demographic history should condition on the pedigree, for example to extend the diploid inference method of Redelings et al. (2015) to tetraploids. Their approach conditions on the number of generations since the last outcrossing event to estimate rates of selfing, effective population size and other demographic parameters of interest. An extension to autotetraploids would need to condsider a set of short-time parameters representing the ancestries of individuals, *i*.*e. κ*^(*r*)^, for each individual ancestral tree. Choosing a larger cutoff value, *r*, will increase the computational burden; however, it can be expected that data will provide only weak information about the upper branches of the individual ancestral trees. It is an empirical question what values of *r* will be most practical.

Our results suggest that without selfing, there is no need to model recent ancestries. The SFS will be determined just by the deep-time demography. See for example, the results for *Arabidopsis lyrata* in Scott et al. (2025) and *A. arenosa* in Hollister et al. (2012), as well as for simulated autotetraploids in Blischak et al. (2023). With selfing, the SFS may be distinctly jagged, as shown in Figures 1C and 8. This has been observed in diploids both empirically (Schoen and Toczydlowski, 2026, Fig. S3) and in simulations (Blischak et al., 2020, Fig. 1); both of which are based on marginal not individual IBD probabilities. In developing extensions for tetraploids conditional on the pedigree, it may be necessary to move beyond the SFS to consider individual dosage patterns as in Ferretti et al. (2018) or, for diploids, as in McKenzie et al. (2026).

## Data availability statement

All code can be found at https://github.com/mgaynor1/AutoCoal. Simulations generated in SLiM are avaliable at doi:10.5281/zenodo.25334462.

## Acknowledgements

This collaboration began thanks to a meeting hosted by the Society for Modeling and Theory in Population Biology at the National Institute for Theory and Mathematics in Biology. Claude Opus 5.5 in NaviGator AI (University of Florida) was used to assist translating from C to C++, and Claude Opus 5.5 was used to generate some python functions for analyzing the trees files generated by SLiM; all resulting code was manually checked, refined, and/or rewritten by the authors, and is available on GitHub.

## Supplementary Material

This file contains the additional descriptions and analyses referred to in the article “Patterns of coalescence and genetic variation in autotetraploid species conditional on the population pedigree” (Michelle L. Gaynor, Justin L. Conover & John Wakeley, 2026). Table S1 is a guide to key variables.

**Table S1:**
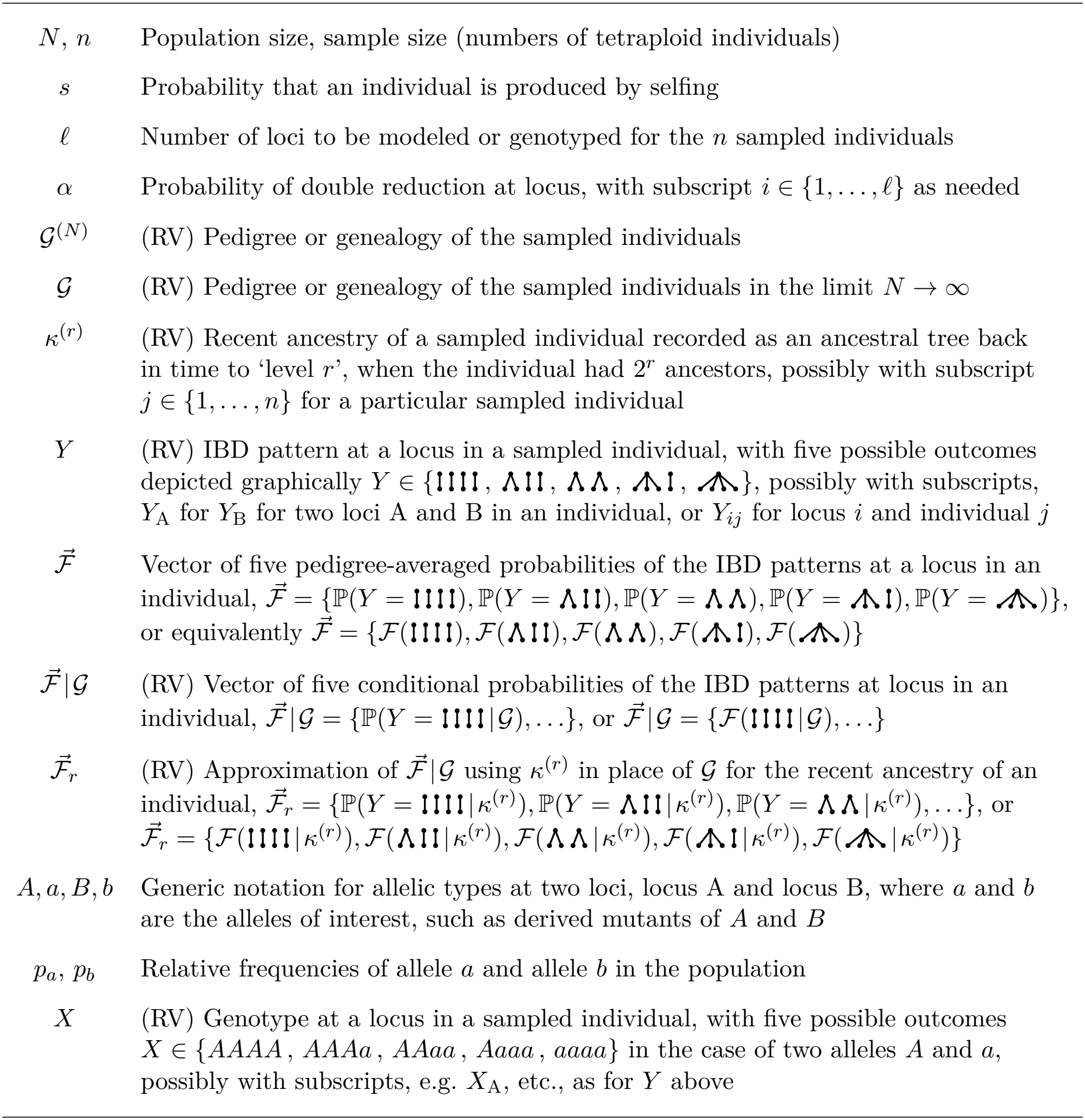
Reference guide to basic notation used in this work. ‘Recent’ means measurable in generations, as opposed to coalescent time scale of *N* generations, in the limit *N* → ∞. ‘RV’ denotes that something is a random variable. We leave a number of dependencies among variables implicit: *G*^(*N*)^ and *G* depend on *s*; *κ*^(*r*)^ is part of *G*; 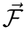 depends only on *s* and *α*; 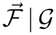 and 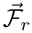 also depend on *s* and *α*. In classic theory, *p*_*a*_, *p*_*b*_ are fixed quantities, but in general they may be considered random variables.

|  |  |
|---|---|
| *N*, *n* | Population size, sample size (numbers of tetraploid individuals) |
| *s* | Probability that an individual is produced by selfing |
| ℓ | Number of loci to be modeled or genotyped for the *n* sampled individuals |
| *α* | Probability of double reduction at locus, with subscript *i* ∈ {1, . . . , ℓ} as needed |
| 𝒢<sup>(*N*)</sup> | (RV) Pedigree or genealogy of the sampled individuals |
| 𝒢 | (RV) Pedigree or genealogy of the sampled individuals in the limit *N* → ∞ |
| *κ*<sup>(*r*)</sup> | (RV) Recent ancestry of a sampled individual recorded as an ancestral tree back in time to ‘level *r*’, when the individual had 2<sup>*r*</sup> ancestors, possibly with subscript *j* ∈ {1, . . . , *n*} for a particular sampled individual |
| *Y* | (RV) IBD pattern at a locus in a sampled individual, with five possible outcomes depicted graphically *Y* ∈ {IIII, ∧II, ∧∧, ⩚I, ⩓}, possibly with subscripts, *Y*<sub>A</sub> for *Y*<sub>B</sub> for two loci A and B in an individual, or *Y*<sub>*ij*</sub> for locus *i* and individual *j* |
| ℱ⃗ | Vector of five pedigree-averaged probabilities of the IBD patterns at a locus in an individual, ℱ⃗ = {ℙ(*Y* = IIII), ℙ(*Y* = ∧II), ℙ(*Y* = ∧∧), ℙ(*Y* = ⩚I), ℙ(*Y* = ⩓)}, or equivalently ℱ⃗ = {ℱ(IIII), ℱ(∧II), ℱ(∧∧), ℱ(⩚I), ℱ(⩓)} |
| ℱ⃗\|𝒢 | (RV) Vector of five conditional probabilities of the IBD patterns at locus in an individual, ℱ⃗\|𝒢 = {ℙ(*Y* = IIII\|𝒢), . . .}, or ℱ⃗\|𝒢 = {ℱ(IIII\|𝒢), . . .} |
| ℱ⃗<sub>*r*</sub> | (RV) Approximation of ℱ⃗\|𝒢 using *κ*<sup>(*r*)</sup> in place of 𝒢 for the recent ancestry of an individual, ℱ⃗<sub>*r*</sub> = {ℙ(*Y* = IIII\|*κ*<sup>(*r*)</sup>), ℙ(*Y* = ∧II\|*κ*<sup>(*r*)</sup>), ℙ(*Y* = ∧∧\|*κ*<sup>(*r*)</sup>), . . .}, or ℱ⃗<sub>*r*</sub> = {ℱ(IIII\|*κ*<sup>(*r*)</sup>), ℱ(∧II\|*κ*<sup>(*r*)</sup>), ℱ(∧∧\|*κ*<sup>(*r*)</sup>), ℱ(⩚I\|*κ*<sup>(*r*)</sup>), ℱ(⩓\|*κ*<sup>(*r*)</sup>)} |
| *A*, *a*, *B*, *b* | Generic notation for allelic types at two loci, locus A and locus B, where *a* and *b* are the alleles of interest, such as derived mutants of *A* and *B* |
| *p*<sub>*a*</sub>, *p*<sub>*b*</sub> | Relative frequencies of allele *a* and allele *b* in the population |
| *X* | (RV) Genotype at a locus in a sampled individual, with five possible outcomes *X* ∈ {*AAAA*, *AAAa*, *AAaa*, *Aaaa*, *aaaa*} in the case of two alleles *A* and *a*, possibly with subscripts, e.g. *X*<sub>A</sub>, etc., as for *Y* above |

### 1 Markov model of individual IBD marginal to the pedigree

The 21×21 transition probability matrix **A** describing the recent ancestry of four genetic lineages in Patterns of identity by descent for tetraploid individuals has the following non-zero entries:

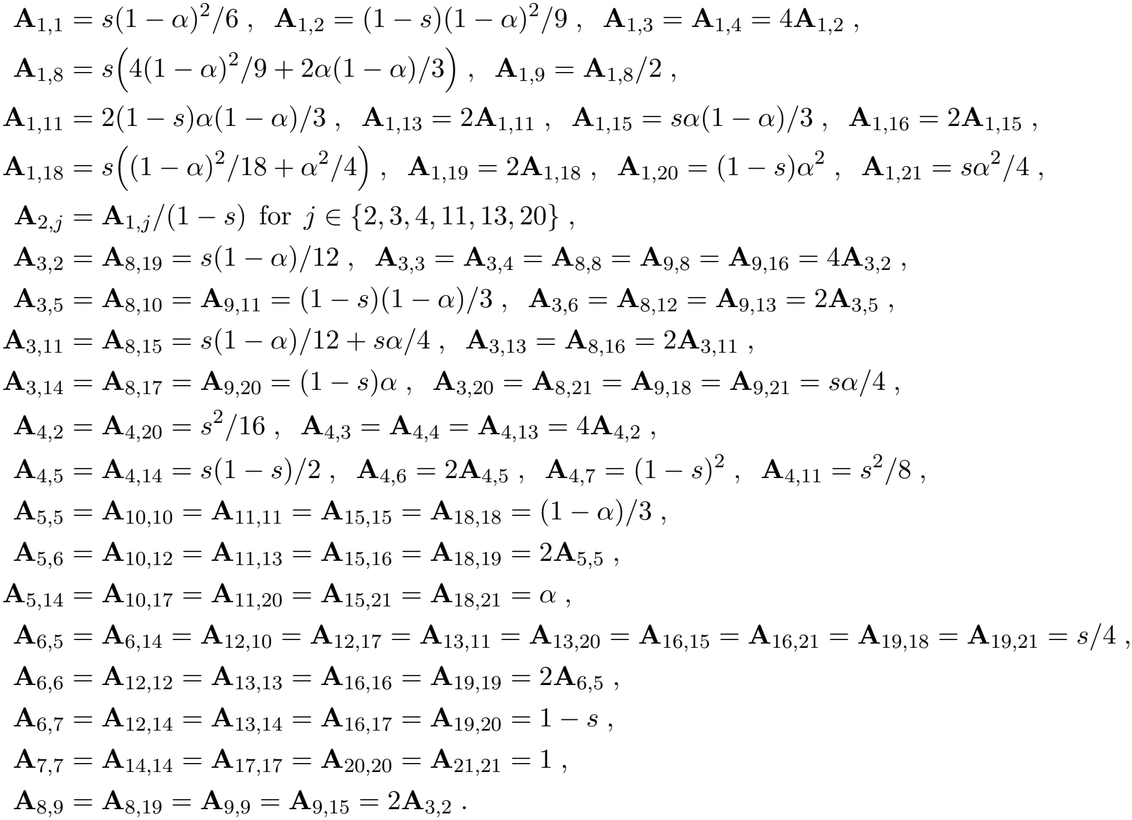

We obtained the limit matrix **P** = lim_*k*→∞_ **A**^*k*^ using first-step analysis, that is by solving

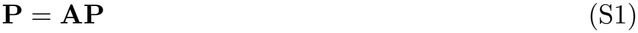

rather than finding **A**^*k*^ explicitly then taking the limit. The main aim of this was to derive the expressions for the five absorption probabilities in the first row of **P**, shown in (20) through (24), which are the probabilities of the five possible patterns of IBD for the four alleles at a locus in an autotetraploid individual. We did this in Mathematica (Wolfram Research, Inc., 2024). Details can be found in `autotetraploidIBDmarg.nb` available at https://github.com/mgaynor1/AutoCoal.

To explain the derivation, states 7, 14, 17, 20 and 21 in Table 1 are the absorbing states of **A**. They are defined as such (cf. the parallel, full two-time-scale analysis in Recap of traditional coalescent modeling for pairs of alleles) because **A** captures only the recent ancestry of the sample which ends when all remaining genetic lineages are in different individuals. We refer to these states as dispersed states, adapting the terminology of Birkner et al. (2013, 2018). This recent ancestry involves coalescence of genetic lineages within individuals via selfing or double reduction, changes in the gametic arrangements of genetic lineages within individuals, and dispersal of genetic lineages to different individuals via outcrossing. It does not involve common ancestors of individuals containing ancestral genetic lineages; these occur with probability of order 1/*N* or smaller, which makes them part of the much deeper ancestry of the sample not the recent ancestry.

Most of the non-zero entries of **P**, namely those for which the starting state has at most two genetic lineages in any individual, can be deduced from the results for pairs of genetic lineages in Recap of traditional coalescent modeling for pairs of alleles. This is the case for states 2-6, 10-13, 15, 16, 18 and 19. States 5, 6, 10-13, 15 and 16 include just one individual containing two genetic lineages. For these we have

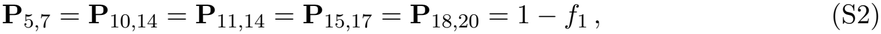

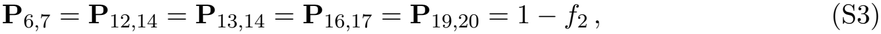

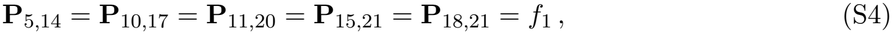

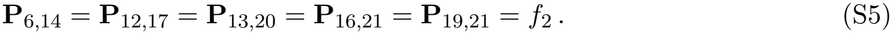

The remainder, states 2-4, include two individuals each containing two genetic lineages. For these we have products of two probabilities,

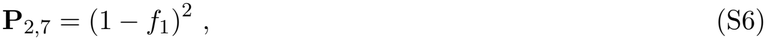

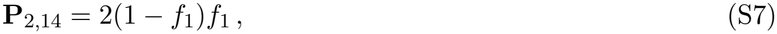

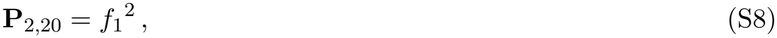

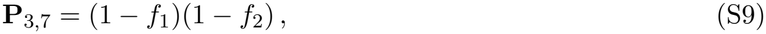

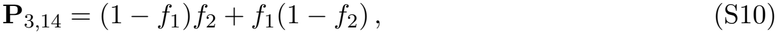

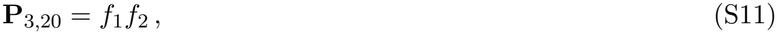

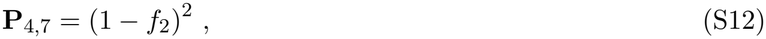

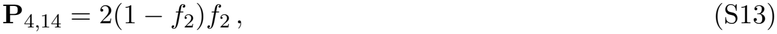

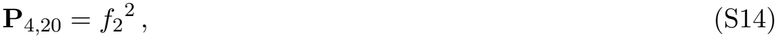

because events in the recent ancestries of the two individuals are independent. Given (S2) through (S14), four sets of equations determining the remaining thirteen absorption probabilities—five for state 1 and four each for states 8 and 9—can be obtained using (S1). The solutions for state 1 are given in (20) through (24). The absorption probabilities for states 8 and 9, which have three genetic lineages in the same individual, can be found in `autotetraploidIBDmarg.nb`.

### 2 Model to approximate individual IBD conditional on the pedigree

In this section, we describe our method for computing the probabilities of the five possible patterns of IBD for an individual given the pedigree, approximately, using an ancestral tree of the individual’s ancestry like the one shown in Figure 3. The calculations are straightforward applications of the theory of finite Markov processes, a classic reference being Kemeny and Snell (1960). As in Section 1, we used Mathematica (Wolfram Research, Inc., 2024). This is detailed in `2lineprocess.nb` and `4lineprocess.nb` available at https://github.com/mgaynor1/AutoCoal. We also present simulation results assessing convergence of the approximation as the size of the ancestral tree increases, in Figures S1 and S2.

#### 2.1 The 2-line process and its resolution

The 2-line process describes the ancestry of two alleles in an individual back to and including the first outcrossing event in the individual’s ancestry. The state space is the same as that of the marginal process in Recap of traditional coalescent modeling for pairs of alleles. Under the assumptions of Autotetraploid population model with partial selfing, the number of generations of selfing in the ancestry of an individual is a single draw from ℙ(*U* = *k*) for *k* ∈ {0, 1, 2, … }, given by (40). Its 2-line process is then a (*k* + 1)-generation transition probability matrix among the four states: [(• •)], [(•)(•)], [•][•] and [○]. States [•][•] and [○] are absorbing, and are again of interest because they represent IBD outcomes. Each of the (*k* + 1) generations offers the chance to reach the coalescent state [○], but it is only in the single eventual outcrossing event of the 2-line process that there is a chance to reach the dispersed state [•][•].

We define two single-generation transition probability matrices: 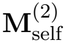 for a generation of selfing, and 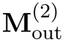 for a generation of outcrossing. These two matrices can be obtained from the fast-process matrix describing the ancestry of two alleles, **A** in (3), by setting *s* = 1 and *s* = 0, respectively. We have

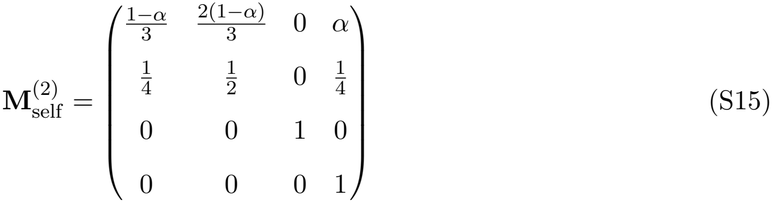

and

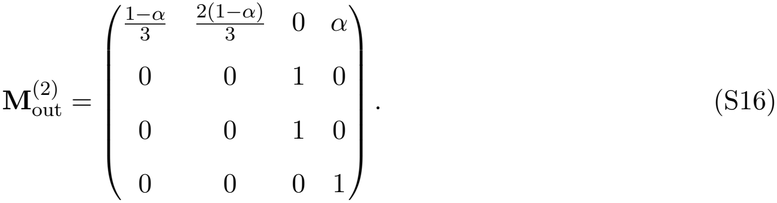

The full 2-line process is given by the product

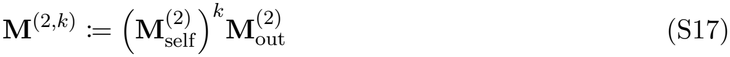

over *k* generations of selfing and one generation of outcrossing. We set 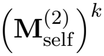 equal to the 4×4 identity matrix when *k* = 0 so that the starting state at the outcrossing event is equal to the initial state of the sample. When *k* ∈ {1, 2, 3, …},

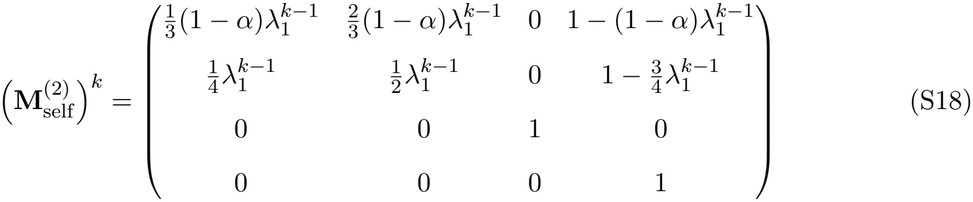

in which

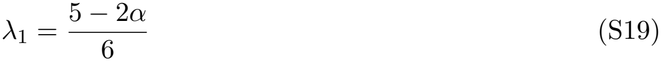

is the single non-unit eigenvalue of 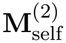. Putting (S18) into (S17) and simplifying, we have 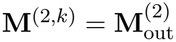 for *k* = 0, and

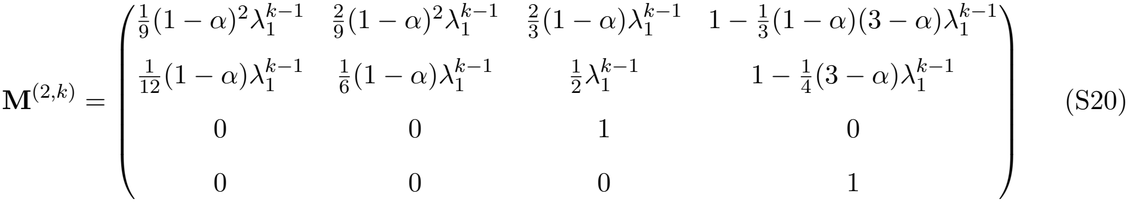

for *k* ∈ {1, 2, 3, …}. This same matrix (S20) applies to every 2-line branch in the ancestral tree in Figure 3, each of which has its own independent value of *k* from (40).

The ancestral tree in Figure 3 has two sub-trees, emanating from the initial outcrossing event in the ancestry of the sampled individual. Each sub-tree contains additional branching events corresponding to outcrossing events, back to the cutoff level. Consider what happens at one of these additional branching events. There are four possible outcomes of the 2-line process on the branch leading up to this event, namely the four states [(••)], [(•)(•)], [•][•] and [○]. If the process has reached one of its absorbing states, i.e. the dispersed state [•][•] or the coalescent state [○], no further change should occur. If the process remains in state [(• •)] or state [(•)(•)], with two distinct ancestral genetic lineages in the same individual, the process continues. In this case, it probabilistically splits, being equally likely to follow the ancestry of either parent.

Let *k, k*_1_ and *k*_2_ represent the numbers of generations of selfing for the descendant branch and the two parental branches, respectively, at a given branching event in one of these 2-line sub-trees. Accounting for the two equally likely pathways, we have

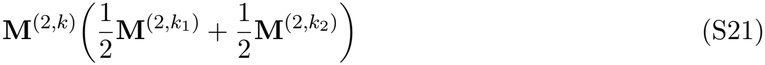

which is a transition probability matrix among the same four states but now across two levels of the ancestry. Tracing back another level for each of the two parental branches gives

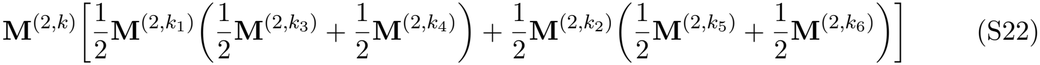

in which *k*_3_, *k*_4_, *k*_5_ and *k*_6_ represent the numbers of generations of selfing along the four grandparental branches. This process can be iterated all the way up to the cutoff level of the ancestral tree, at which point we approximate the deeper genetic ancestry using the results in Individual identity by descent marginal to the pedigree.

As proposed in Individual identity by descent conditional on the pedigree, we assume that all of the (undisplayed) branches above the cutoff level are characterized by the limiting transition probability matrix of the pedigree-averaged fast process, **P** in (5). This guarantees that each individual 2-line process at the cutoff level reaches either the dispersed state [•][•] or the coalescent state [○] in the deeper ancestry. Any starting configuration of two alleles within an individual at the base of either sub-tree emanating from the initial outcrossing event in the ancestry of the sampled individual is resolved in this way into one or the other pattern of identity by decent, or IBD, represented by the states [•][•] and [○].

This assumption also guarantees that every 2-line process at the cutoff level makes the correct marginal predictions. In other words

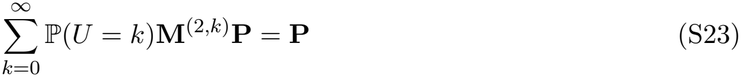

when ℙ(*U* = *k*) is given by (40). This is verified in `2lineprocess.nb`. Traveling down the tree using (S23) repeatedly gives **P** in (5) as well for the marginal properties of the two parents in the initial outcrossing event in the ancestry of the sampled individual. This is precisely what would be done by assumption if *r* = 0 was chosen as the cutoff value.

#### 2.2 The 4-line process and its resolution

The 4-line process describes the ancestry of the four alleles in a sampled individual back to and including the first outcrossing event in its ancestry. Just as in the analysis of the 2-line process, here we define two single-generation transition probability matrices called 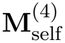 and 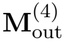 for one generation of selfing and one generation of outcrossing, respectively. These can be extracted from the fast-process matrix for the ancestry of four alleles, **A** in Individual identity by descent marginal to the pedigree which is detailed in Section 1. We obtain the entries of 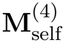 by setting *s* = 1, and the entries of 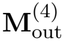 by setting *s* = 0.

However, whereas **A** models transitions among the 21 possible states in Table 1, the within-individual process conditional on selfing described by 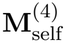 is restricted to the 8 states shown on the left in Table S2. These correspond to states 1, 8, 9, 15, 16, 18, 19, and 21 in Table 1. On the other hand, 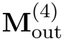 is an 8×14 matrix describing transitions from these 8 states to the 14 possible destination states shown in the middle in Table S2, where now the ancestral genetic lineages may be in either one or two individuals. These correspond to states 2, 3, 4, 10, 12, 11, 13, 15, 16, 18, 19, 17, 20 and 21 in Table 1.

Given *k* generations of selfing in the ancestry of the individual, we define

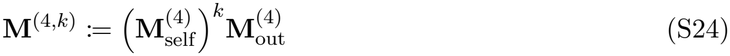

to describe transitions over all *k* + 1 generations. When *k* = 0, by definition 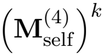 is equal to the 8×8 identity matrix, and 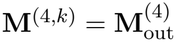. When *k* ∈ {1, 2, 3, …}, 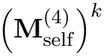 can be expressed in terms of the spectral decomposition of 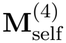, that is in terms of its three non-unit eigenvalues

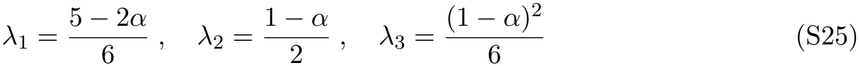

and its eigenvectors (not shown). While **M**^(4,*k*)^ is an 8×14 transition probability matrix, the five IBD probabilities are defined specifically for initial state 1 or [(• •)(• •)]. To model the 4-line process, we need only the entries in the first row of **M**^(4,*k*)^. We have

**Table S2:** Left: the 8 possible states in the ancestry of the four alleles in a single individual, back to but not including the first outcrossing event in its ancestry; these are the states of the 8×8 transition probability matrix 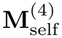. Middle: the 14 destination states following the first outcrossing event, corresponding to the columns of the 8×14 transition probability matrix 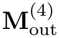. Right: The five possible patterns of IBD for the four alleles in a single individual; these are the outcomes of transformation by the matrix **R**. The 8 starting states of 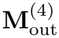 are identical to the 8 states of 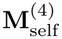 shown on the left. The 14 input states of the matrix **R** are identical to the destination states of 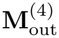. The notation here is the same as in Table 1: [] represents an individual, () represents a gamete, •, ○, △ and ◊ denote ancestral genetic lineages with one, two, three and four descendants in the sample, and () is omitted when an individual contains a single ancestral lineage.

| States of **M**<sub>self</sub><sup>(4)</sup> | Destination states of **M**<sub>out</sub><sup>(4)</sup> |  | IBD states |
|---|---|---|---|
| 1. [(● ●)(● ●)] | 1. [(● ●)][(● ●)] | 8. [(● △)] | 1. [●][●][●][●] |
| 2. [(● ○)(●)] | 2. [(● ●)][(●)(●)] | 9. [(●)(△)] | 2. [○][●][●] |
| 3. [(● ●)(○)] | 3. [(●)(●)][(●)(●)] | 10. [(○ ○)] | 3. [△][●] |
| 4. [(● △)] | 4. [(● ○)][●] | 11. [(○)(○)] | 4. [○][○] |
| 5. [(●)(△)] | 5. [(●)(○)][●] | 12. [△][●] | 5. [◇] |
| 6. [(○ ○)] | 6. [(● ●)][○] | 13. [○][○] |  |
| 7. [(○)(○)] | 7. [(●)(●)][○] | 14. [◇] |  |
| 8. [◇] |  |  |  |

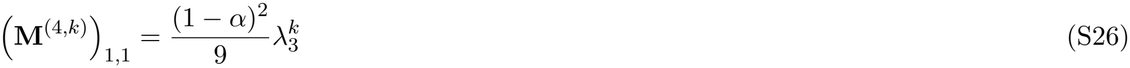

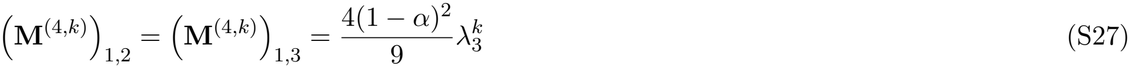

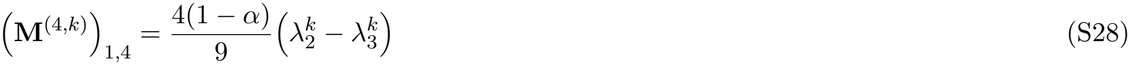

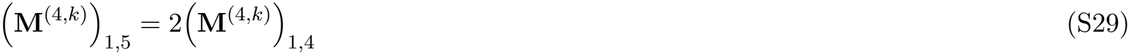

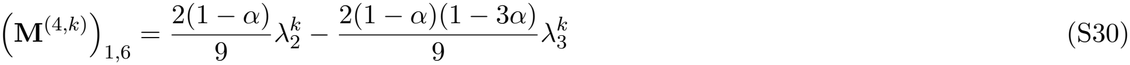

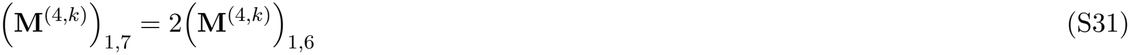

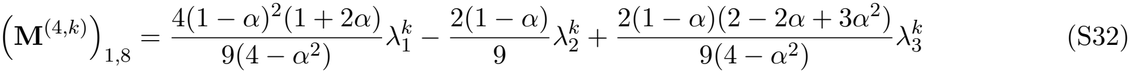

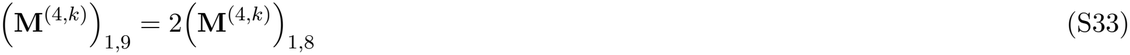

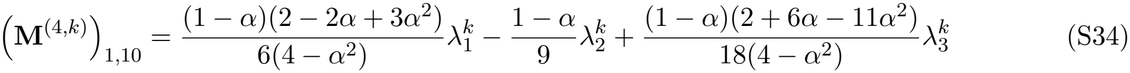

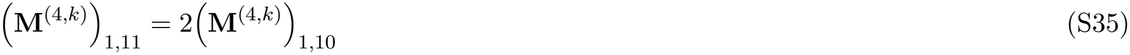

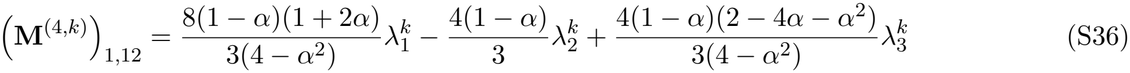

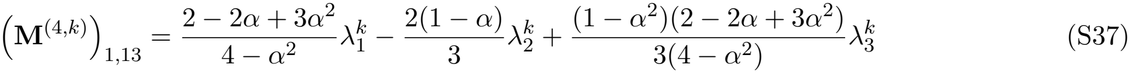

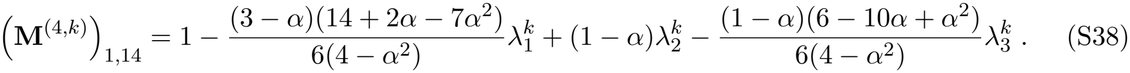

The outcrossing event that terminates the 4-line process involves two distinct parents whose individual ancestries are given by the two sub-trees above the first branching event in Figure 3. The deeper genetic ancestry of the sample is described by the 2-line processes along these two sub-trees. The calculations of Section 2.1 yield two corresponding 4×4 transition probability matrices, which we will here call **H** and **J**, leaving implicit that these depend on the numbers of generations of selfing along the branches of each sub-tree. Owing to the assumption that the remaining ancestry of any branch above the cutoff level can be approximated using the marginal transition probability matrix **P** in (5), **H** and **J** will both have the same structure as **P**. Specifically,

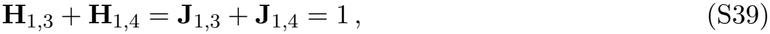

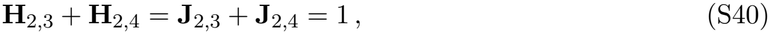

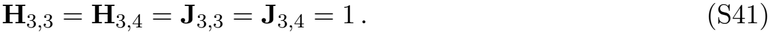

Any probability associated with initial states [(• •)] and [(•)(•)] will go either to the dispersed state [•][•] or the coalescent state [○]. In this way, **H** and **J** act to resolve the process of IBD of the sample.

Recall that the five possible patterns of IBD correspond to the five absorbing states of the fast-process matrix **A** in Individual identity by descent marginal to the pedigree. These are numbered 7, 14, 17, 20 and 21 in Table 1, given again as states 1 through 5 on the right in Table S2. They are denoted [•][•][•][•], [○][•][•], [△][•], [○][○] and [◊], and have corresponding graphical depictions 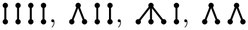 and 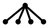, respectively. Note that only the latter three are among the possible destinations of the 4-line process. In the ordering of states in Table S2, these are 12, 13 and 14. The other two states corresponding to patterns of IBD, [•][•][•][•] and [○][•][•], states 1 and 2 on the right in Table S2, can only be reached through additional branching events in the subsequent 2-line ancestry of the sample.

As in (S21) for a 2-line branching event, in order to connect the outcomes of the 4-line process with the two 2-line processes above it in the ancestral tree, we must account for the possible pathways of the individuals and genetic lineages represented in the 14 destination states in Table S2. Individuals are randomly assigned to one or the other parent. Given these assignments, any pairs of genetic lineages still in state [(• •)] or state [(•)(•)] will go either to state [•][•] or state [○], with probabilities in the corresponding 2-line matrix, **H** or **J**. We define a 14×5 transformation matrix **R** for this resolution of the outcome of the 4-line process in the first row of **M**^(4,*k*)^ into the five possible patterns of IBD, states 1 through 5 on the right in Table S2. We have

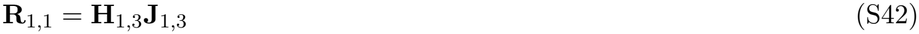

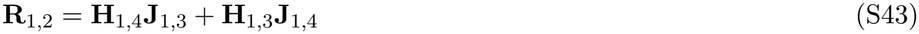

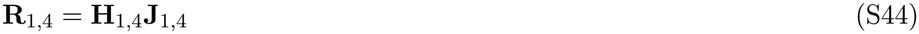

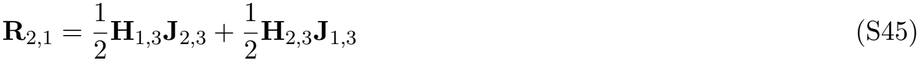

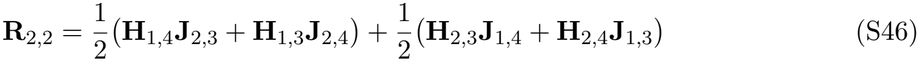

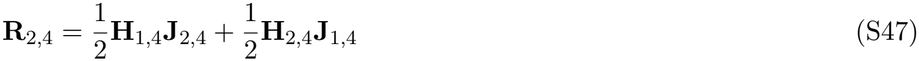

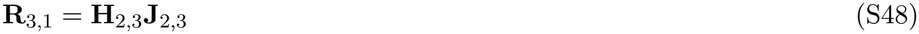

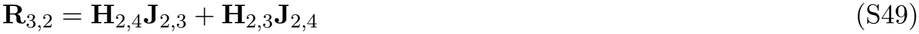

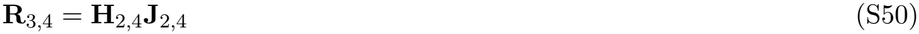

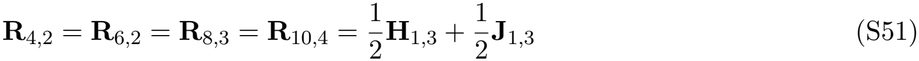

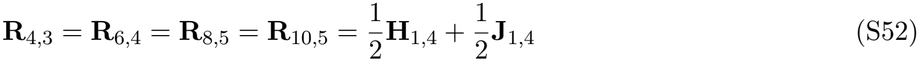

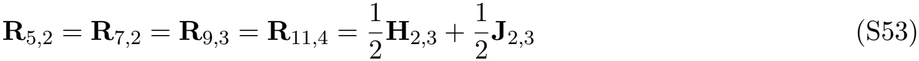

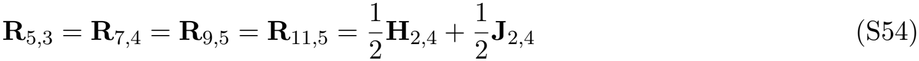

with all other entries of **R** being equal to zero. The end result of these calculations for the 4-line process and its resolution through the 2-line processes farther back in the ancestry given by the product

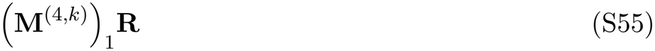

which is a vector of the probabilities of the five patterns of IBD, given the recent ancestry of the sampled individual, e.g. like the tree in Figure 3.

Finally, as in (S23), we can verify that if **H** = **J** = **P** from (5) and with ℙ(*U* = *k*) as in (40)

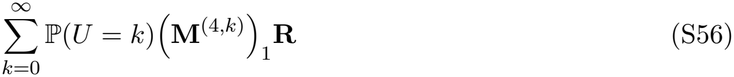

gives precisely the five entries of the vector of marginal probabilities of IBD 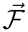 in (42), only in a slightly different order as noted in the presentation of (25) through (29). Thus, (S56) is equal to

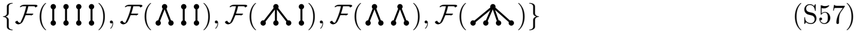

whereas with our chosen order of IBD states

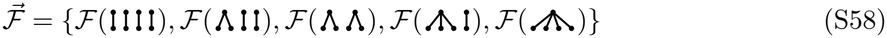

and we further note that the same is true of (S55) with respect to the conditional vector 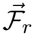 in (43) and Table S1. The details of the derivation of (S55) and the preceding results in this section can be found in `4lineprocess.nb`.

#### 2.3 Simulations and the utility of the approximation

The approximate method for computing the probabilities of the five possible IBD patterns for an individual, detailed in the previous two subsections, is straightforward to simulate. For a specified cutoff level *r*, the branching structure of the ancestral tree is symmetric. It has a single stem or trunk, 2^*r*^ tips or leaves, and *r* internal nodes or branching points between every tip and the root. The five IBD probabilities are invariant with respect to rotations of its subtrees at any of its nodes. Thus, the vector 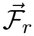 in (43) depends only on the lengths or ‘*k*-values’ for the branches of the ancestral tree, represented by *κ*^(*r*)^ in (43). A single ancestral tree is determined by the outcomes of

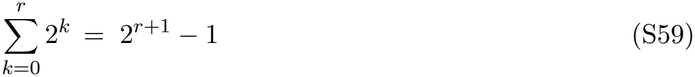

independent draws from the distribution ℙ(*U* = *k*) in (40). Given these and the double-reduction probability *α*, the five IBD probabilities are computed using (S55).

Our algorithm for this begins at level *r*, then proceeds down the tree, level by level, until it reaches the stem branch or level 0 where (S55) applies. At the top level, *r*, matrices **M**^(2,*k*)^**P** are computed for each branch. Dependent on these, matrices (S21) are computed for each branch at level *r* − 1, which are then used to compute (S21) at level *r* − 2 and so on down to the two such matrices at level 1 which summarize the entire set of 2-line processes in the ancestral tree. These two matrices are then called **H** and **J**, which go into to computation of the 14×5 matrix **R** specified by (S42) through (S54). The role of **R** in (S55) is to resolve the 14-state outcome of the 4-line, stem-branch process into the set of five absorbing (i.e. dispered) states which correspond to the five possible IBD patterns for the four alleles in an individual.

A single replicate of this algorithm yields one outcome of the random vector 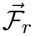 in (43). Multiple replicates can be thought of as resampling the random pedigree of a single individual or as sampling multiple individuals in the current generation of a given pedigree. The validity of this framework and these interpretations depends on the population size *N* being large enough given the chosen cutoff level *r*. Recall that in the model, *r* is fixed while *N* → ∞. Additionally, for a given vector 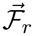, a random sample of one IBD outcome represents the IBD state of the four alleles at single locus in the genome of the individual. Multiple random samples given the same vector 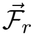 represent the IBD states at multiple unlinked loci in the genome of the individual.

We explored the utility of this approximation using simulations in two different ways. First, we investigated how large *r* needs to be in order for the approximation to have captured the major effects of the individual’s recent pedigree. Specifically, we asked how much IBD probability is unaccounted for by genetic transmission within the ancestral tree. For this, we implemented the method without modeling the deeper ancestry of the individual, so that the IBD status of the lineages remain unresolved. Rather than using the matrix **P** from (5) in the calculations for branches at the top level, *r*, we instead used the 4×4 identity matrix. With this modification, at the end of the calculation the five probabilities in 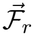 no longer sum to one. The remaining ‘unresolved probability’ provides an upper bound for improvements to 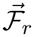 by increasing *r*.

For cutoff values *r* ∈ {0, 1, 2, 3, 4, 5, 6}, Figure S1 shows the mean of the unresolved probability computed from one million randomly generated ancestral trees (panels A and B) and the maximum value of the unresolved probability observed among ten million randomly generated ancestral trees (panels C and D). Smaller values of *s* lead to larger amounts of unresolved probability, unsurprisingly, because then the ancestral trees represent fewer generations of selfing. For similar reasons, a smaller probability of double reduction (*α* = 0 in panels A and C, *α* = 1/6 in panels B and D) results in less IBD and more unresolved probability. Depending of course on the purpose and the need to minimize error, Figure S1 suggests that *r* = 6 is sufficient to capture the main effects of the pedigree on individual IBD patterns. In this case, the largest values for the mean and the maximum unresolved probability, which occurred for *s* = 0.01 and *α* = 0 in Figure S1A and S1C, were 0.00270 and 0.00274, respectively.

**Figure S1:**
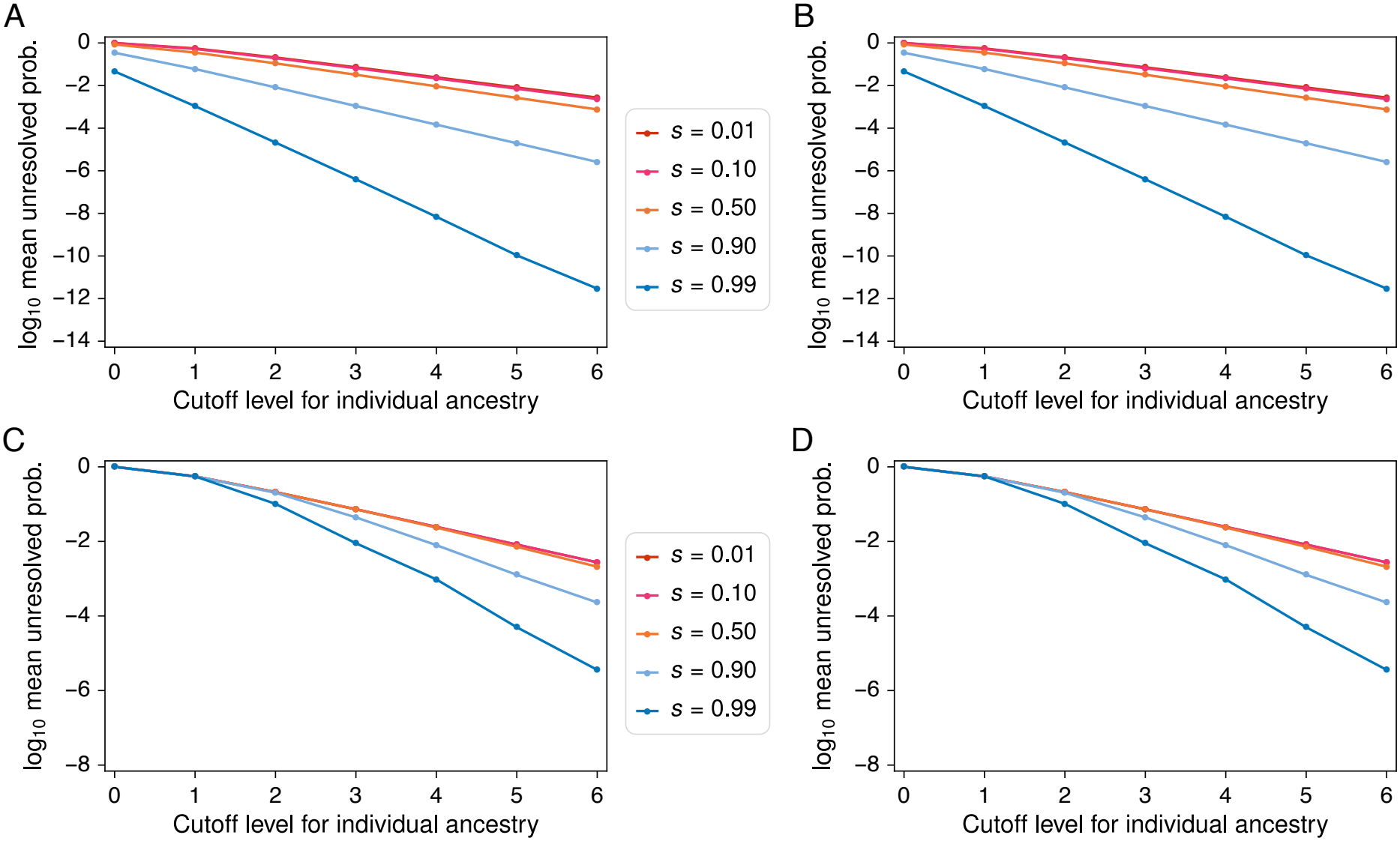
Extent to which ancestral trees with different cutoff levels fail to capture the effects of the pedigree on the IBD probabilities for for an autotetraploid individual. Panels A and B show the mean amount of unresolved probability as a function of the chosen cutoff level *r* ∈ {0, 1, 2, 3, 4, 5, 6} for a range of probabilities of selfing *s* ∈ {0.01, 0.1, 0.5, 0.9, 0.99} and two values of the probability of double reduction (*α* = 0 in A and *α* = 1/6 in B). Means were computed over 10^6^ independent ancestral trees. Panels C and D show the maximum value of the unresolved probability for any of 10^7^ independent ancestral trees, for these same values of *r, s* and *α* (0 in C and 1/6 in D).

The full IBD calculation, in which the deeper 2-line ancestry above the cutoff level is modeled using the matrix **P** in (5), distributes this unresolved probability among the five IBD patterns. Figure S1 shows that for *r* = 6 and over a broad range of *s* and *α*, the amount of probability resolved in this way never exceeds 0.003. The second way we explored the utility of the method was to ask how closely vectors of IBD probabilities for subtrees with cutoffs *i* ∈ {0, 1, 2, 3, 4, 5} approximate 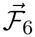 when all of these are calculated on the same ancestral tree. Here we are taking 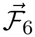 from the full method as a good proxy for the IBD probabilities of an individual given the population pedigree, and asking how precisely this might be approximated using smaller cutoff levels.

The vector 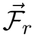 is a probability function and a point in the 5-dimensional simplex. To compare values, we used the Hellinger distance (Le Cam, 1986; Canonne, 2015), in this case is given by

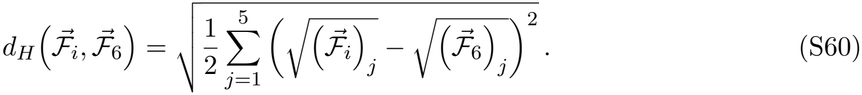

At the lower end, 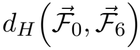 measures the effect of ignoring all but the single *k* in the immediate ancestry of the sampled individual back to the first outcrossing event. At the upper end, 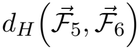 measures the effect of ignoring just the top-level branches in the ancestral tree. From the results for the unresolved probability displayed in Figure S1, we expect that 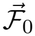 might approximate 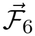 poorly, whereas 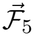 might approximate 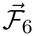 well.

**Figure S2:**
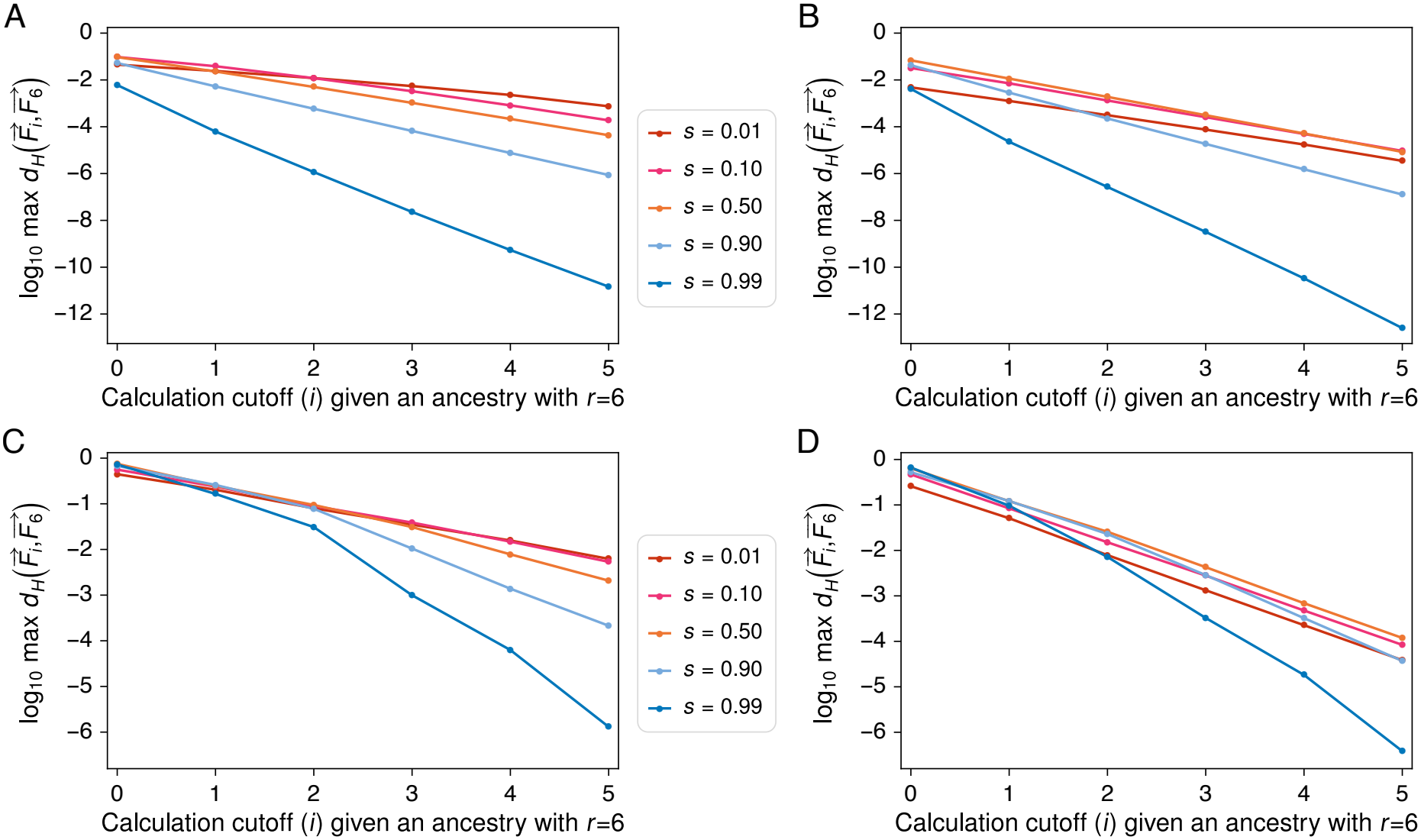
Effect of including more levels in the calculation of the five patterns of IBD for an autotetraploid individual conditional on individual’s particular pedigree. Panels A and B show the mean Hellinger distance (S60) as a function of the cutoff level *i* ∈ {0, 1, 2, 3, 4, 5} used in the calculation on ancestral trees with *r* = 6, across the same ranges of *s* and *α* in Figure S1. Means were computed over 10^6^ independent ancestral trees. Panels C and D show the maximum values of the Hellinger distances (S60) for any of 10^7^ independent ancestral trees for each pair of parameter values *i* ∈ {0, 1, 2, 3, 4, 5} and *α* ∈ {0, 1/6}. As in Figure S1 panels A and C are for *α* = 0 and panels B and D are for *α* = 1/6.

Figure S2 shows how well 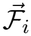 for *i* ∈ {0, 1, 2, 3, 4, 5} matches 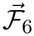 computed for the same ancestral tree. The ranges of parameters and numbers of replicates are the same as in Figure S1. The results in Figure S2 are somewhat more complicated, because they are no longer monotonic in *s*. Nonetheless, if the probability of double reduction is large or the probability of selfing is large, adopting a cutoff value of *r* = 3 should be sufficient to capture the main effects of the pedigree. For small values of *s* and small values of *α*, it would be advisable to *r* = 4 or *r* = 5, this again depending on the purpose and the need to minimize error.

Figures S3 through S8 show distributions of the five IBD probabilities, the elements of 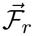, from simulations. As noted in the main text, cf. the discussion of (43) and Figure 5, these may be interpreted as prior distributions for a single sampled individual or as predictions about variation among individuals sampled from one very large population. Figures S3 through S8 display histograms for all five IBD patterns and for *r* ∈ {0, 1, 2, 3, 4, 5, 6}, illustrating the complexity of variation in IBD due to each individual having its own recent ancestry, here each being a single draw from the distribution of *κ*^(*r*)^. As series for *r* ∈ {0, 1, 2, 3, 4, 5, 6}, these distributions provided additional heuristic justification that a cutoff level of *r* = 4 or *r* = 3 will generally be sufficient to describe variation in IBD using this model. Figure S9 compares results from the model to results from SLiM when the same numbers of replicates are done in both, cf. Figure 6. Figure S10 shows that by increasing the numbers of replicates and using more bins for the probabilities of IBD patterns, it is possible to discern some finer details beyond what is visible in Figures S3 through S8.

**Figure S3:**
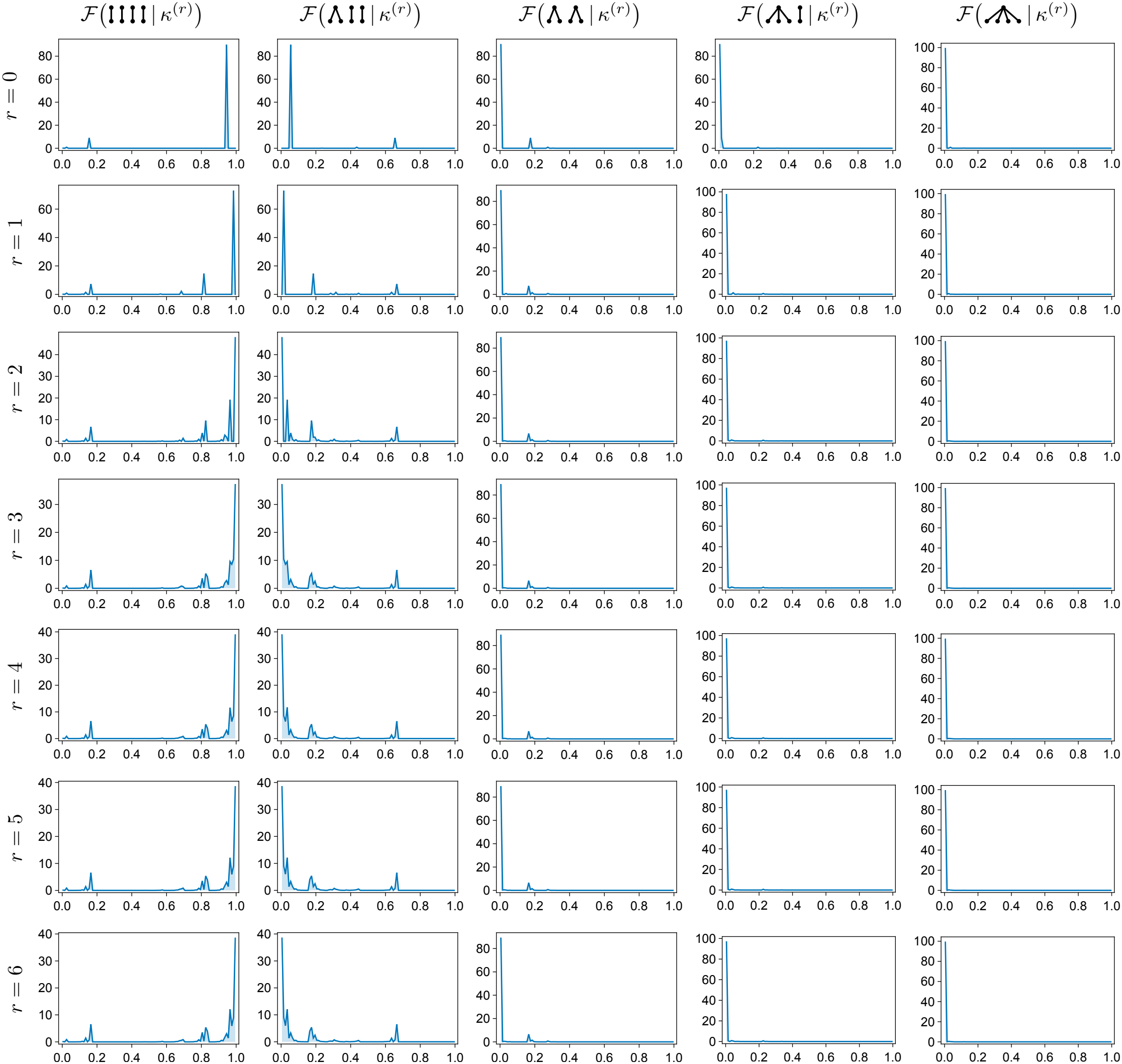
For *s* = 0.1 and *α* = 0: series of histograms of the five IBD probabilities conditional on the recent pedigree ancestry of an individual, represented by *κ*^(*r*)^ as in (43). Assuming cutoff levels *r* ∈ {0, 1, 2, 3, 4, 5, 6}, the five conditional probabilities were computed using (S55) for each of 10^7^ simulated ancestral trees. Histograms were built by placing these values into 100 equal-width bins spanning the unit interval. The total counts in each bin were then divided by 10^5^, that is by the expected number for a uniform[0, 1] distribution. With *s* = 0.1 and *α* = 0, the marginal expectations for the five IBD probabilities, from (20) through (24), are 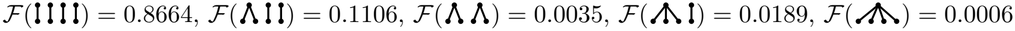.

**Figure S4:**
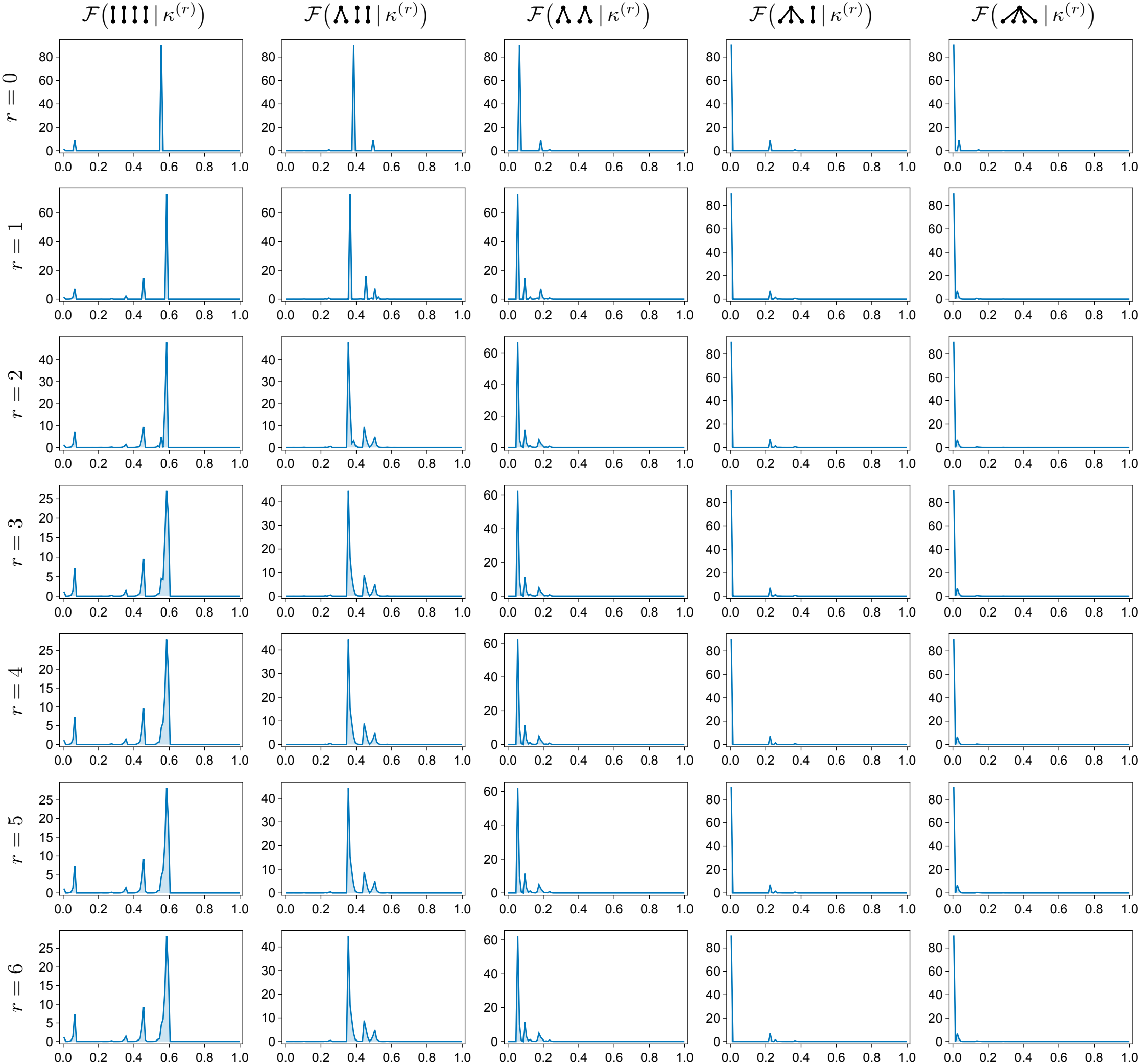
For *s* = 0.1 and *α* = 1/6: series of histograms of the five IBD probabilities conditional on the recent pedigree ancestry of an individual, represented by *κ*^(*r*)^ as in (43). Assuming cutoff levels *r* ∈ {0, 1, 2, 3, 4, 5, 6}, the five conditional probabilities were computed using (S55) for each of 10^7^ simulated ancestral trees. Histograms were built by placing these values into 100 equal-width bins spanning the unit interval. The total counts in each bin were then divided by 10^5^, that is by the expected number for a uniform[0, 1] distribution. With *s* = 0.1 and *α* = 1/6, the marginal expectations for the five IBD probabilities, from (20) through (24), are 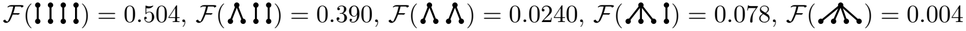.

**Figure S5:**
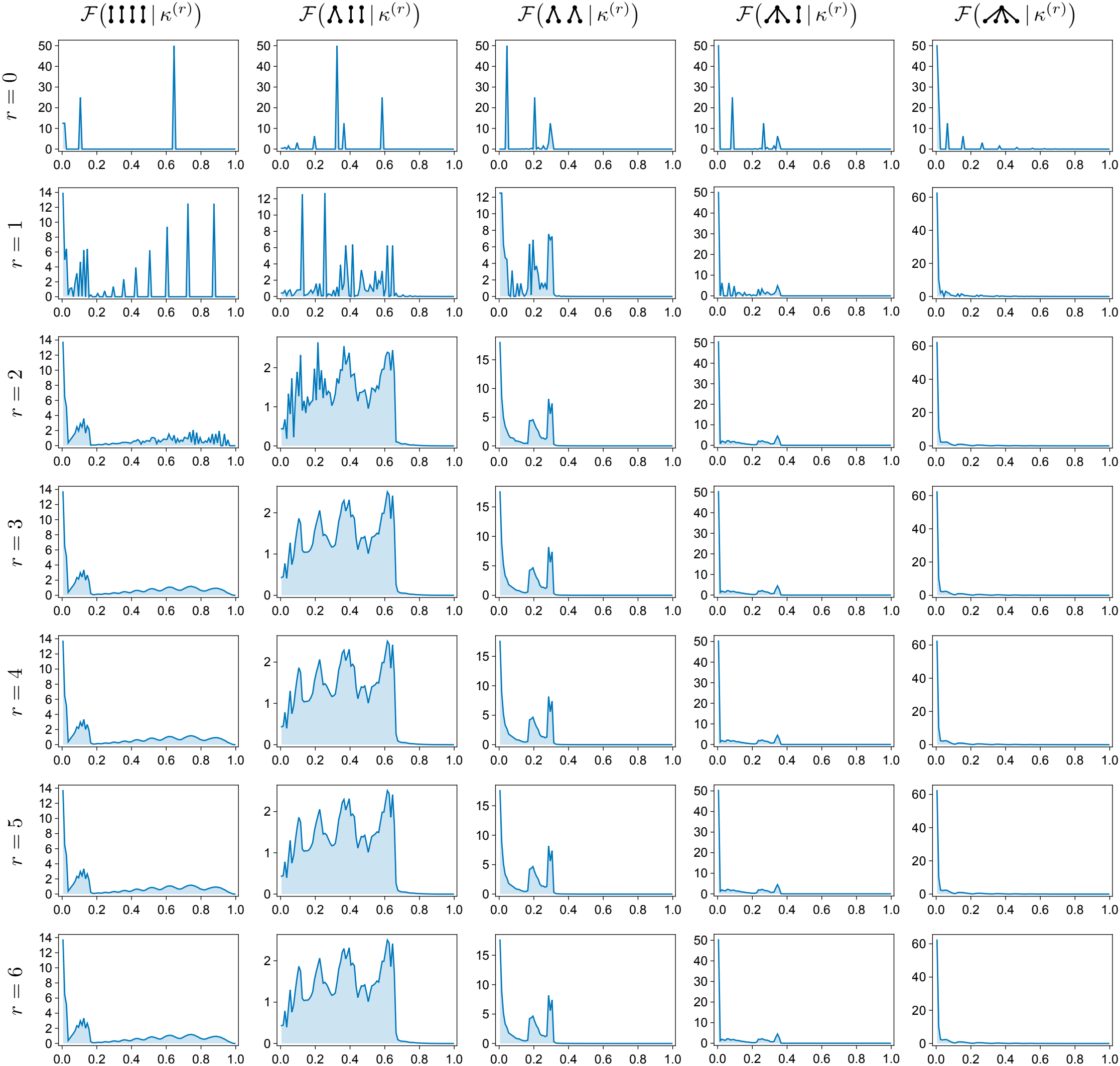
For *s* = 0.5 and *α* = 0: series of histograms of the five IBD probabilities conditional on the recent pedigree ancestry of an individual, represented by *κ*^(*r*)^ as in (43). Assuming cutoff levels *r* ∈ {0, 1, 2, 3, 4, 5, 6}, the five conditional probabilities were computed using (S55) for each of 10^7^ simulated ancestral trees. Histograms were built by placing these values into 100 equal-width bins spanning the unit interval. The total counts in each bin were then divided by 10^5^, that is by the expected number for a uniform[0, 1] distribution. With *s* = 0.5 and *α* = 0, the marginal expectations for the five IBD probabilities are, from (20) through (24), 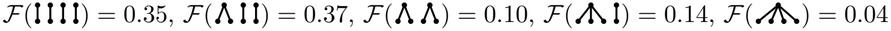.

**Figure S6:**
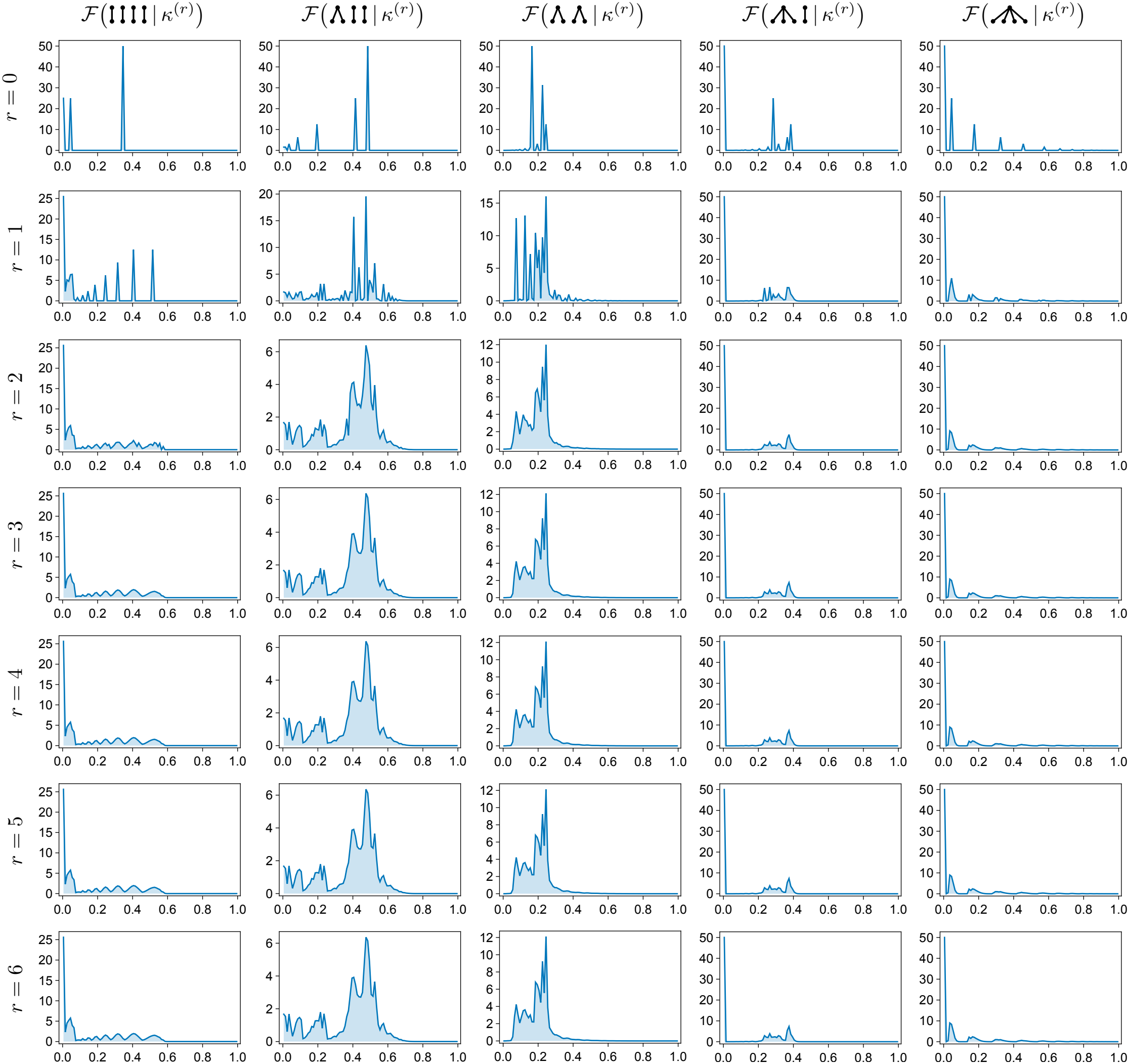
For *s* = 0.5 and *α* = 1/6: series of histograms of the five IBD probabilities conditional on the recent pedigree ancestry of an individual, represented by *κ*^(*r*)^ as in (43). Assuming cutoff levels *r* ∈ {0, 1, 2, 3, 4, 5, 6}, the five conditional probabilities were computed using (S55) for each of 10^7^ simulated ancestral trees. Histograms were built by placing these values into 100 equal-width bins spanning the unit interval. The total counts in each bin were then divided by 10^5^, that is by the expected number for a uniform[0, 1] distribution. With *s* = 0.5 and *α* = 1/6, the marginal expectations for the five IBD probabilities, from (20) through (24), are 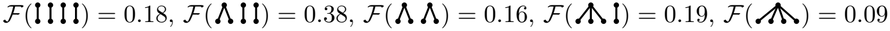.

**Figure S7:**
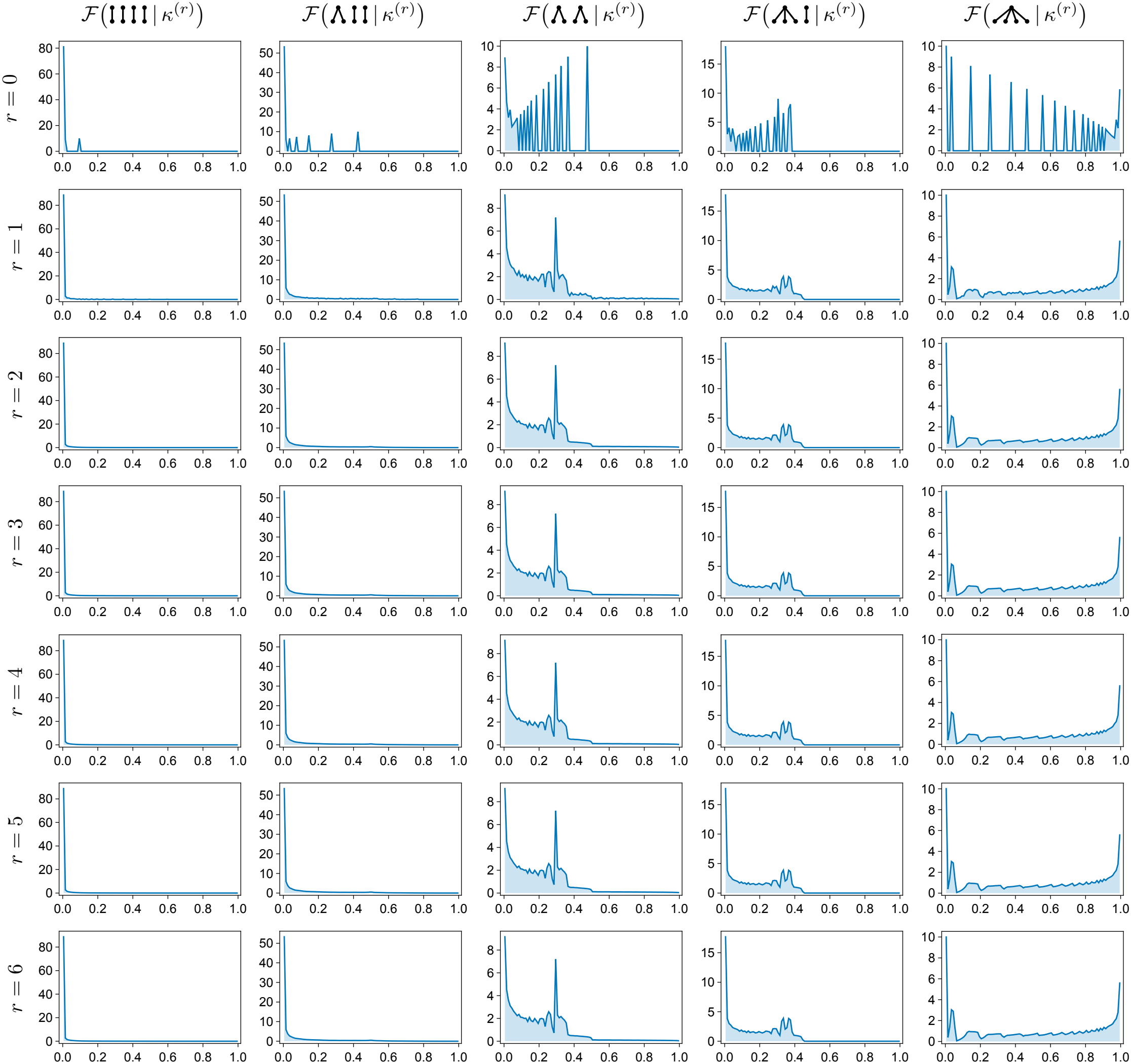
For *s* = 0.9 and *α* = 0: series of histograms of the five IBD probabilities conditional on the recent pedigree ancestry of an individual, represented by *κ*^(*r*)^ as in (43). Assuming cutoff levels *r* ∈ {0, 1, 2, 3, 4, 5, 6}, the five conditional probabilities were computed using (S55) for each of 10^7^ simulated ancestral trees. Histograms were built by placing these values into 100 equal-width bins spanning the unit interval. The total counts in each bin were then divided by 10^5^, that is by the expected number for a uniform[0, 1] distribution. With *s* = 0.9 and *α* = 0, the marginal expectations for the five IBD probabilities, from (20) through (24), are 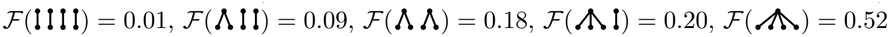.

**Figure S8:**
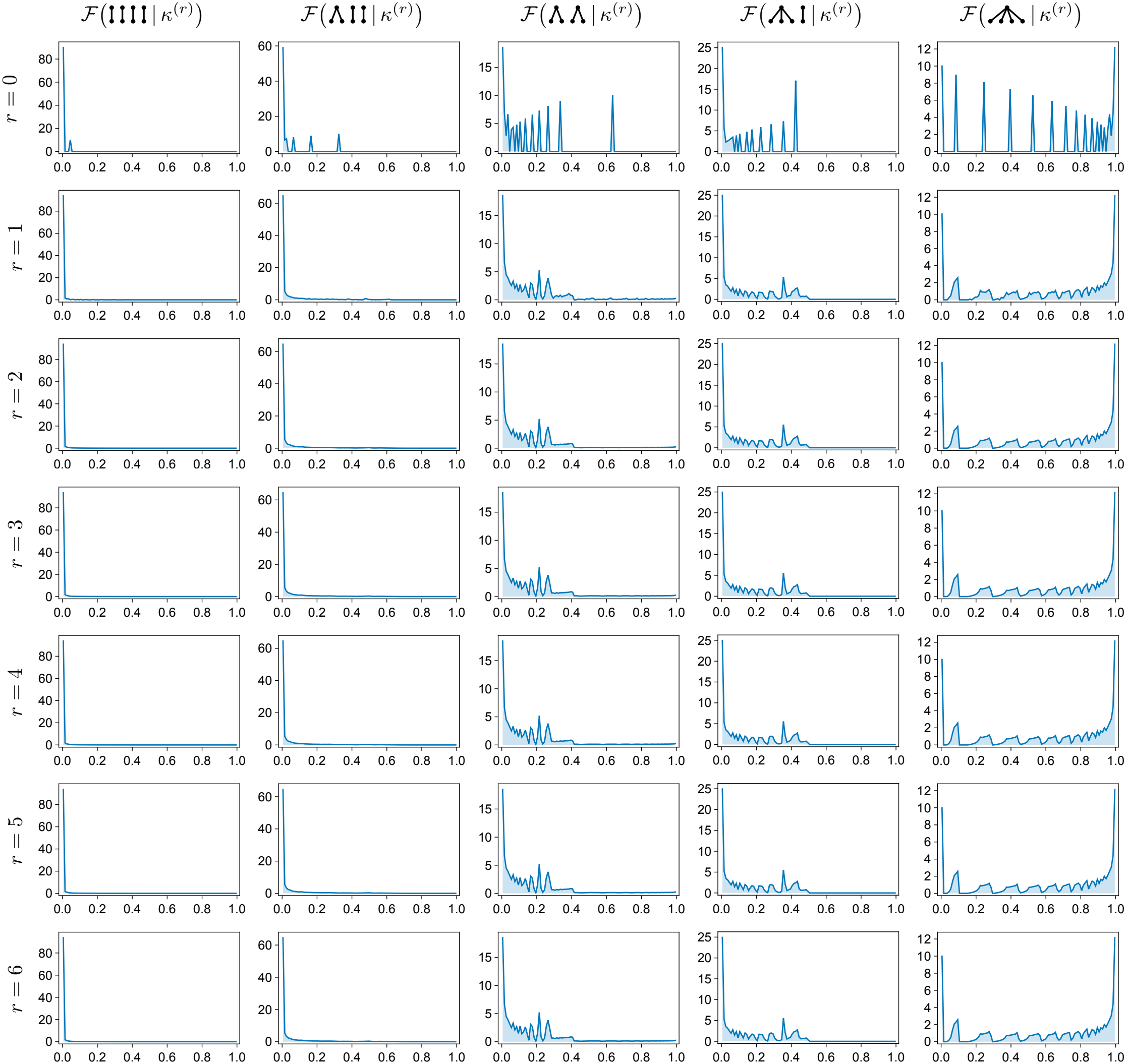
For *s* = 0.9 and *α* = 1/6: series of histograms of the five IBD probabilities conditional on the recent pedigree ancestry of an individual, represented by *κ*^(*r*)^ as in (43). Assuming cutoff levels *r* ∈ {0, 1, 2, 3, 4, 5, 6}, the five conditional probabilities were computed using (S55) for each of 10^7^ simulated ancestral trees. Histograms were built by placing these values into 100 equal-width bins spanning the unit interval. The total counts in each bin were then divided by 10^5^, that is by the expected number for a uniform[0, 1] distribution. With *s* = 0.9 and *α* = 1/6, the marginal expectations for the five IBD probabilities, from (20) through (24), are 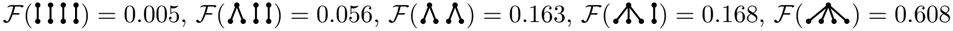.

**Figure S9:**
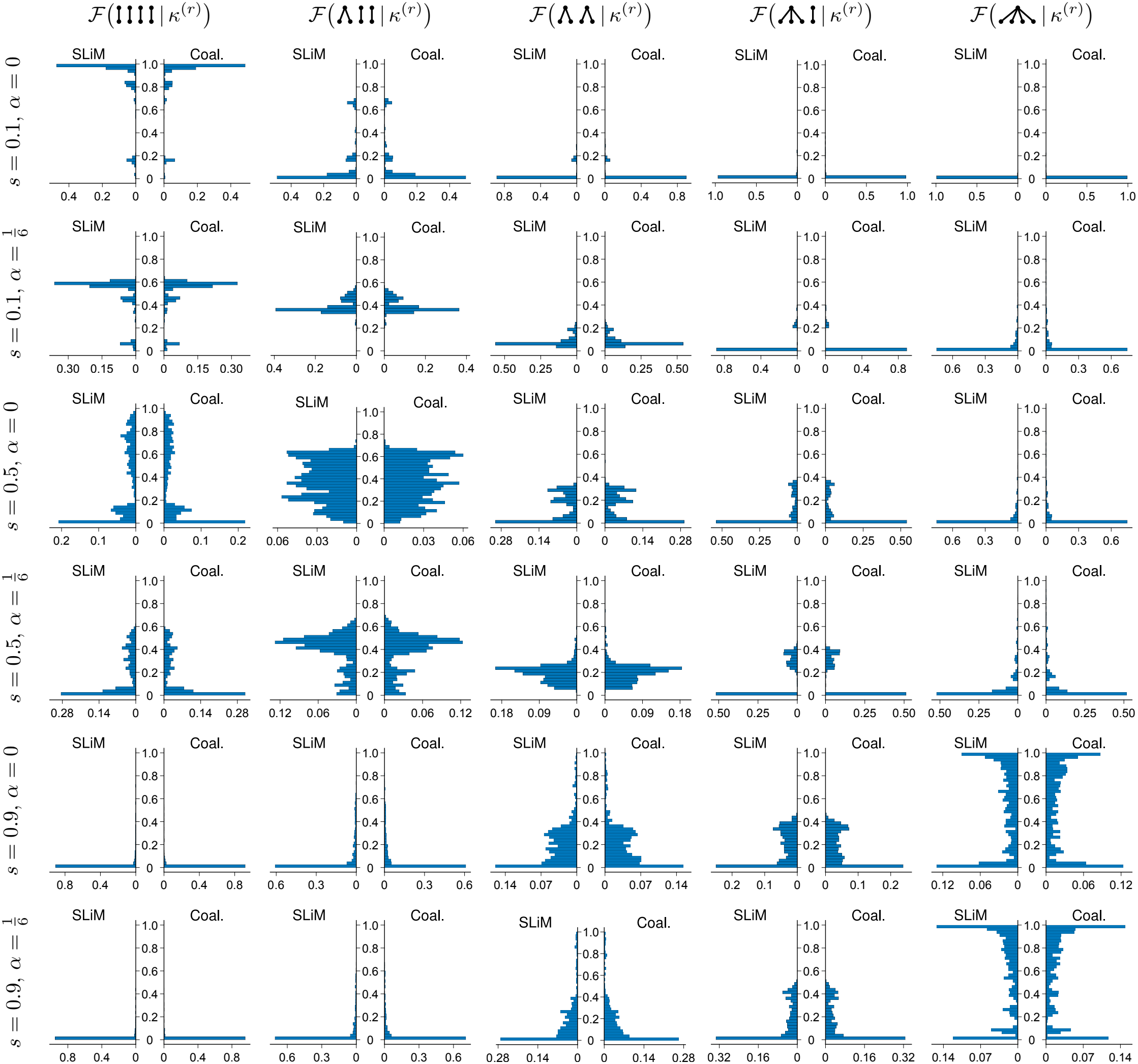
Comparisons of the distributions of the five IBD-pattern probabilities among individuals or recent ancestries, estimated using either SLiM or the approximate coalescent model. IBD-pattern probabilities were estimated based simulations of 1000 unlinked loci in 1000 sampled individuals.

**Figure S10:**
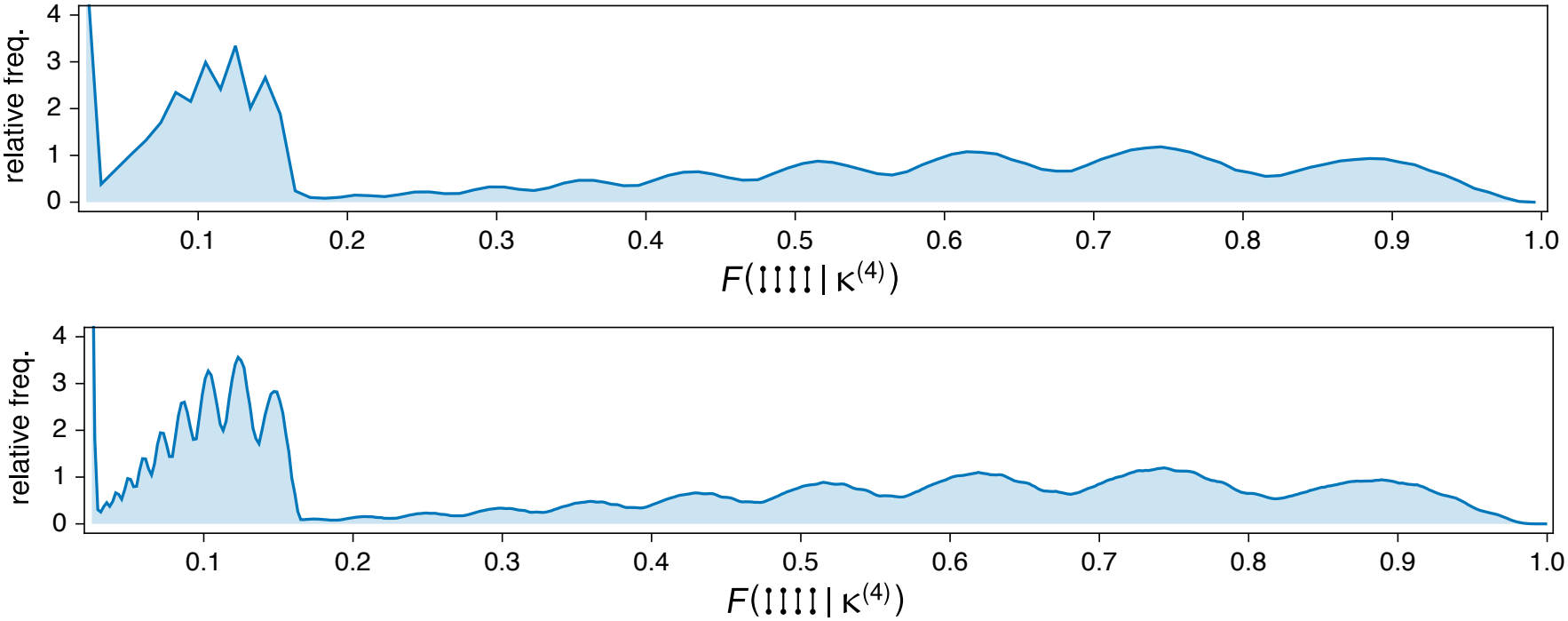
Top: same as the panel in the first column and fifth row of Figure S5, only plotted from 0.025 to 1 to show detail. Bottom: a remaking of the same panel but using 500 bins rather than 100 bins and 5×10^7^ rather than 10^7^ simulated ancestral trees. No additional peaks or other details are revealed by increasing the cutoff level from *r* = 4 here to *r* = 6 (not shown).

### 3 Analysis of identity disequilibria

To make the conditioning on the pedigree as clear as possible, in this section we will use indicator random variables for patterns of IBD. Generically we have

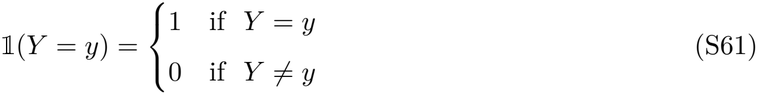

for some particular IBD pattern *y*.

#### 3.1 Diploids

For brevity, we use the same symbols here for diploids that we use for autotetraploids in the main text and in the next section. That is, in this section *X, Y, F* and *κ* should be understood as those for diploid individuals. Using (S61), we write

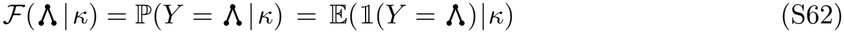

for the traditional measure of IBD for a diploid individual conditional on its recent pedigree ancestry. The expectation on the right-hand side of (S62) is over the coalescent process within the recent ancestry of the individual. Averaging over recent ancestries, we have

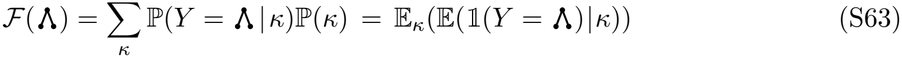

which we may also write simply as 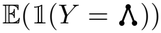. This averaging over *κ* can be interpreted in two ways: either as averaging over the unknown recent ancestry of a particular individual or as averaging over the recent ancestries of distinct individuals in an effectively infinite population. Following Haldane (1949), identity disequilibria are defined using the second interpretation.

Equations (S62) and (S63) are inbreeding coefficients, as the expectation for a particular individual with its particular pedigree ancestry and as the marginal expectation over the process of reproduction, respectively. For comparison with the autotetraploid case in the next section, we can also define

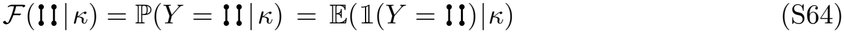

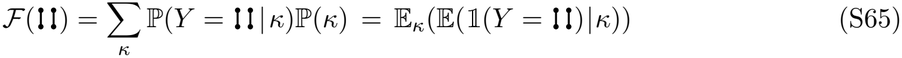

and 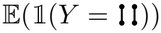 corresponding to (S65). There are only these two possible single-locus IBD states in the diploid case, so here we have the constraint

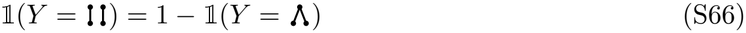

which we can use to simplify expressions for diploid identity disequilibria.

Consider two unlinked loci, A and B, each with two alleles. The expected genotype frequencies for a particular individual at locus A can be written

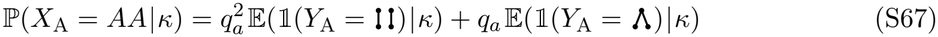

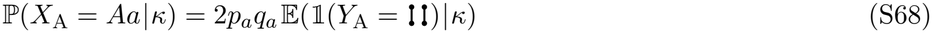

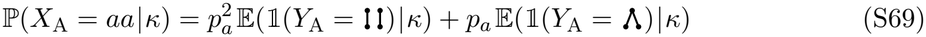

where *q*_*a*_ = 1 − *p*_*a*_ and *p*_*a*_ are the population frequency of alleles *A* and *a*. Averaging over *κ* as in (S63) and (S65) and using (S66) gives

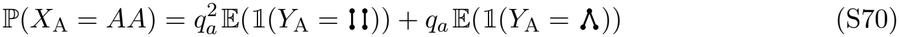

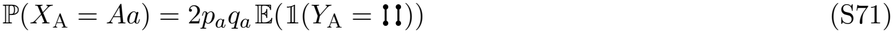

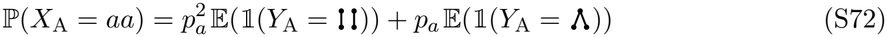

which are the marginal expected genotype frequencies. The corresponding expectations for locus B in the same individual are obtained by substituting *B* and *b* for *A* and *a* in (S67) through (S72).

The expected two-locus genotype frequencies for a particular individual are products of two terms, one for each locus. For the double homozygote *aabb*, we have

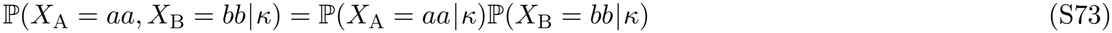

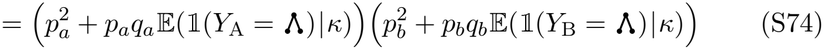

in which (S73) follows from the fact that genetic transmission or coalescence occurs independently at two unlinked given the pedigree, and (S74) uses the constraint (S66). Expanding (S74) and averaging over the recent pedigree ancestry gives

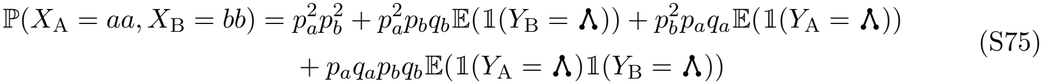

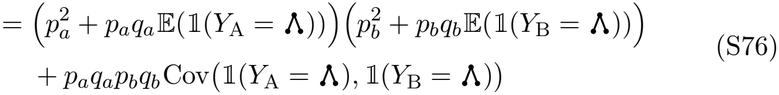

where the first term in (S76) is product of the marginal expectations ℙ(*X*_A_ = *aa*) and ℙ(*X*_B_ = *bb*). The covariance of the indicators of IBD at the two loci in (S76) can be rewritten using the law of total covariance then simplified using the fact that *Y*_A_ and *Y*_B_ are i.i.d. given *κ* to give

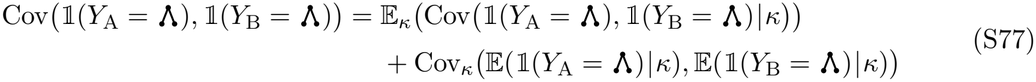

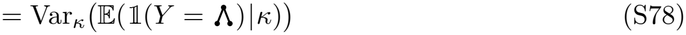

in which we have *Y* with no subscript in (S78) because it is the same for both loci. Overall,

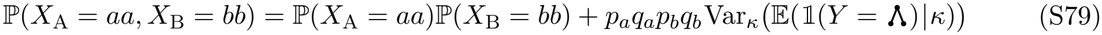

which is the original result of Haldane (1949), that in comparison to naive expectation double homozygotes will be overrepresented by an amount proportional to the variance of inbreeding coefficients among individuals in the population. Note that 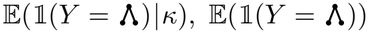 and 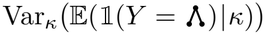 are called *f*, 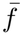 and *V*_*f*_ in Haldane (1949). In addition, 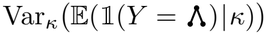 corresponds to what Weir and Cockerham (1973) called 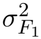 in their analysis of partial selfing.

Considering in this way all nine possible pairs of genotypes at two unlinked loci each with two alleles, it can be shown that the frequencies of all four double-homozygote genotypes follow the pattern of (S79), those of all four homozygote-heterozygote genotypes are *underrepresented* by twice the amount in (S79), so for example

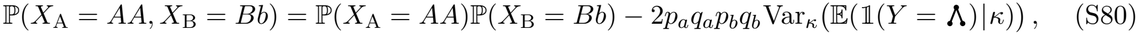

and finally the single double-heterozygote genotype is overrepresented by four times that amount,

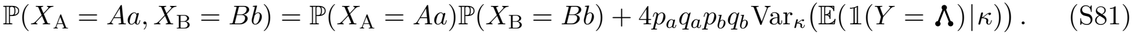

Equations (S79), (S80) and (S81) restate equation (2) and the next two unnumbered equations on page 16 of Haldane (1949).

For case of partial selfing, the results of Bennett and Binet (1956) and Kimura (1958) show that

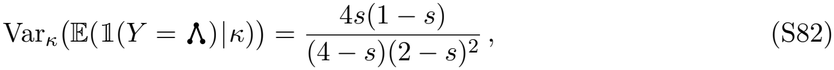

though neither states their results in terms of covariances of two-locus identity probabilities or variances of inbreedings coefficients, and neither cites Haldane (1949). Later authors did make these connections (Narain, 1966; Cockerham and Rawlings, 1967; Cockerham and Weir, 1968, 1973; Weir and Cockerham, 1969). Equation (S82) is identical to 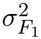 in Weir and Cockerham (1973, p. 260). See Newman et al. (2025) for a derivation of (S82) using indicator random variables and the fact, first noted by Cockerham and Rawlings (1967), that the recent pedigree ancestry of a diploid individual in the partial-selfing model is a single random draw from (40).

In order to compute the frequencies of the pairs of genotypes under partial selfing, as in (S70), (S71) and (S72), it is also necessary to have the single-locus inbreeding coefficient

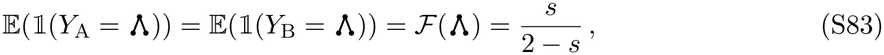

which is originally due to Haldane (1924).

Following Haldane (1949), we are interested in whether the observation of a rare genotype at one locus in a sampled individual tells us something about the IBD status of the individual which makes it more likely to observe a rare genotype at a second, unlinked locus. We will use

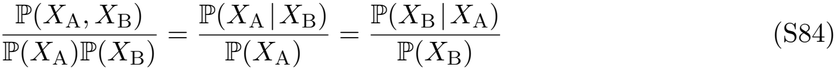

to measure this possible overrepresentation of two-locus genotypes relative to their expected frequencies assuming independence between loci. As shorthand we will call this the “excess” but note that (S84) can be less than 1 and then indicates an underrepresentation or deficiency. When (S84) is equal to 1, genotypes at unlinked loci are independent and there is no identity disequilibrium.

Kimura (1958) used (S84) to quantifies these associations. Analogous to (S76), the covariance

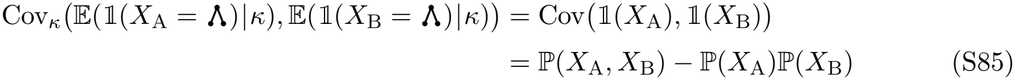

which is equal to zero when there is no identity disequilibrium, is another natural measure.

For comparison with results for autotetraploids presented in the next section, Figure S11 shows how the excess (S84) depends on *s*, and Figure S12 does the same for its two components ℙ(*X*_A_, *X*_B_) and ℙ(*X*_A_) ℙ(*X*_B_). For both Figures S11 and S12, we assume that the alternative alleles at both loci are in 1% frequency in the population. For Figure S11, we avoid the degenerate case *s* = 1 by considering only *s* ∈ [0, 0.99]. When *s* = 1, (S84) is undefined for any genotypes with either *X*_A_ = *Aa* or *X*_B_ = *Bb*.

Figure S11, quantifies the excess of homozygote-homozygote and heterozygote-heterozygote genotypes and deficiency of homozygote-heterozygote genotypes due to variation in inbreeding among individuals. We note that for all nine genotypes there is no identity disequilibrium when *s* = 0, because in this case all recent ancestries are identical, so there is no variation in inbreeding among individuals. Haldane (1949) focused on what is shown in the bottom right panel of Figure S11 and had in mind low levels of inbreeding typical of humans. In our model, when *p*_*a*_ = *p*_*b*_ = 0.01, the excess is greatest when *s* ≈ 0.02, in which case the chance of seeing genotype *bb* at locus B given genotype *aa* at locus A is about 13 times higher than expected under the assumption of independence. As Figure S12 shows, the chance of seeing genotype *aabb* at all is quite small in this case, which is not surprising because ℙ(*X*_A_ = *aa*) = ℙ(*X*_B_ = *bb*) = 0.0002. Although there is also an excess of genotype *AABB*, here the effect is quite small because *AABB* is so common and observing *AA* or *BB* tells us very little about the IBD status of the individual.

For predominantly selfing plants or other species with high levels of inbreeding, the middle panel of Figure S11 shows that seeing a heterozygous genotype at one locus can be a strong signifier that an individual is unusually outbred, which in this case significantly increases the chance of heterozygosity at an unlinked locus. In the middle panel of Figure S11, there is a 34-fold excess when *s* = 0.99. Finally, we note that both Figure S11 and Figure S12 are symmetric across the diagonal. Most obviously, this is due to our assumption that *p*_*a*_ = *p*_*b*_. But it also relies on the processes of genetic transmission being the same at both loci, which for autotetraploids would further require the double-reduction probability to be the same at both loci.

**Figure S11:**
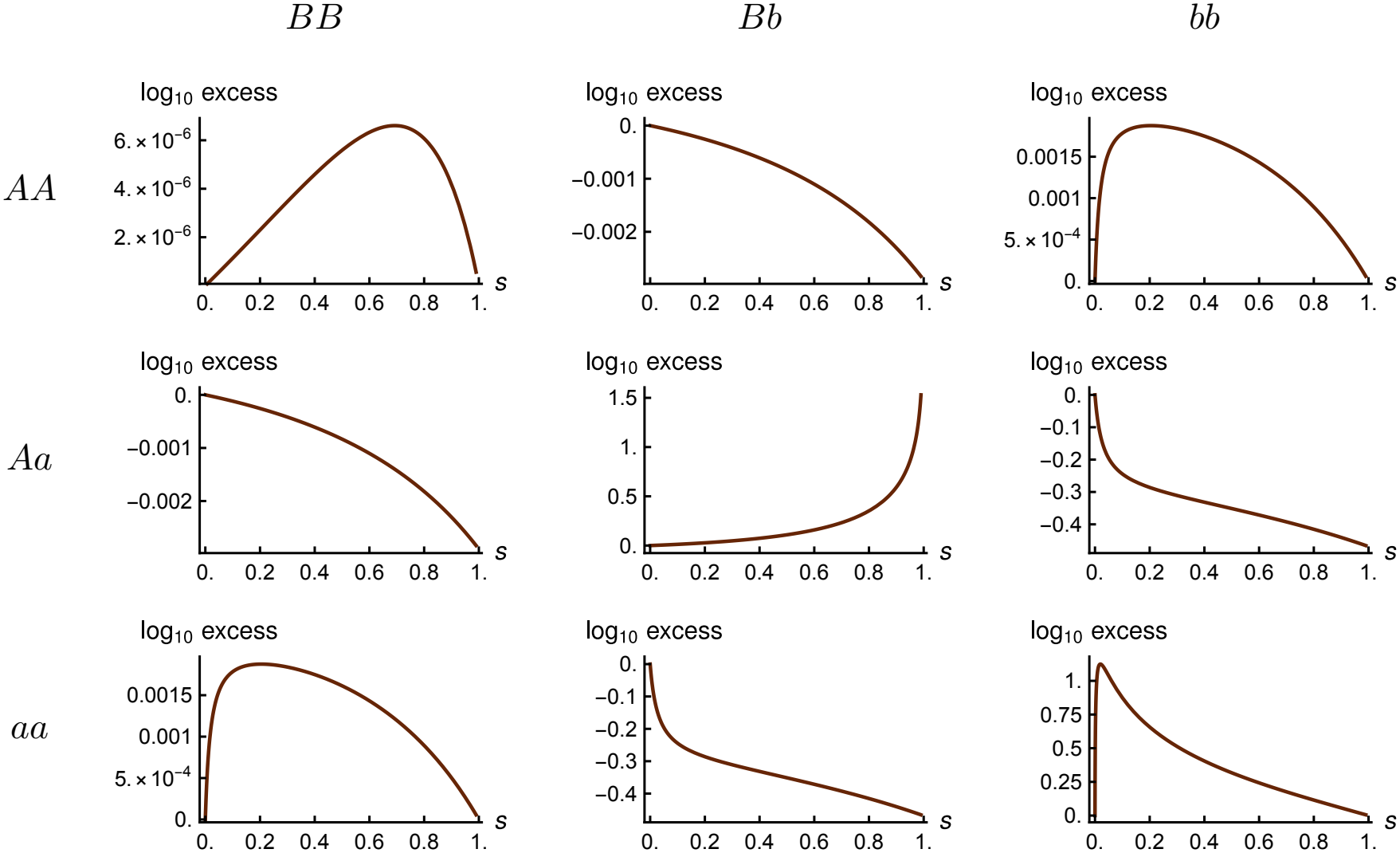
Log_10_ of ℙ(*X*_A_, *X*_B_)/(ℙ(*X*_A_) ℙ(*X*_B_)) as a function of *s* ∈ [0, 0.99] for all pairs of genotypes at two unlinked loci in a diploid individual, when *p*_*a*_ = *p*_*b*_ = 0.01. ℙ(*X*_A_, *X*_B_) was computed as in (S79), (S80) or (S81), and ℙ(*X*_A_) and ℙ(*X*_B_) were computed as in (S70), (S71) or (S72).

**Figure S12:**
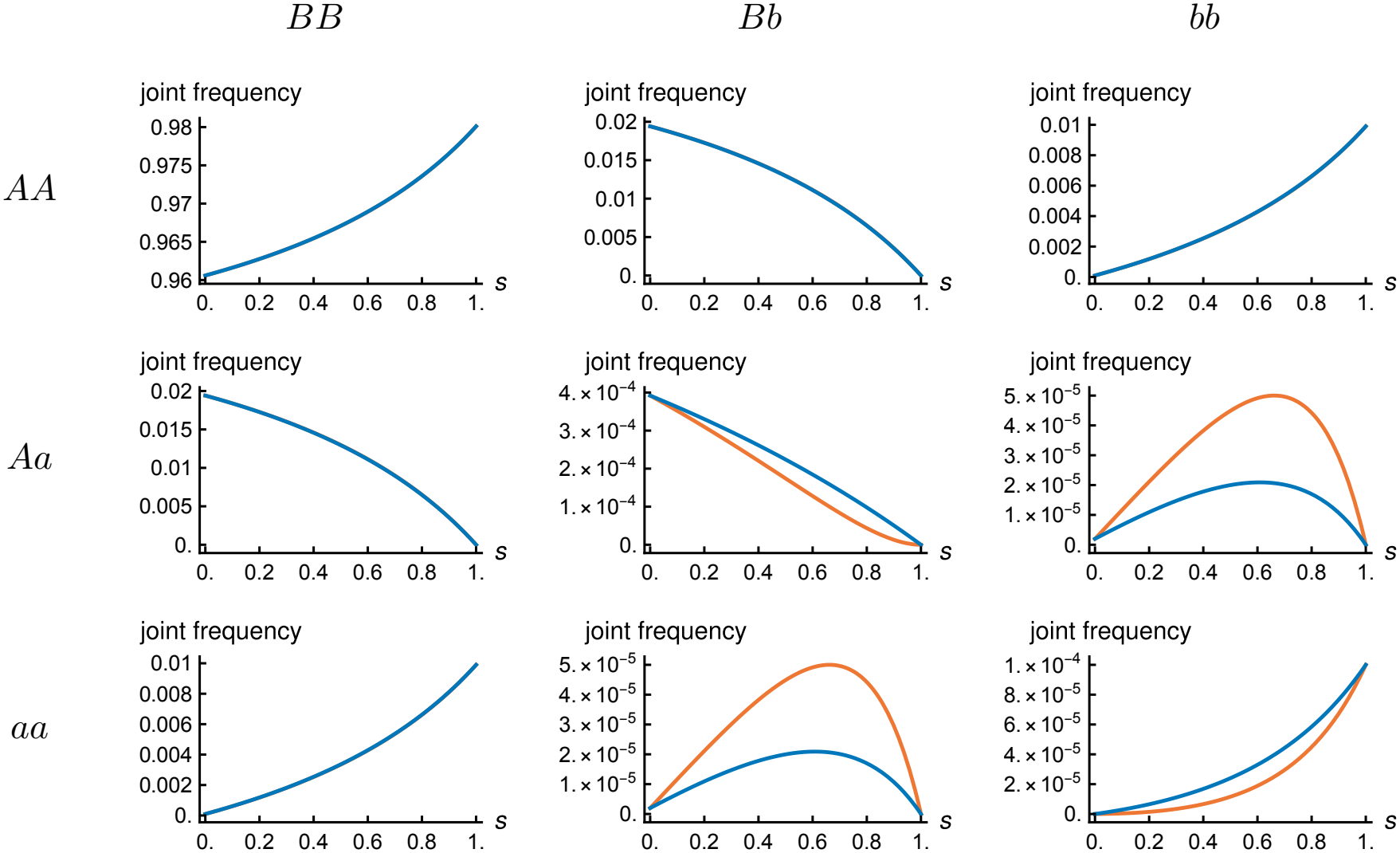
The two-locus joint frequency, ℙ(*X*_*A*_, *X*_*B*_) shown in blue, and its expected value assuming independence, ℙ(*X*_*A*_) ℙ(*X*_*B*_) shown in orange, for all pairs of two-locus diploid genotypes as in Figure S11.

#### 3.2 Autotetraploids

The genetics of autotetraploids with tetrasomic inheritance is substantially more complex than that of diploids. For diploids, there are just the two possible IBD patterns 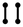 and 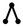. Due to the constraint (S66), we need only consider a single type of inbreeding coefficient, be it 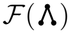 marginal to the recent ancestry of an individual or 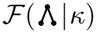 conditional on the recent ancestry of an individual. For autotetraploids, we have five IBD patterns and four kinds of inbreeding coefficients. Also, whereas applying the constraint (S66) considerably simplifies the results for diploids, applying the analogous constraint in autotetraploids does not. In any case, we can proceed as before by defining indicator random variables for each IBD pattern, and making the autotetraploid extensions of (S62) and (S63) in order the describe patterns of identity disequilibrium.

Rather than 9 possible genotypes at two loci each with two alleles, we now have 25. We can compute the appropriate probabilities of each as in (S75) and (S76). We will consider just one example for illustration, the genotype *AAaaBBbb*. We have

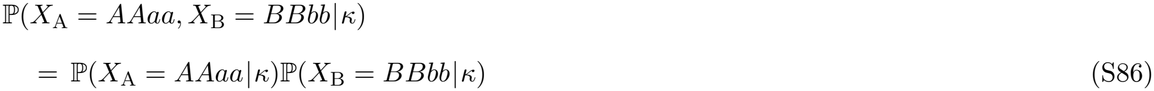

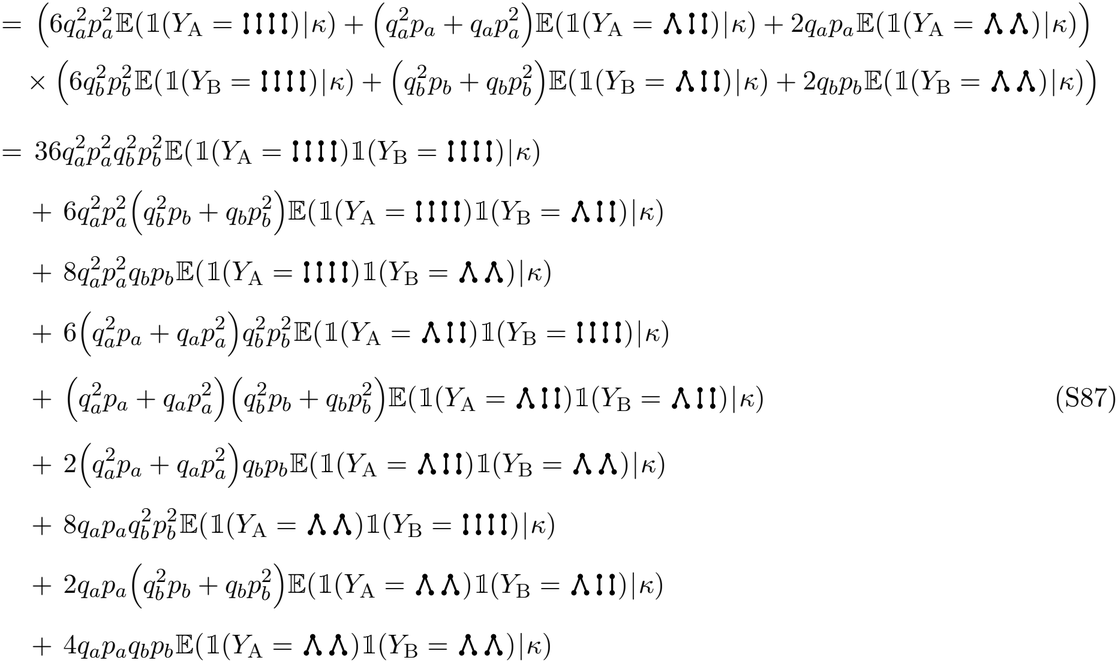

in which we substituted the conditional versions of (37) for each locus into (S86), then expanded. Note that E(1 (*Y*_A_) 1 (*Y*_B_) | *κ*) = E (1 (*Y*_A_) | *κ*) E (1 (*Y*_B_) | *κ*) due to conditional independence, and for a given cutoff level *r* can be computed approximately as the product of two entries of (S55).

Considering all five expressions for single-locus genotype frequencies, (35) through (39), it is clear that the expressions for other two-locus genotype frequencies would usually include more terms than the nine in (S87). Although we do not pursue it here, by applying the constraint

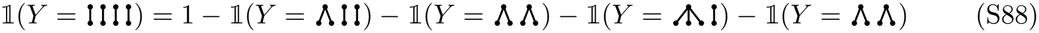

we could express all 25 joint frequencies in terms of 16 pairs of IBD states at two unlinked loci in an individual, that is between all pairs of the IBD states on the right-hand side of (S88).

Averaging over the recent ancestry of the individual, *κ*, in (S87) we obtain the marginal probability ℙ(*X*_A_ = *AAaa, X*_B_ = *BBbb*) in terms of the joint frequencies of IBD patterns at the two loci. Analogous to the diploid case, e.g. in (S76), this can be written

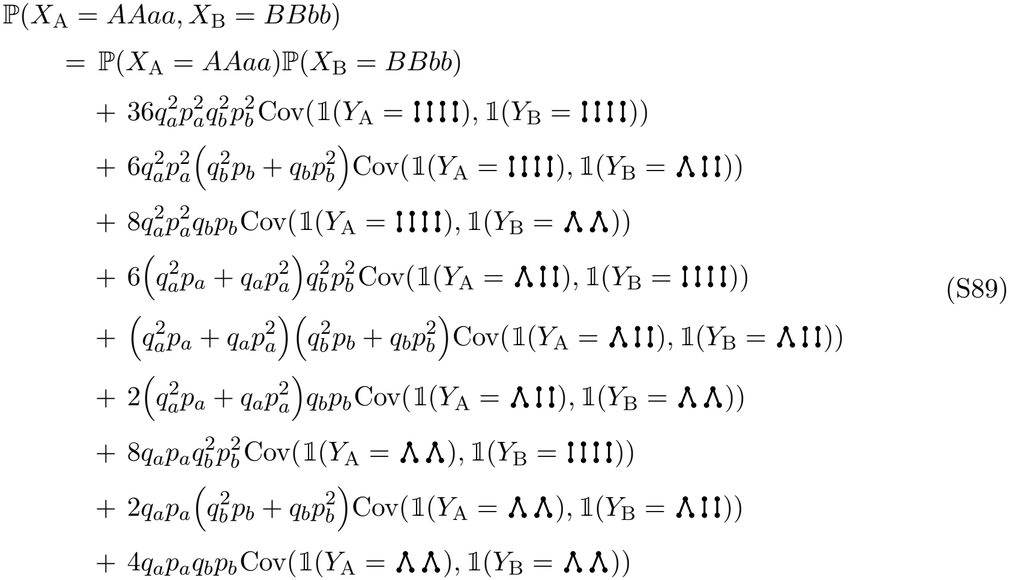

with ℙ(*X*_A_ = *AAaa*) and ℙ(*X*_B_ = *BBbb*) as in (37). Although the 25 quantities ℙ(*X*_A_, *X*_B_) are marginal to the pedigree, we to do attempt analytical solutions. Instead we compute them as averages of (S87) and 24 similar expressions, over large numbers of ancestral trees, *κ*^(*r*)^, in simulations.

Figure S13 plots the excess (S84), also given as (44) in the main text, for each of the 25 pairs of genotypes at two unlinked loci (rows for locus A, columns for locus B) as a function of the selfing probability, *s*, and for five values of the probability of double reduction which is assumed to be the same at the two loci, *α*_A_ = *α*_B_ ∈ {0, 1/24, 1/12, 1/8, 1/6}. Figure S14 does the same, but assuming that *α*_A_ = 0 while *α*_B_ ∈ {0, 1/24, 1/12, 1/8, 1/6}. In both Figures S13 and S14, it is assumed that the alternative allele is in 1% frequency at both loci, as in diploid case in Figure S11.

Broadly, the patterns of identity disequilibria in autotetraploids are similar to those in diploids. The four double homozygotes at the corners and the double heterozygotes along the diagonal in Figures S13 and S14 are all overrepresented compared to their expected frequencies assuming independence. However, autotetraploidy introduces a U-shaped pattern with respect to *s*, not seen in diploids, which is also shown in Figure 7. In addition, whereas the curves in Figure S11 are either strictly positive or strictly negative, for many pairs of autotetraploid genotypes in Figures S13 and S14 they cross zero at some values of *s*, at points which also depend on *α*_A_ and *α*_B_. Another difference is that when *α*_A_ ≠ *α*_B_, the array of plots is no longer symmetric across the diagonal (Figure S14). Finally, the effects of varying *α* at a locus tend to be more pronounced when two copies of the rare alternative allele are observed, which we presume is meditated by the effect of *α* on the probabilities of IBD patterns 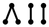 and 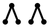.

For reference, Figures S15 and S16 show the same sort of excesses but for the underlying IBD patterns, as if we could observe these directly. Via equations like (S89), these patterns together with the allele frequencies, *p*_*a*_ and *p*_*b*_, fully explain the patterns in Figures S13 and S14. But our analysis of them has not led to any intuitive or instructive conclusions. Figures S17 and S18 display the two-locus genotype frequencies corresponding to one case of the excess plotted in Figures S13 and S14. Figures S19 and S20 do the same for IBD patterns, with respect to Figures S15 and S16.

**Figure S13:**
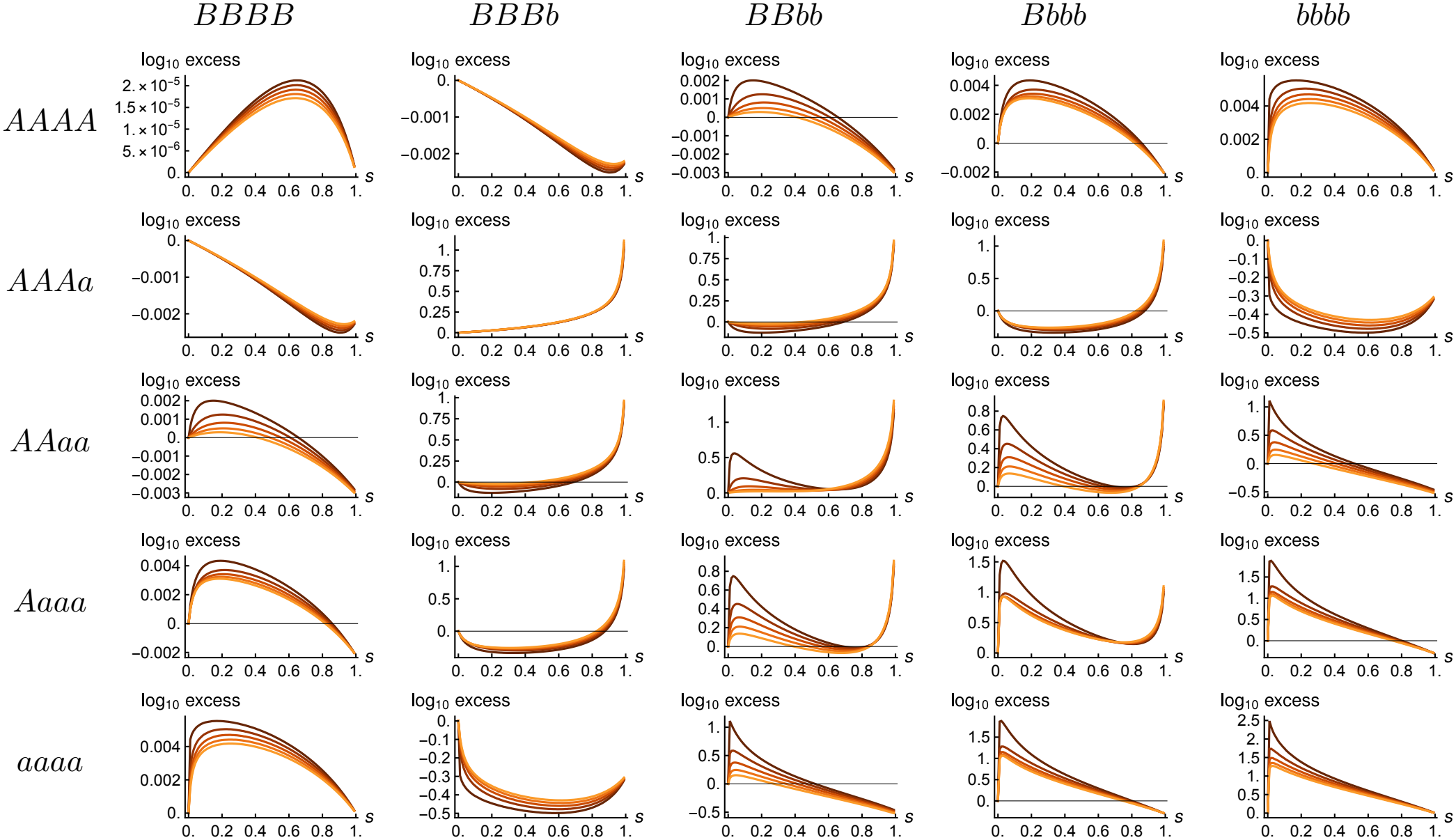
Log_10_ of ℙ(*X*_A_, *X*_B_)/(ℙ(*X*_A_) ℙ(*X*_B_)) for all pairs of genotypes at two unlinked loci, each with two alleles, in an individual. ℙ(*X*_A_, *X*_B_), ℙ(*X*_A_) and ℙ(*X*_B_) were estimated from simulations of 10^7^ recent ancestries, *κ*^(3)^, i.e. with cutoff level *r* = 3, for each of 100 values of *s* evenly spaced from 0 to 0.99. Curves for five increasing values of *α*_A_ = *α*_B_ ∈ {0, 1/24, 1/12, 1/8, 1/6} are shown in brown to orange.

**Figure S14:**
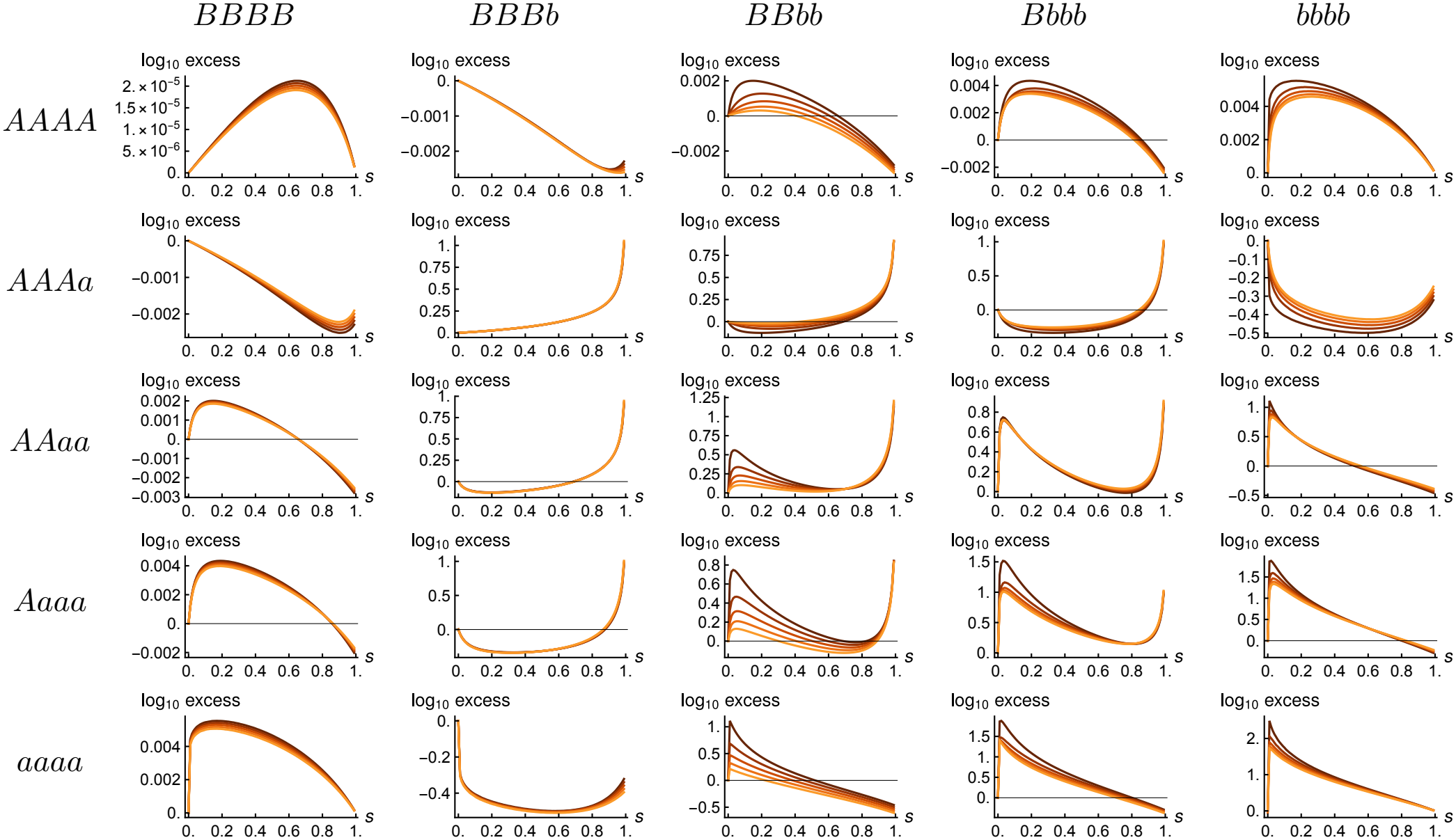
Same as Figure S13 but with fixed *α*_A_ = 0.

**Figure S15:**
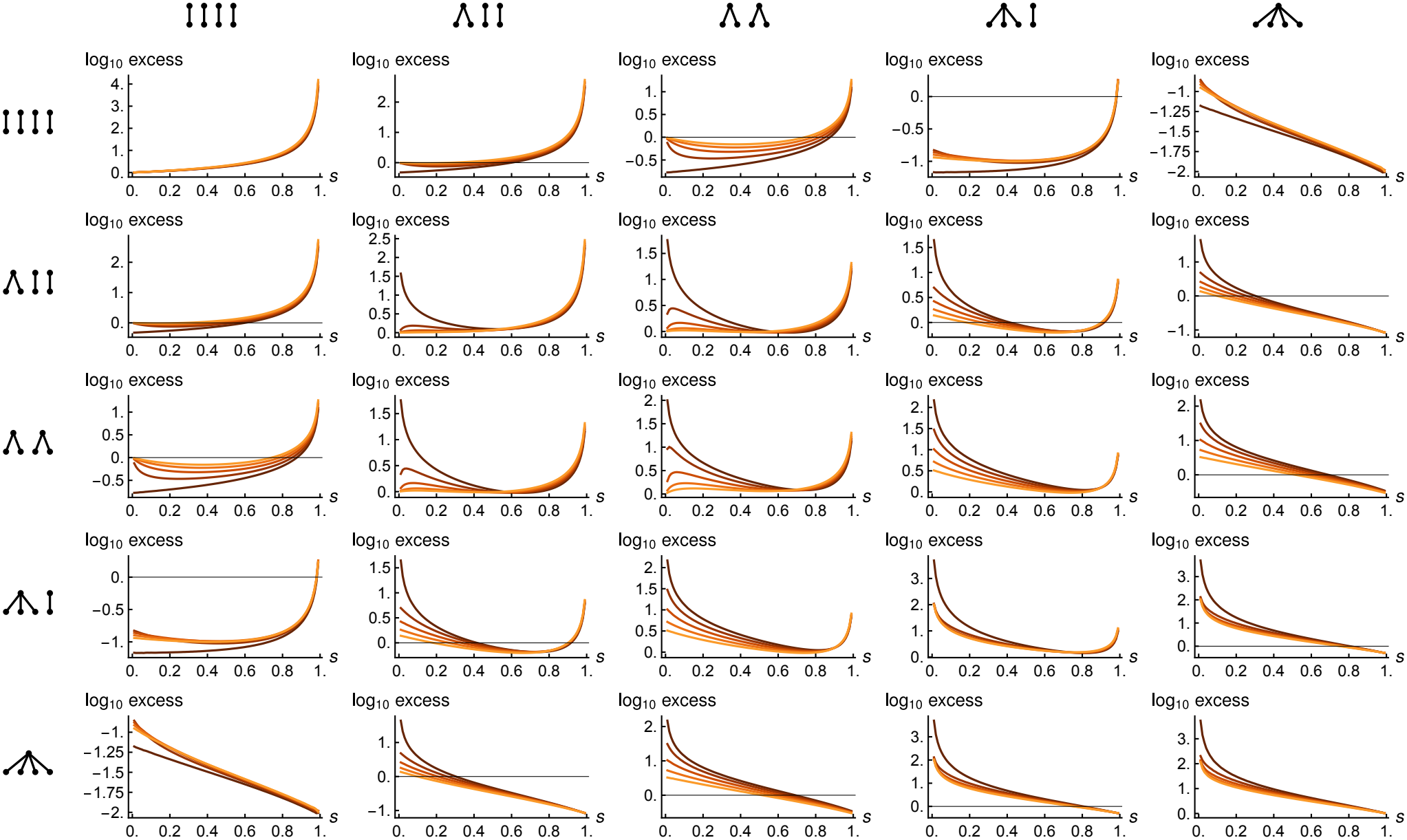
Log_10_ of ℙ(*Y*_A_, *Y*_B_)/(ℙ(*Y*_A_) ℙ(*Y*_B_)) for all pairs of IBD patterns at two unlinked loci in an individual (patterns for locus *A* on the left, patterns for locus *B* above). ℙ(*Y*_A_, *Y*_B_), ℙ(*Y*_A_) and ℙ(*Y*_B_) were estimated from simulations of 10^7^ recent ancestries, *κ*^(3)^, i.e. with cutoff level *r* = 3, for each of 100 values of *s* evenly spaced from 0 to 0.99. Curves for five increasing values of *α*_A_ = *α*_B_ ∈ {0, 1/24, 1/12, 1/8, 1/6} are shown in brown to orange.

**Figure S16:**
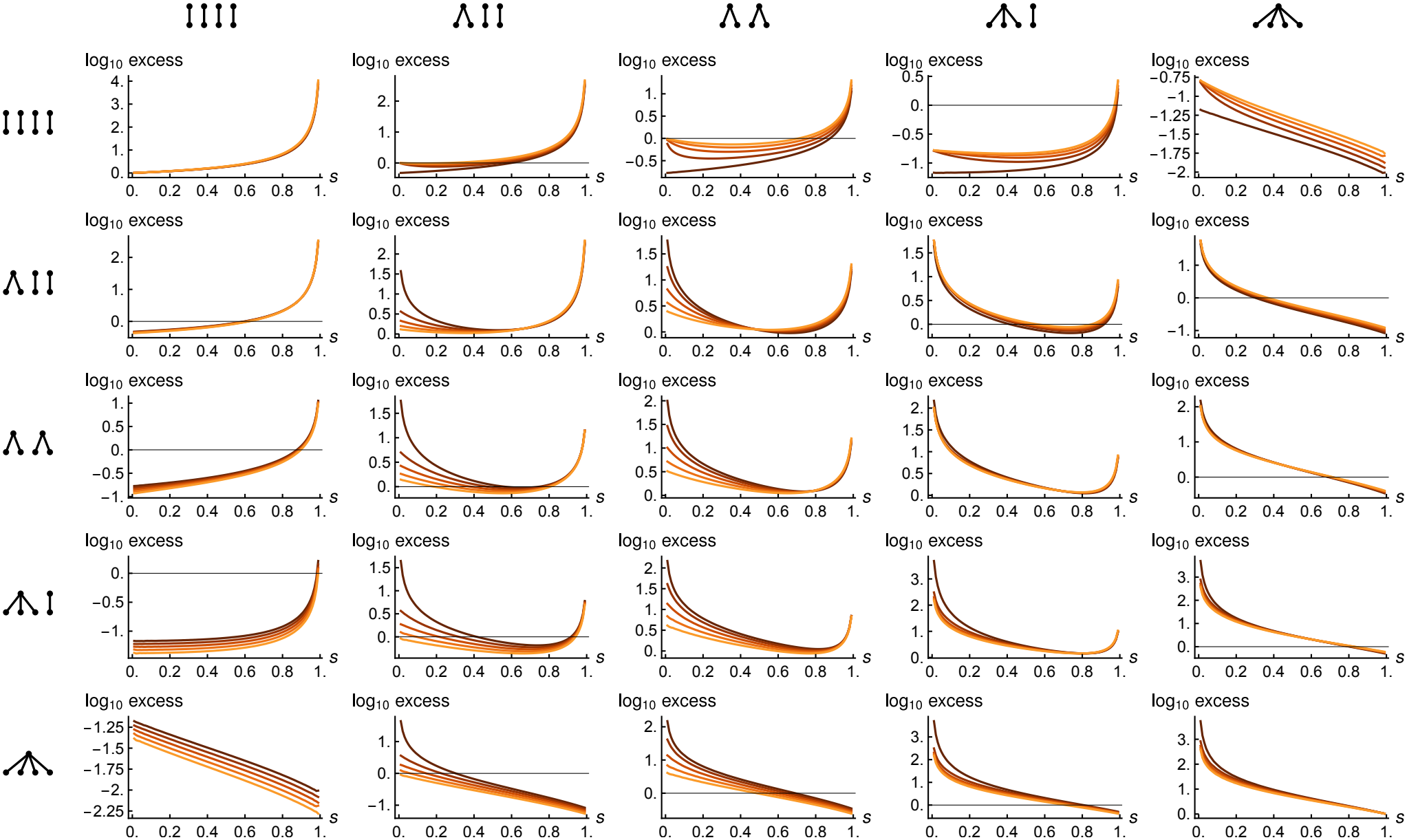
Same as Figure S15 but with fixed *α*_A_ = 0.

**Figure S17:**
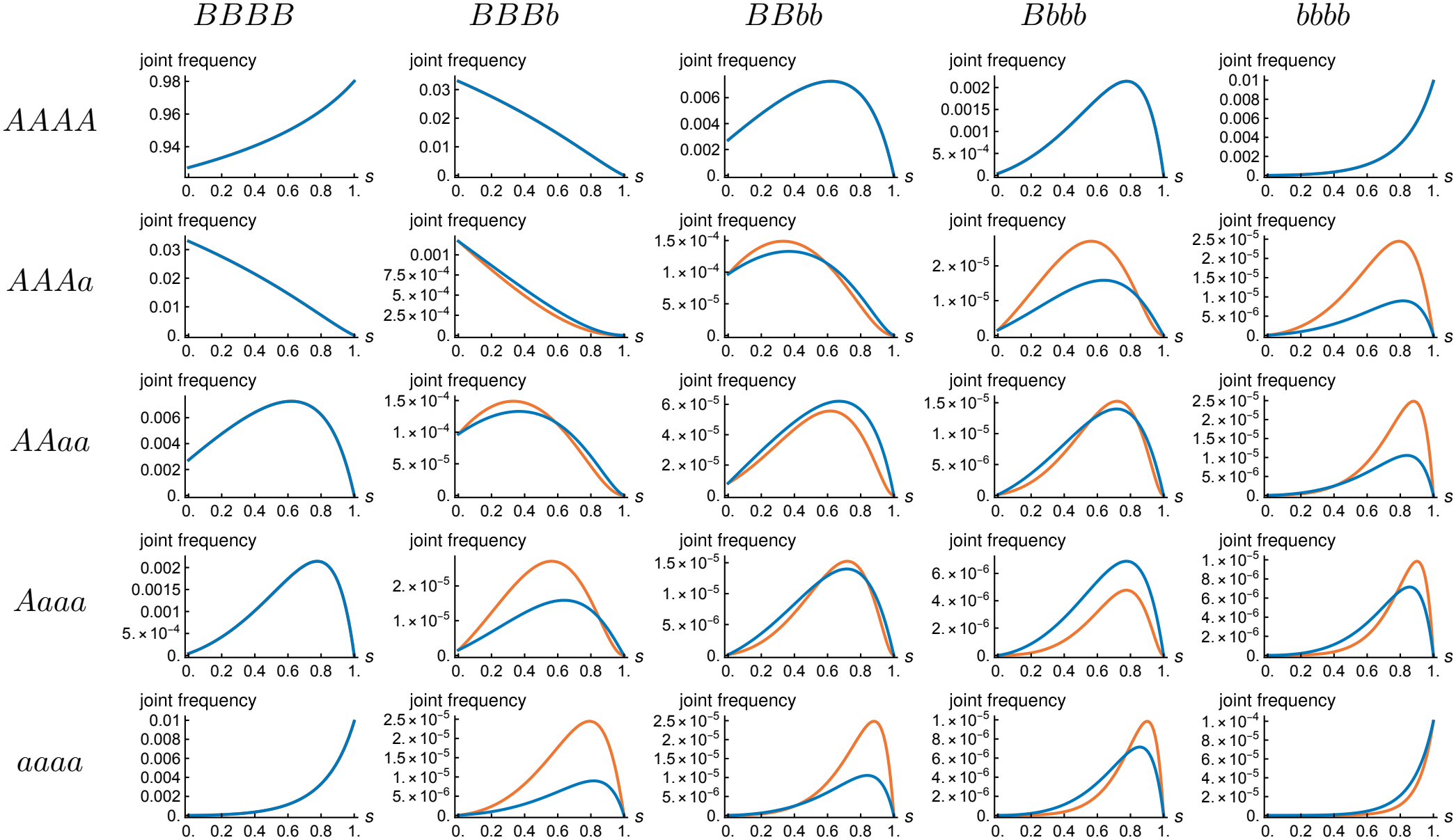
ℙ(*X*_*A*_, *X*_*B*_), shown in blue, and ℙ(*X*_*A*_) ℙ(*X*_*B*_), shown in orange, for all pairs of genotypes at two unlinked loci, each with two alleles, in an individual. ℙ(*X*_A_, *X*_B_), ℙ(*X*_A_) and ℙ(*X*_B_) were estimated from simulations of 10^7^ recent ancestries, *κ*^(3)^, i.e. with cutoff level *r* = 3, for each of 101 values of *s* evenly spaced from 0 to 1, assuming *α*_A_ = *α*_B_ = 1/12, i.e. corresponding to the third case in Figure S13.

**Figure S18:**
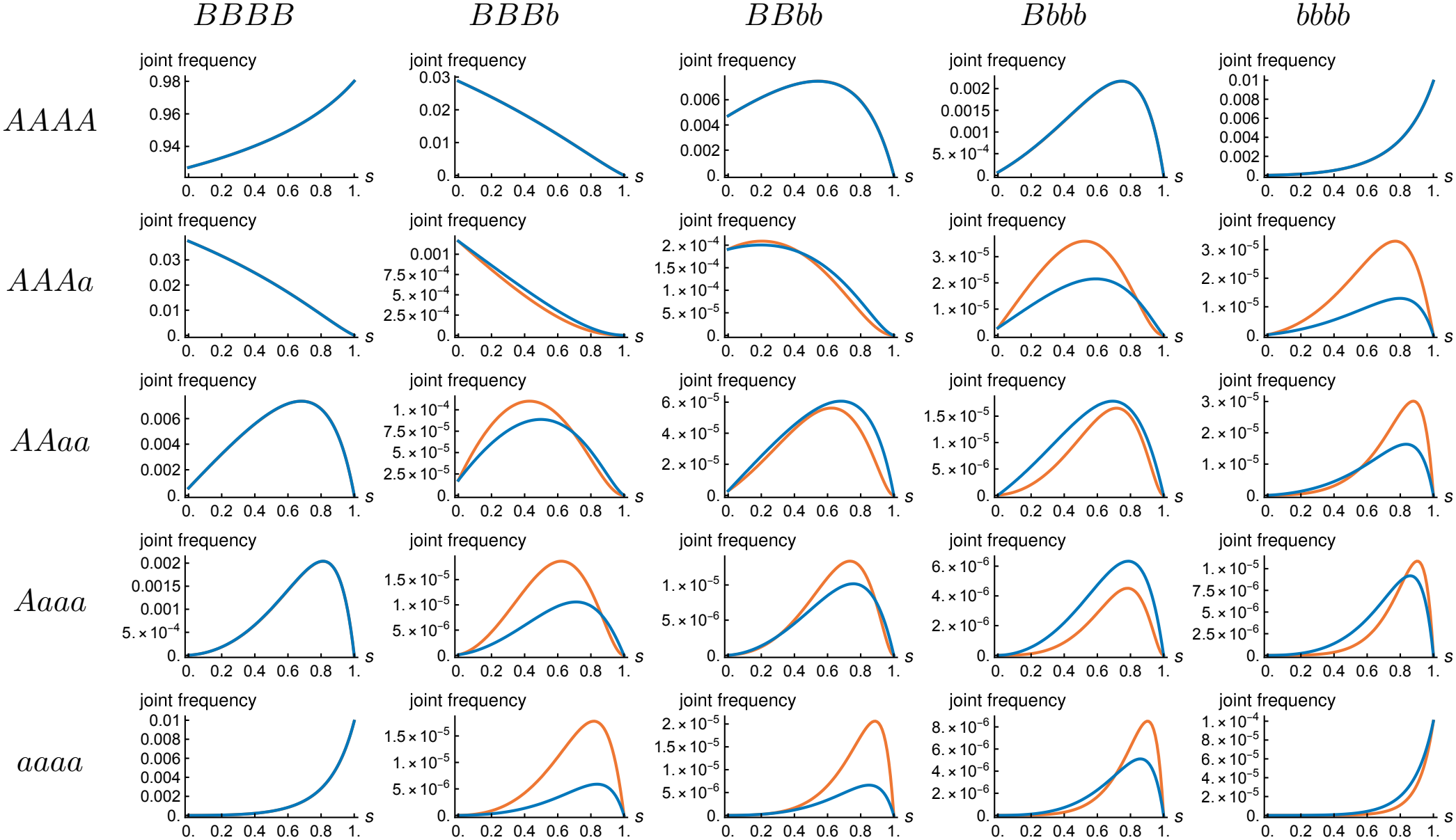
Same as Figure S17 but with *α*_A_ = 0 and *α*_A_ = 1/6, i.e. corresponding to the fifth case in Figure S14.

**Figure S19:**
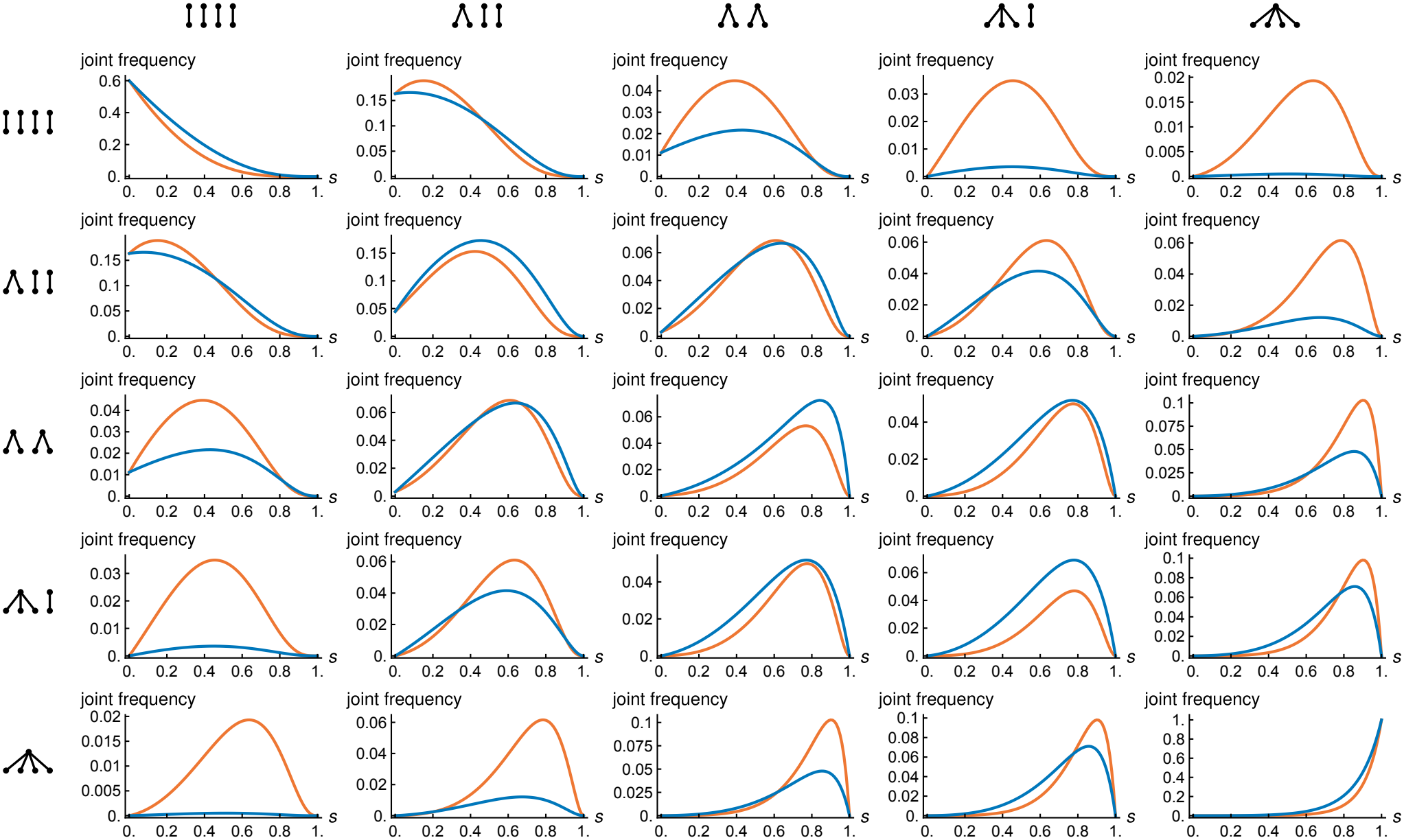
ℙ(*Y*_*A*_, *Y*_*B*_), shown in blue, and ℙ(*Y*_*A*_) ℙ(*Y*_*B*_), shown in orange, for all pairs of IBD patterns at two unlinked loci in an individual (patterns for locus *A* on the left, patterns for locus *B* above). ℙ(*Y*_A_, *Y*_B_), ℙ(*Y*_A_) and ℙ(*Y*_B_) were estimated from simulations of 10^7^ recent ancestries, *κ*^(3)^, i.e. with cutoff level *r* = 3, for each of 101 values of *s* evenly spaced from 0 to 1, assuming *α*_A_ = *α*_B_ = 1/12, i.e. corresponding to the third case in Figure S15.

**Figure S20:**
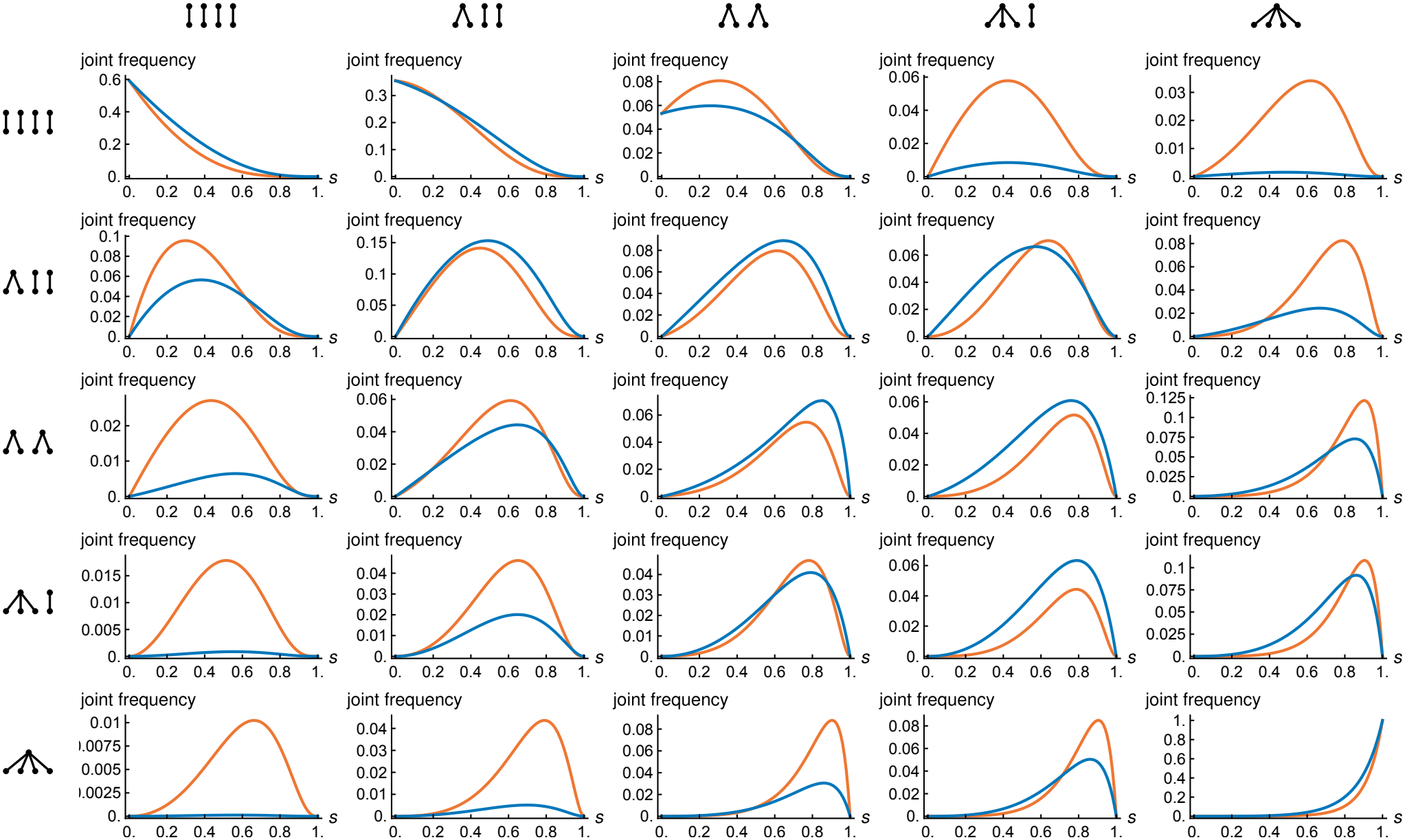
Same as Figure S19 but with *α*_A_ = 0 and *α*_A_ = 1/6, i.e. corresponding to the fifth case in Figure S16.

## References

Abramowitz M. and Stegun I. A. Handbook of Mathematical Functions. Dover, New York, 1964. Reprint of the original available at https://archive.org/details/handbookofmathem1964abra/mode/2up.

Achaz G. Frequency spectrum neutrality tests: One for all and all for one. Genetics, 183(1): 249–258, 2009. doi: 10.1534/genetics.109.104042.

Adams A. M. and Hudson R. R. Maximum-likelihood estimation of demographic parameters using the frequency spectrum of unlinked single-nucleotide polymorphisms. Genetics, 168(3):1699–1712, 2004. doi: 10.1534/genetics.104.030171.

Alberti F., Birkner M., Fan W. L., and Wakeley J. A conditional coalescent for diploid exchangeable population models given the pedigree, 2025. URL https://arxiv.org/abs/2505.15481.

Aleza P., Cuenca J., Juárez J., Navarro L., and Ollitrault P. Inheritance in doubled-diploid clementine and comparative study with SDR unreduced gametes of diploid clementine. Plant Cell Reports, 35(8):1573–1586, 2016. doi: 10.1007/s00299-016-1972-4.

Amadeu R. R., Cellon C., Olmstead J. W., Garcia A. A., Resende Jr M. F., and Muñoz P. R. AGHmatrix: R package to construct relationship matrices for autotetraploid and diploid species: A blueberry example. The Plant Genome, 9(3):plantgenome2016.01.0009, 2016. doi: 10.3835/plantgenome2016.01.0009.

Arnold B., Bomblies K., and Wakeley J. Extending coalescent theory to autotetraploids. Genetics, 192(1):195–204, 2012. doi: 10.1534/genetics.112.140582.

Baack E. J. To succeed globally, disperse locally: Effects of local pollen and seed dispersal on tetraploid establishment. Heredity, 94(5):538–546, 2005. doi: 10.1038/sj.hdy.6800656.

Ball R. M., Neigel J. E., and Avise J. C. Gene genealogies within the organismal pedigrees of random-mating populations. Evolution, 44(2):360–370, 1990. doi: 10.1111/j.1558-5646.1990.tb05205.x.

Barringer B. C. Polyploidy and self-fertilization in flowering plants. American Journal of Botany, 94(9):1527–1533, 2007. doi: 10.3732/ajb.94.9.1527.

Bartlett M. S. and Haldane J. B. S. The theory of inbreeding in autotetraploids. Journal of Genetics, 29(2):175–180, 1934. URL https://www.ias.ac.in/describe/article/jgen/029/02/0175-0180.

Bennett J. H. Mixed self- and cross-fertilization in a tetrasomic species. Biometrics, 24(3):485–500, 1968. doi: 10.2307/2528313.

Bennett J. H. and Binet F. E. Association between Mendelian factors with mixed selfing and random mating. Heredity, 10(1):51–55, 1956. doi: 10.1038/hdy.1956.3.

Bever J. D. and Felber F. The theoretical population genetics of autopolyploidy. Oxford Surveys in Evolutionary Biology, 8:185–217, 1991. doi: 10.1093/oso/9780195062892.003.0006.

Birkner M., Blath J., and Eldon B. An ancestral recombination graph for diploid populations with skewed offspring distribution. Genetics, 193(1):255–290, 2013. doi: 10.1534/genetics.112.144329.

Birkner M., Liu H., and Sturm A. Coalescent results for diploid exchangeable population models. Electronic Journal of Probability, 23:1–44, 2018. doi: 10.1214/18-EJP175.

Blischak P. D., Barker M. S., and Gutenkunst R. N. Inferring the demographic history of inbred species from genome-wide SNP frequency data. Molecular Biology and Evolution, 37(7):2124–2136, 2020. doi: 10.1093/molbev/msaa042.

Blischak P. D., Sajan M., Barker M. S., and Gutenkunst R. N. Demographic history inference and the polyploid continuum. Genetics, 224(4):iyad107, 2023. doi: 10.1093/genetics/iyad107.

Bomblies K. Learning to tango with four (or more): The molecular basis of adaptation to polyploid meiosis. Plant Reproduction, 36(1):107–124, 2023. doi: 10.1007/s00497-022-00448-1.

Booker W. W. and Schrider D. R. The genetic consequences of range expansion and its influence on diploidization in polyploids. The American Naturalist, 205(2):203–223, 2025. doi: 10.1086/733334.

Booker W. W. and Schrider D. R. Recombination and the role of pseudo-overdominance in polyploid evolution. G3 Genes|Genomes|Genetics, 16(5):jkag048, 2026. doi: 10.1093/g3journal/jkag048.

Bourke P. M., Voorrips R. E., Visser R. G., and Maliepaard C. The double-reduction landscape in tetraploid potato as revealed by a high-density linkage map. Genetics, 201(3):853–863, 2015. doi: 10.1534/genetics.115.181008.

Bourke P. M., Arens P., Voorrips R. E., Esselink G. D., Koning-Boucoiran C. F., Van’t Westende W. P., Santos Leonardo T., Wissink P., Zheng C., van Geest G., et al. Partial preferential chromosome pairing is genotype dependent in tetraploid rose. The Plant Journal, 90(2):330–343, 2017. doi: 10.1111/tpj.13496.

Bourke P. M., Voorrips R. E., Hackett C. A., van Geest G., Willemsen J. H., Arens P., Smulders M. J., Visser R. G., and Maliepaard C. Detecting quantitative trait loci and exploring chromosomal pairing in autopolyploids using polyqtlR. Bioinformatics, 37(21):3822–3829, 2021. doi: 10.1093/bioinformatics/btab574.

Braverman J. M., Hudson R. R., Kaplan N. L., Langley C. H., and Stephan W. The hitchhiking effect on the site frequency spectrum of DNA polymorphisms. Genetics, 140(2):783–796, 1995. doi: 10.1093/genetics/140.2.783.

Campbell R. B. The interdependence of mating structure and inbreeding depression. Theoretical Population Biology, 30(2):232–244, 1986. doi: 10.1016/0040-5809(86)90035-3.

Canonne C. L. A survey on distribution testing: Your data is big. But is it blue? Electronic Colloquium on Computational Complexity, 22:63, 2015. URL https://eccc.weizmann.ac.il/report/2015/063/.

Chang J. T. Recent common ancestors of all present-day individuals. Advances in Applied Probability, 31(4):1002–1026, 1999. doi: 10.1239/aap/1029955256.

Charlesworth D. Evolution of plant breeding systems. Current Biology, 16(17):R726–R735, 2006. doi: 10.1016/j.cub.2006.07.068.

Cisternas-Fuentes A., Forehand C., Morris K., Busch J. W., and Koski M. H. Drift in small populations predicts mate availability and the breakdown of self-incompatibility in a clonal polyploid. New Phytologist, 245(5):2268–2278, 2025. doi: 10.1111/nph.20338.

Cockerham C. C. and Rawlings J. O. Apparent heterosis of a neutral gene with inbreeding. Ciencia E Cultura, 19(1):89–94, 1967.

Cockerham C. C. and Weir B. S. Sib mating with two linked loci. Genetics, 60(3):629–640, 11 1968. doi: 10.1093/genetics/60.3.629.

Cockerham C. C. and Weir B. S. Descent measures for two loci with some applications. Theoretical Population Biology, 4(3):300–330, 1973. doi: 10.1016/0040-5809(73)90013-0.

Cockerham C. C. and Weir B. S. Digenic descent measures for finite populations. Genetical Research, 30(2):121–147, 1977. doi: 10.1017/S0016672300017547.

Cockerham C. C. and Weir B. S. Variance of actual inbreeding. Theoretical Population Biology, 23 (1):85–109, 1983. doi: 10.1016/0040-5809(83)90006-0.

Cockerham C. C. and Weir B. S. Covariances of relatives stemming from a population undergoing mixed self and random mating. Biometrics, 40(1):157–164, 1984. doi: 10.2307/2530754.

Costa R. J. and Wilkinson-Herbots H. Inference of gene flow in the process of speciation: An efficient maximum-likelihood method for the isolation-with-initial-migration model. Genetics, 205(4):1597–1618, 2017. doi: 10.1534/genetics.116.188060.

Darlington C. D. Chromosome behaviour and structural hybridity in the Tradescantiae. Journal of Genetics, 21(2):207–286, 1929. URL https://www.ias.ac.in/describe/article/jgen/021/02/0161-0168.

David K. T. Global gradients in the distribution of animal polyploids. Proceedings of the National Academy of Sciences, 119(48):e2214070119, 2022. doi: 10.1073/pnas.2214070119.

David P., Pujol B., Viard F., Castella V., and Goudet J. Reliable selfing rate estimates from imperfect population genetic data. Molecular Ecology, 16(12):2474–2487, 2007. doi: 10.1111/j.1365-294X.2007.03330.x.

Derrida B., Manrubia S. C., and Zanette D. H. Statistical properties of genealogical trees. Physical Review Letters, 82:1987–1990, 1999. doi: 10.1103/PhysRevLett.82.1987.

Derrida B., Manrubia S. C., and Zannette D. H. On the genealogy of a population of biparental individuals. Journal of Theoretical Biology, 203(3):303–315, 2000. doi: 10.1006/jtbi.2000.1095.

Diamantidis D., Fan W.-T. L., Birkner M., and Wakeley J. Bursts of coalescence within population pedigrees whenever big families occur. Genetics, 227(1):iyae030, 2024. doi: 10.1093/genetics/iyae030.

Ding J., Leal J. L., Wei Y., Lascoux M., and Wang N. Low interspecific hybridization and niche differentiation facilitate successful formation and persistence of autopolyploid birches. New Phytologist, 2026. doi: 10.1111/nph.71800open.

Douet D., Vekemans X., and Clo J. Autopolyploid establishment under gametophytic self-incompatibility: The impact of self-fertilization and pollen limitation. Evolution, pages 1820–1836, 2026. doi: 10.1093/evolut/qpag107.

Doyle J. J. and Sherman-Broyles S. Double trouble: Taxonomy and definitions of polyploidy. New Phytologist, 213(2):487–493, 2017. doi: 10.1111/nph.14276.

Enjalbert J. and David J. L. Inferring recent outcrossing rates using multilocus individual heterozygosity: Application to evolving wheat populations. Genetics, 156(4):1973–1982, 2000. doi: 10.1093/genetics/156.4.1973.

Ewens W. J. A note on the sampling theory for infinite alleles and infinite sites models. Theoretical Population Biology, 6:143–148, 1974.

Ewens W. J. Mathematical Population Genetics, Volume I: Theoretical Foundations. Springer-Verlag, Berlin, 2004.

Excoffier L., Dupanloup I., Huerta-Sánchez E., Sousa V. C., and Foll M. Robust demographic inference from genomic and SNP data. PLOS Genetics, 9(10):1–17, 2013. doi: 10.1371/journal.pgen.1003905.

Excoffier L., Marchi N., Marques D. A., Matthey-Doret R., Gouy A., and Sousa V. C. fastsimcoal2: Demographic inference under complex evolutionary scenarios. Bioinformatics, 37(24):4882–4885, 2021. doi: 10.1093/bioinformatics/btab468.

Fan L. W.-T., Newman M., and Wakeley J. Quenched coalescent for diploid population models with selfing and overlapping generations, 2025. URL https://arxiv.org/abs/2510.26115.

Ferretti L., Ribeca P., and Ramos-Onsins S. E. The site frequency/dosage spectrum of autopolyploid populations. Frontiers in Genetics, 9:480, 2018. doi: 10.3389/fgene.2018.00480.

Fisher R. A. and Mather K. The inheritance of style length in Lythrum salicaria. Annals of Eugenics, 12(1):1–23, 1943. doi: 10.1111/j.1469-1809.1943.tb02307.x.

Fu Y. Statistical properties of segregating sites. Theoretical Population Biology, 48(2):172–197, 1995. doi: 10.1006/tpbi.1995.1025.

Fu Y.-X. Coalescent theory for a partially selfing population. Genetics, 146(4):1489–1499, 1997. doi: 10.1093/genetics/146.4.1489.

Gao F. and Keinan A. Inference of super-exponential human population growth via efficient computation of the site frequency spectrum for generalized models. Genetics, 202(1):235–245, 2016. doi: 10.1534/genetics.115.180570.

Gaynor M. L., Kortessis N., Soltis D. E., Soltis P. S., and Ponciano J. M. Dynamics of mixed-ploidy populations under demographic and environmental stochasticities. The American Naturalist, 205 (4):413–434, 2025. doi: 10.1086/734411.

Geiringer H. Contribution to the heredity theory of multivalents. Journal of Mathematics and Physics, 26:246–278, 1947. doi: 10.1002/sapm1947261246. URL https://archive.org/details/sim_studies-in-applied-mathematics_1947_26.

Geiringer H. Chromatid segregation of tetraploids and hexaploids. Genetics, 34(6):665–684, 1949a. doi: 10.1093/genetics/34.6.665.

Geiringer H. On some mathematical problems arising in the development of Mendelian genetics. Journal of the American Statistical Association, 44(248):526–547, 1949b. doi: 10.1080/01621459.1949.10483325.

Gerard D. Comment on three papers about Hardy–Weinberg equilibrium tests in autopolyploids. Frontiers in Genetics, 13:1027209, 2022. doi: 10.3389/fgene.2022.1027209.

Gerard D. Double reduction estimation and equilibrium tests in natural autopolyploid populations. Biometrics, 79(3):2143–2156, 2023. doi: 10.1111/biom.13722.

Gillespie J. H. Population Genetics: A Concise Guide. Johns Hopkins University Press, Baltimore, Maryland, 2nd edition, 2004. doi: 10.56021/9780801880087.

Glendinning D. R. Some aspects of autotetraploid population dynamics. Theoretical and Applied Genetics, 78(2):233–242, 1989. doi: 10.1007/BF00288805.

Golding G. B. and Strobeck C. Linkage disequilibrium in a finite population that is partially selfing. Genetics, 94(3):777–789, 1980. doi: 10.1093/genetics/94.3.777.

Goodwillie C., Kalisz S., and Eckert C. G. The evolutionary enigma of mixed mating systems in plants: Occurrence, theoretical explanations, and empirical evidence. Annual Review of Ecology, Evolution, and Systematics, 36:47–79, 2005. doi: 10.1146/annurev.ecolsys.36.091704.175539.

Griffiths R. C. Neutral two-locus multiple allele models with recombination. Theoretical Population Biology, 19(2):169–186, 1981. doi: 10.1016/0040-5809(81)90016-2.

Griffiths R. C. and Tavaré S. The age of a mutation in a general coalescent tree. Communications in Statistics. Stochastic Models, 14(1-2):273–295, 1998. doi: 10.1080/15326349808807471.

Gutenkunst R. N., Hernandez R. D., Williamson S. H., and Bustamante C. D. Inferring the joint demographic history of multiple populations from multidimensional SNP frequency data. PLOS Genetics, 5(10):1–11, 2009. doi: 10.1371/journal.pgen.1000695.

Haldane J. B. S. The combination of linkage values, and the calculation of distances between the loci of linked factors. Journal of Genetics, 8(4):299–309, 1919. URL https://www.ias.ac.in/article/fulltext/jgen/008/04/0299-0309.

Haldane J. B. S. A mathematical theory of natural and artificial selection. Part II. The influence of partial self-fertilisation, inbreeding, assortative mating, and selective fertilisation on the composition of Mendelian populations, and on natural selection. Proceedings of the Cambridge Philosophical Society, Biological Sciences, 1(3):158–163, 1924. doi: 10.1111/j.1469-185X.1924.tb00546.x.

Haldane J. B. S. Theoretical genetics of autopolyploids. Journal of Genetics, 22(3):359–372, 1930. URL https://www.ias.ac.in/article/fulltext/jgen/022/03/0359-0372.

Haldane J. B. S. The association of characters as a result of inbreeding and linkage. Annals of Eugenics, 15(1):15–23, 1949. doi: 10.1111/j.1469-1809.1949.tb02418.x.

Haller B. C. and Messer P. W. SLiM 3: Forward genetic simulations beyond the Wright-Fisher model. Molecular Biology and Evolution, 36(3):632–637, 2019. doi: 10.1093/molbev/msy228.

Haller B. C. and Messer P. W. SLiM 4: Multispecies eco-evolutionary modeling. The American Naturalist, 201(5):E127–E139, 2023. doi: 10.1086/723601.

Haller B. C., Ralph P. L., and Messer P. W. SLiM 5: Eco-evolutionary simulations across multiple chromosomes and full genomes. Molecular Biology and Evolution, 43(1):msaf313, 2026. doi: 10.1093/molbev/msaf313.

Hardy O. J. Population genetics of autopolyploids under a mixed mating model and the estimation of selfing rate. Molecular Ecology Resources, 16(1):103–117, 2016. doi: 10.1111/1755-0998.12431.

Hollister J. D., Arnold B. J., Svedin E., Xue K. S., Dilkes B. P., and Bomblies K. Genetic adaptation associated with genome-doubling in autotetraploid Arabidopsis arenosa. PLOS Genetics, 8(12): e1003093, 2012. doi: 10.1371/journal.pgen.1003093.

Huang K., Wang T., Dunn D. W., Zhang P., Cao X., Liu R., and Li B. Genotypic frequencies at equilibrium for polysomic inheritance under double-reduction. G3 Genes|Genomes|Genetics, 9 (5):1693–1706, 2019. doi: 10.1534/g3.119.400132.

Hudson R. R. Testing the constant-rate neutral allele model with protein sequence data. Evolution, 37(1):203–217, 1983. doi: 10.1111/j.1558-5646.1983.tb05528.x.

Jackson R. C. and Jackson J. W. Gene segregation in autotetraploids: prediction from meiotic configurations. American Journal of Botany, 83(6):673–678, 1996. doi: j.1537-2197.1996.tb12756.x.

Jain S. K. The evolution of inbreeding in plants. Annual Review of Ecology, Evolution, and Systematics, 7:469–495, 1976. doi: 10.1146/annurev.es.07.110176.002345.

Jeffery B., Wong Y., Thornton K., Tsambos G., Bisschop G., Deng Y., Ellerman E. C., Forest T. B., Fritze H., Goldstein D., et al. Population-scale ancestral recombination graphs with tskit 1.0. Nature Methods, pages 1548–7105, 2026. doi: 10.1038/s41592-026-03325-1.

Kamm J., Terhorst J., Durbin R., and Song Y. S. Efficiently inferring the demographic history of many populations with allele count data. Journal of the American Statistical Association, 115 (531):1472–1487, 2020. doi: 10.1080/01621459.2019.1635482.

Kaplan N. and Hudson R. R. The use of sample genealogies for studying a selectively neutral m-loci model with recombination. Theoretical Population Biology, 28(3):382–396, 1985. doi: 10.1016/0040-5809(85)90036-X.

Kelleher J., Etheridge A. M., and McVean G. Efficient coalescent simulation and genealogical analysis for large sample sizes. PLOS Computational Biology, 12(5):e1004842, 2016. doi: 10.1371/journal.pcbi.1004842.

Kelly J. K. Response to selection in partially self-fertilizing populations. I. Selection on a single trait. Evolution, 53(2):336–349, 1999a. doi: 10.1111/j.1558-5646.1999.tb03770.x.

Kelly J. K. Response to selection in partially self-fertilizing populations. II. Selection on a multiple traits. Evolution, 53(2):350–357, 1999b. doi: 10.1111/j.1558-5646.1999.tb03771.x.

Kelly J. K. Mutation-selection balance in mixed mating populations. Journal of Theoretical Biology, 246(2):355–365, 2007. doi: 10.1016/j.jtbi.2006.12.030.

Kemeny J. G. and Snell J. L. Finite Markov Chains. D Van Nostrand Company, Princeton, New Jersey, 1960.

Kempthorne O. An Introduction to Genetic Statistics. The Iowa State University Press, Ames, IA, 1957. URL https://ia601501.us.archive.org/23/items/in.ernet.dli.2015.503690/2015.503690.An-Introduction.pdf.

Kimura M. The number of heterozygous nucleotide sites maintained in a finite population due to the steady flux of mutations. Genetics, 61:893–903, 1969.

Kimura M. Theoretical foundation of population genetics at the molecular level. Theoretical Population Biology, 2:174–208, 1971.

Kimura M. Zygotic frequencies in a partially self-fertilizing population. Annual Report of the National Institute of Genetics, Japan, 8:104–105, 1958. URL https://www.nig.ac.jp/nig/pdf/about_nig/08.pdf.

Kingman J. F. C. On the genealogy of large populations. Journal of Applied Probability, 19(A): 27–43, 1982a. doi: 10.2307/3213548.

Kingman J. F. C. The coalescent. Stochastic Processes and their Applications, 13(3):235–248, 1982b. doi: 10.1016/0304-4149(82)90011-4.

Kingman J. F. C. Exchangeability and the evolution of large populations. In Koch G. and Spizzichino F., editors, Exchangeability in Probability and Statistics, pages 97–112. North-Holland, Amsterdam, 1982c.

Kogan D., Diamantidis D., Wakeley J., and Fan L. W.-T. Correlation of coalescence times in a diploid wright–fisher model with recombination and selfing. Theoretical Population Biology, 167: 40–68, 2026. doi: 10.1016/j.tpb.2025.11.003.

Konečná V., Bray S., Vlček J., Bohutínská M., Požárová D., Choudhury R. R., Bollmann-Giolai A., Flis P., Salt D. E., Parisod C., et al. Parallel adaptation in autopolyploid Arabidopsis arenosa is dominated by repeated recruitment of shared alleles. Nature Communications, 12(1):4979, 2021. doi: 10.1038/s41467-021-25256-5.

Lachance J. Inbreeding, pedigree size, and the most recent common ancestor of humanity. Journal of Theoretical Biology, 261(2):238–247, 2009. doi: 10.1016/j.jtbi.2009.08.006.

Lamon S., Bourke P. M., Abernathy B. L., dos Santos J. a. F., de Godoy I. J., Leal-Bertioli S. C. M., and Bertioli D. J. Double reduction in allotetraploid peanut and the role of chromosomal imbalance in unexpected linkage map artifacts. G3 Genes|Genomes|Genetics, 16(11):jkag269, 2026. doi: 10.1093/g3journal/jkag269.

Lande R. and Porcher E. Maintenance of quantitative genetic variance under partial self-fertilization, with implications for evolution of selfing. Genetics, 200(3):891–906, 2015. doi: 10.1534/genetics.115.176693.

Lande R. and Schemske D. W. The evolution of self-fertilization and inbreeding depression in plants. I. Genetical models. Evolution, 39(1):24–40, 1985. doi: 10.1111/j.1558-5646.1985.tb04077.x.

Lange K. Mathematical and Statistical Methods for Genetic Analysis. Statistics for Biology and Health. Springer, New York, NY, 2 edition, 2002. doi: 10.1007/978-0-387-21750-5.

Le Cam L. Asymptotic Methods in Statistical Decision Theory. Springer-Verlag, New York, 1986. doi: 10.1007/978-1-4612-4946-7.

Lessard S., Easlick T., and Wakeley J. A classification of structured-coalescent processes with migration, conditional on the population pedigree. Genetics, 233(4):iyag127, 2026. doi: 10.1093/genetics/iyag127.

Levin D. A. Minority cytotype exclusion in local plant populations. Taxon, 24(1):35–43, 1975. doi: 10.2307/1218997.

Lohse K., Harrison R. J., and Barton N. H. A general method for calculating likelihoods under the coalescent process. Genetics, 189(3):977–987, 2011. doi: 10.1534/genetics.111.129569.

Luo Z. W., Zhang Z., Zhang R. M., Pandey M., Gailing O., Hattemer H. H., and Finkeldey R. Modeling population genetic data in autotetraploid species. Genetics, 172(1):639–646, 2006. doi: 10.1534/genetics.105.044974.

Lv Z., Addo Nyarko C., Ramtekey V., Behn H., and Mason A. S. Defining autopolyploidy: Cytology, genetics, and taxonomy. American Journal of Botany, 111(8):e16292, 2024. doi: 10.1002/ajb2.16292.

Mable B. K. Polyploidy and self-compatibility: Is there an association? New Phytologist, 162(3): 803–811, 2004. doi: 10.1111/j.1469-8137.2004.01055.x.

Mather K. Reductional and equational separation of the chromosomes in bivalents and multivalents. Journal of Genetics, 30:53–78, 1935. URL https://www.ias.ac.in/article/fulltext/jgen/030/01/0053-0078.

Mather K. Segregation and linkage in autotetraploids. Journal of Genetics, 32(2):287–314, 1936. URL https://www.ias.ac.in/article/fulltext/jgen/032/02/0287-0314.

McKenzie P. F., Wu F. L., and Hopkins R. Estimating self-fertilization rates from the diploid genotype spectrum. bioRxiv, pages 2026–10, 2026. doi: 10.64898/2026.10.13.751067.

Möhle M. A convergence theorem for Markov chains arising in population genetics and the coalescent with selfing. Advances in Applied Probability, 30(2):493–512, 1998a. doi: 10.1239/aap/1035228080.

Möhle M. Coalescent results for two-sex population models. Advances in Applied Probability, 30 (2):513–520, 1998b. doi: 10.1239/aap/1035228081.

Möhle M. Robustness results for the coalescent. Journal of Applied Probability, 35(2):438–447, 1998c. doi: 10.1239/jap/1032192859.

Moody M. E., Mueller L. D., and Soltis D. E. Genetic variation and random drift in autotetraploid populations. Genetics, 134(2):649–657, 1993. doi: 10.1093/genetics/134.2.649.

Moran P. A. P. Statistical Processes of Evolutionary Theory. Clarendon Press, Oxford, 1962a.

Moran P. A. P. Polysomic inheritance and the theory of shuffling. Sankhyā: The Indian Journal of Statistics, Series A, 24(1):63–72, 1962b. URL https://www.jstor.org/stable/25049194.

Morris J. P., Baslan T., Soltis D. E., Soltis P. S., and Fox D. T. Integrating the study of polyploidy across organisms, tissues, and disease. Annual Review of Genetics, 58(1):297–318, 2024. doi: 10.1146/annurev-genet-111523-102124.

Muñoz Mora V. H., Giannelli F., Congiu L., Morales H. E., and Bertorelle G. The hidden threat: Genetic load dynamics in tetraploids and diploids. Evolution Letters, 9(6):696–705, 2025. doi: 10.1093/evlett/qraf036.

Narain P. Effect of linkage on homozygosity of a population under mixed selfing and random mating. Genetics, 54(1):303–314, 1966. doi: 10.1093/genetics/54.1.303.

Némorin A., Abraham K., David J., and Arnau G. Inheritance pattern of tetraploid dioscorea alata and evidence of double reduction using microsatellite marker segregation analysis. Molecular breeding, 30(4):1657–1667, 2012. doi: 10.1007/s11032-012-9749-0.

Newman M. The quenched structured coalescent for diploid population models on finite graphs with large migrations and uneven offspring distributions, 2026. URL https://arxiv.org/abs/2601.21079.

Newman M., Wakeley J., and Fan W.-T. L. Conditional gene genealogies given the population pedigree for a diploid Moran model with selfing. Theoretical Population Biology, 165:29–44, 2025. doi: 10.1016/j.tpb.2025.05.003.

Nielsen R. Estimation of population parameters and recombination rates from single nucleotide polymorphisms. Genetics, 154(2):931–942, 2000. doi: 10.1093/genetics/154.2.931.

Nordborg M. Linkage disequilibrium, gene trees and selfing: An ancestral recombination graph with partial self-fertilization. Genetics, 154(2):923–929, 2000. doi: 10.1093/genetics/154.2.923.

Nordborg M. and Donnelly P. The coalescent process with selfing. Genetics, 146(3):1185–1195, 1997. doi: 10.1093/genetics/146.3.1185.

Oswald B. P. and Nuismer S. L. A unified model of autopolyploid establishment and evolution. The American Naturalist, 178(6):687–700, 2011. doi: 10.1086/662673.

Otto S. P. and Whitton J. Polyploid incidence and evolution. Annual Review of Genetics, 34: 401–437, 2000. doi: 10.1146/annurev.genet.34.1.401.

Pelosi J. A., Sorojsrisom E. S., Barbazuk W. B., and Sessa E. B. Population genomics of the gametophyte-only fern Vittaria appalachiana provides insights into clonal plant evolution. New Phytologist, 246(1):349–364, 2025. doi: 10.1111/nph.20433.

Pinsky M. A. and Karlin S. An Introduction to Stochastic Modeling. Academic Press, Boston, fourth edition edition, 2010. doi: 10.1016/B978-0-12-381416-6.00001-0.

Pitman J. Coalescents with multiple collisions. The Annals of Probability, 27(4):1870–1902, 1999. doi: 10.1214/aop/1022874819.

Pluzhnikov A. and Donnelly P. Optimal sequencing strategies for surveying molecular genetic diversity. Genetics, 144(3):1247–1262, 1996. doi: 10.1093/genetics/144.3.1247.

Pollak E. and Sabran M. On the theory of partially inbreeding finite populations. IV. The effective population size for polyploids reproducing by partial selfing. Mathematical Biosciences, 135(1): 69–84, 1996. doi: 10.1016/0025-5564(95)00171-9.

Ragsdale A. P., Moreau C., and Gravel S. Genomic inference using diffusion models and the allele frequency spectrum. Current Opinion in Genetics & Development, 53:140–147, 2018. doi: 10.1016/j.gde.2018.10.001.

Ramsey J. and Schemske D. W. Pathways, mechanisms, and rates of polyploid formation in flowering plants. Annual Review of Ecology, Evolution, and Systematics, 29:467–501, 1998. doi: 10.1146/annurev.ecolsys.29.1.467.

Redelings B. D., Kumagai S., Tatarenkov A., Wang L., Sakai A. K., Weller S. G., Culley T. M., Avise J. C., and Uyenoyama M. K. A Bayesian approach to inferring rates of selfing and locus-specific mutation. Genetics, 201(3):1171–1188, 2015. doi: 10.1534/genetics.115.179093.

Rehmsmeier M. A computational approach to developing mathematical models of polyploid meiosis. Genetics, 193(4):1083–1094, 2013. doi: 10.1534/genetics.112.145581.

Rodriguez D. J. A model for the establishment of polyploidy in plants. The American Naturalist, 147(1):33–46, 1996. doi: 10.1086/285838.

Ronfort J., Jenczewski E., Bataillon T., and Rousset F. Analysis of population structure in autotetraploid species. Genetics, 150(2):921–930, 1998. doi: 10.1093/genetics/150.2.921.

Sagitov S. The general coalescent with asynchronous mergers of ancestral lines. Journal of Applied Probability, 36(4):1116–1125, 1999. doi: 10.1239/jap/1032374759.

Sagitov S. Convergence to the coalescent with simultaneous multiple mergers. Journal of Applied Probability, 40(4):839–854, 2003. doi: 10.1239/jap/1067436085.

Schemske D. W. and Lande R. The evolution of self-fertilization and inbreeding depression in plants. II. Empirical observations. Evolution, 39(1):41–52, 1985. doi: 10.1111/j.1558-5646.1985.tb04078.x.

Schoen D. J. and Toczydlowski R. H. Population genomic signatures of founding events in autonomously self-fertilizing plants: A test with Impatiens capensis. New Phytologist, 250(1): 616–628, 2026. doi: 10.1111/nph.70880.

Scott A. D., Kolesnikova U. K., Glushkevich A., Steinmann L., Tikhomirov N. P., Pfordt U., Bohutínská M., Burns R., Seregin A. P., Kolar F., Schmickl R., and Novikova P. Y. Multiple autopolyploid Arabidopsis lyrata populations stabilized by long-range adaptive introgression across Eurasia. Molecular Biology and Evolution, 42(8):msaf153, 2025. doi: 10.1093/molbev/msaf153.

Simonsen K. L. and Churchill G. A. A Markov chain model of coalescence with recombination. Theoretical Population Biology, 52(1):43–59, 1997. doi: 10.1006/tpbi.1997.1307.

Sjödin P., Kaj I., Krone S., Lascoux M., and Nordborg M. On the meaning and existence of an effective population size. Genetics, 169(2):1061–1070, 2005. doi: 10.1534/genetics.104.026799.

Soltis D. E., Soltis P. S., Schemske D. W., Hancock J. F., Thompson J. N., Husband B. C., and Judd W. S. Autopolyploidy in angiosperms: Have we grossly underestimated the number of species? TAXON, 56(1):13–30, 2007. doi: 10.2307/25065732.

Spoelhof J. P., Soltis P. S., and Soltis D. E. Pure polyploidy: Closing the gaps in autopolyploid research. Journal of Systematics and Evolution, 55(4):340–352, 2017. doi: 10.1111/jse.12253.

Stebbins G. L. Types of polyploids: Their classification and significance. In Demerec M., editor, Advances in Genetics, volume 1, pages 403–429. Academic Press, New York, NY, 1947. doi: 10.1016/S0065-2660(08)60490-3.

Stebbins G. L. Variation and Evolution in Plants. Columbia University Press, New York, 1950. URL https://archive.org/details/variationevoluti0000unse/page/n3/mode/2up.

Stebbins G. L. Self fertilization and population variability in the higher plants. The American Naturalist, 91(861):337–354, 1957. doi: 10.1086/281999.

Stebbins G. L. Chromosomal Evolution in Higher Plants. Edward Arnold, London, 1971. URL https://archive.org/details/chromosomalevolu0000steb/page/n7/mode/2up.

Stift M., Reeve R., and van Tienderen P. H. Inheritance in tetraploid yeast revisited: Segregation patterns and statistical power under different inheritance models. Journal of Evolutionary Biology, 23(7):1570–1578, 2010. doi: 10.1111/j.1420-9101.2010.02012.x.

Stift M., Berenos C., Kuperus P., and van Tienderen P. H. Segregation models for disomic, tetrasomic and intermediate inheritance in tetraploids: A general procedure applied to Rorippa (yellow cress) microsatellite data. Genetics, 179(4):2113–2123, 2008. doi: 10.1534/genetics.107.085027.

Sutherland B. L., Quarles B. M., and Galloway L. F. Intercontinental dispersal and whole-genome duplication contribute to loss of self-incompatibility in a polyploid complex. American Journal of Botany, 105(2):249–256, 2018. doi: 10.1002/ajb2.1027.

Sved J. A. The relationship between diploid and tetraploid recombination frequencies. Heredity, 19(4):585–596, 1964. doi: 10.1038/hdy.1964.72.

Tajima F. Evolutionary relationship of DNA sequences in finite populations. Genetics, 105(2): 437–460, 1983. doi: 10.1093/genetics/105.2.437.

Tajima F. Statistical method for testing the neutral mutation hypothesis by DNA polymorphism. Genetics, 123:585–595, 1989. doi: 10.1093/genetics/123.3.585.

Twyford A. D., Conover J. L., Doyle J. J., Mason A. S., Soltis D. E., Soltis P. S., and Wendel J. F. The polyploid continuum and the landscape of polyploid genomic variation. American Journal of Botany, 112(11):e70121, 2025. doi: 10.1002/ajb2.70121.

Tyukin A. Quenched limits of coalescents in fixed pedigrees. Master’s thesis, Johannes-Gutenberg-Universität Mainz, Germany, 2015.

Van Drunen W. E. and Friedman J. Autopolyploid establishment depends on life-history strategy and the mating outcomes of clonal architecture. Evolution, 76(9):1953–1970, 2022. doi: 10.1111/evo.14582.

Vitalis R. and Couvet D. Two-locus identity probabilities and identity disequilibrium in a partially selfing subdivided population. Genetics Research, 77(1):67–81, 2001. doi: 10.1017/S0016672300004833.

Vlček J., Hämälä T., Vives Cobo C., Curran E., Šrámková G., Slotte T., Schmickl R., Yant L., and Kolář F. Whole-genome duplication increases genetic diversity and load in outcrossing arabidopsis arenosa. Proceedings of the National Academy of Sciences, 122(31):e2501739122, 2025. doi: 10.1073/pnas.2501739122.

Vogler D. W. and Kalisz S. Sex among the flowers: The distribution of plant mating systems. Evolution, 55(1):202–204, 2001. doi: 10.1111/j.0014-3820.2001.tb01285.x.

Voorrips R. E. and Maliepaard C. A. The simulation of meiosis in diploid and tetraploid organisms using various genetic models. BMC Bioinformatics, 13(1):248, 2012. doi: 10.1186/1471-2105-13-248.

Wakeley J. Nonequilibrium migration in human history. Genetics, 153(4):1863–1871, 1999. doi: 10.1093/genetics/153.4.1863.

Wakeley J. Coalescent Theory: An Introduction. Roberts & Company Publishers, Greenwood Village, Colorado, 2009. Current publisher: Macmillan Learning, New York, NY.

Wakeley J., King L., Low B. S., and Ramachandran S. Gene genealogies within a fixed pedigree, and the robustness of Kingman’s coalescent. Genetics, 190(4):1433–1445, 2012. doi: 10.1534/genetics.111.135574.

Wang Y. and Hey J. Estimating divergence parameters with small samples from a large number of loci. Genetics, 184(2):363–379, 2010. doi: 10.1534/genetics.109.110528.

Weir B. S. and Cockerham C. C. Pedigree mating with two linked loci. Genetics, 61(4):923–940, 1969. doi: 10.1093/genetics/61.4.923.

Weir B. S. and Cockerham C. C. Mixed self and random mating at two loci. Genetical Research, 21(3):247–262, 1973. doi: 10.1017/S0016672300013446.

Weir B. S., Avery P. J., and Hill W. G. Effect of mating structure on variation in inbreeding. Theoretical Population Biology, 18(3):396–429, 1980. doi: 10.1016/0040-5809(80)90061-1.

Weiss-Schneeweiss H., Schneeweiss G. M., and Wickett N. J. Polyploid genome evolution across land plants: Progress and perspectives. Current Opinion in Plant Biology, 90:102857, 2026. doi: 10.1016/j.pbi.2025.102857.

Wolfram Research, Inc. Mathematica, version 14.2, 2024. Version 14.2.

Wollenberg K. and Avise J. C. Sampling properties of genealogical pathways underlying population pedigrees. Evolution, 52(4):957–966, 1998. doi: 10.1111/j.1558-5646.1998.tb01825.x.

Wong Y., Ignatieva A., Koskela J., Gorjanc G., Wohns A. W., and Kelleher J. A general and efficient representation of ancestral recombination graphs. Genetics, 228(1):iyae100, 2024. doi: 10.1093/genetics/iyae100.

Wright S. Systems of mating. I. The biometric relations between parent and offspring. Genetics, 6 (2):111–123, 1921a. doi: 10.1093/genetics/6.2.111.

Wright S. Systems of mating. II. The effects of inbreeding on the genetic composition of a population. Genetics, 6(2):124–143, 1921b. doi: 10.1093/genetics/6.2.124.

Wright S. Systems of mating. III. Assortative mating based on somatic resemblance. Genetics, 6 (2):144–161, 1921c. doi: 10.1093/genetics/6.2.144.

Wright S. Systems of mating. IV. The effects of selection. Genetics, 6(2):162–66, 1921d. doi: 10.1093/genetics/6.2.162.

Wright S. Systems of mating. V. General considerations. Genetics, 6(2):167–178, 1921e. doi: 10.1093/genetics/6.2.167.

Wright S. Coefficients of inbreeding and relationship. The American Naturalist, 56(645):330–338, 1922. doi: 10.1086/279872.

